# Phylogenies capture functional diversity when branch lengths measure phenotypic change

**DOI:** 10.64898/2026.12.08.772359

**Authors:** Brian S. Maitner, William D. Pearse, Patrick R. Roehrdanz, Cristian Román-Palacios, Cyrille Violle, Brian J. Enquist

## Abstract

Phylogenies are central to modern conservation biology, yet whether a phylogeny can stand in for unmeasured traits has been argued, without resolution, since phylogenetic diversity was proposed as a conservation currency. That debate has analysed phylogenetic data from the perspective of its topology (shared ancestry), largely disregarding branch lengths, which encode how much difference that ancestry implies. Time is a poor currency for phenotypic difference, because distance is not linear in time even at constant rates. Rates also vary among traits and branches. Measuring branches in inferred phenotypic change leaves the topology untouched, so any difference in performance belongs to the units alone. Here, we show that the shortcoming long attributed to phylogeny belongs to its branch lengths: rescaled trees describe functional difference better than dated trees throughout the rate variation real clades show, better than the measured traits themselves wherever trait coverage is sparse, and they change which species conservation would prioritize.

## Introduction

Nearly every question about how species differ, from what limits coexistence to which species conservation efforts should save, needs a working measure of biological difference. Ecologists prefer to estimate these differences from species traits (McGill et al., 2006; Violle et al., 2007). Where trait data are unavailable, they often use phylogenetic separation instead, treating time since divergence as a stand-in for unmeasured traits. Mazel et al. (Mazel et al., 2018) called this approach the phylogenetic gambit. Whether the gambit pays off is still unresolved. Most tests have measured branches in absolute time (Mazel et al., 2018; Owen et al., 2019; Tucker et al., 2018), so it remains unclear whether its failures belong to phylogeny itself or to the units on its branches.

Phylogenetic diversity, the total branch length spanning a set of species (Faith, 1992), has become a standard currency in community ecology, macroecology, and conservation planning (Isaac et al., 2007; Webb, 2000). For instance, phylogenetic diversity and evolutionary distinctiveness, each species’ share of that length, are now adopted indicators under the Kunming-Montreal Global Biodiversity Framework (Gumbs, Chaudhary, et al., 2023; Robuchon et al., 2023). Phylogeny is also valued in its own right: it is defined for every species on the same terms, whether or not traits have been measured, and it captures the option value of evolutionary history, the unknown future uses of the features that lineages carry (Faith, 1992). Which of the two better describes functional difference has been argued since phylogenetic diversity was first proposed as a conservation currency, and remains unresolved (Faith, 1992; Mazel et al., 2017, 2018, 2019; Owen et al., 2019; Winter et al., 2013), in part because the argument has been conducted as though the answer were the same for every clade, every set of traits, and every degree of trait coverage.

Measured traits describe only the axes that somebody chose to measure: no trait set covers every axis on which species differ, coverage is uneven across species and clades, and the traits easiest to record are not necessarily those that matter for the question at hand. Plants have more measured traits than any other group (Kattge et al., 2020), yet beyond the fast-slow economics spectrum that captures a major share of their variation (Reich, 2014), plant trait space has several further independent dimensions that a one- or two-trait set never records (Laughlin, 2014). We follow precedent in calling metrics computed from measured traits functional (Mazel et al., 2018; Petchey & Gaston, 2002), noting that the traits available for most taxa were chosen for availability rather than demonstrated function, so the term should be read as covering any heritable trait. Such a metric estimates a larger, partly unobserved space, the full set of heritable differences among species whether or not anyone has measured them, for which we use Faith’s (Faith, 1992) term feature diversity. It inherits whatever the sampling left out, and collecting more traits narrows that gap but cannot close it. Across 30 trait datasets from bacteria to vertebrates, removing half of the measured traits substantially degraded how faithfully the remaining space reproduced distances among species (Mouillot et al., 2021); a space that sensitive to losing measured traits cannot be assumed to represent the axes never measured, whose number has no known upper bound. This is the first of two reasons the choice of description matters. It is also what makes a phylogeny worth consulting: shared ancestry carries information about every phylogenetically structured feature, measured or not (Owen et al., 2019).

Dated trees have not lived up to their promise as a universal currency for phenotypic difference, for two separate reasons. The first is the functional form. Under Brownian motion the expected squared phenotypic change accumulates linearly with time, but change itself partly cancels. Therefore, the expected phenotypic distance grows approximately with the square root of elapsed time, and using time directly overweights deep divergences relative to recent ones (Letten & Cornwell, 2015). The second is heterogeneity. Rates of phenotypic evolution are not constant as they differ among traits, among clades, and among branches within a clade (Blomberg et al., 2003; Revell et al., 2018). Two lineages separated by the same span of time can differ greatly, or hardly at all, in form and ecology. Molecular branch lengths are no remedy, because molecular and phenotypic rates are themselves decoupled (Kimura, 1983; Orr, 2000). The two problems are independent, and correcting the first alone does not fix the second.

Both shortcomings, the wrong functional form and the varying rates, point the same way: use the traits themselves to say how much difference the tree implies. There are two routes. One combines the two sources after the fact, mixing a matrix of phylogenetic distances with a matrix of trait distances in some proportion (M. Cadotte et al., 2013), which yields a distance matrix and requires two choices, a mixing weight and an exponent, for which the literature offers no default and, until now, no way of choosing. The other rescales the branch lengths of the tree itself. Rather than assuming that elapsed time is a universal proxy for phenotypic divergence, one reconstructs the phenotype at every internal node and replaces each branch length with the multivariate phenotypic change inferred along it. The topology is untouched; only the units change, from time to phenotypic change, so phylogenetic diversity and evolutionary distinctiveness remain defined and no mixing weight has to be chosen. We compare both routes throughout. Rescaling branch lengths to phenotype has a clear precedent. Diniz-Filho (Diniz-Filho, 2004) did exactly this for a single trait, body size, across seventy New World carnivores. Lavergne et al. (Lavergne et al., 2013) rescaled a bird phylogeny by inferred niche divergence to ask whether past niche evolution predicts present population trends. Diniz-Filho et al. (Diniz-Filho et al., 2013) later named trait-based branch rescaling as an open research agenda while enumerating the obstacles that had kept it confined to single traits in small clades: multiple traits that covary, trait records that are largely missing, and uncertainty about the evolutionary model. Rescaling in this sense also returns phylogenetic diversity to its original formulation: Faith (1992) motivated it as a measure of feature diversity and illustrated it on trees whose branch lengths were counts of character change rather than spans of time, so measuring branches in units of phenotype is closer to that founding conception than the dated trees that later became standard. Theory has since made precise when tree-based and feature-based diversity coincide, and which patterns of evolution break the equivalence (Wicke et al., 2021), but the remedy has not been implemented on real trees at scale. Those obstacles are now tractable: ancestral state reconstruction handles many correlated and incompletely measured traits at once (Bruggeman et al., 2009; Goolsby et al., 2017), so branch lengths can be rescaled for whole clades rather than for a single trait in a small group.

Here we show that the shortcoming long attributed to phylogeny belongs to its branch lengths and not its topology. Measuring each branch in the phenotypic change inferred along it leaves the topology untouched, so a taxon’s trait-scaled and time-scaled trees differ only in their units, and any difference in performance is attributable to those units alone. Across simulated assemblages and the world’s birds and mammals we compare four descriptions of functional difference: the measured traits, a dated phylogeny, and two ways of combining them. A dated phylogeny is almost never the best of the four, and which of the others is preferable turns on the objective, with rescaling preferred when diversity is accumulated across a growing set and blending when individual species are ranked. In birds and mammals rescaling lifts phylogenetic surrogacy for functional diversity from erratic to strong. The consequences for conservation are uneven: which species would be prioritized changes substantially, whereas which places changes much less, because area-level phylogenetic prioritization largely tracks species richness, a confound that becomes visible only when every criterion is held to a richness null.

## Results

### A tree is a topology and a set of branch lengths

A practitioner holding a phylogeny and a trait table can say how different two species are in four ways: (1) the measured traits alone, (2) the dated phylogeny alone, (3) blended distances that mix the two, and (4) a trait-scaled phylogeny (Fig. 1a to d). The measured traits place species in a trait space and measure distances within it, which describes exactly the axes that were measured and nothing else (Fig. 1a). The dated phylogeny takes time since divergence as the measure of difference (Fig. 1b). The remaining two combine both sources, by different routes. Blended distances mix a matrix of phylogenetic distances with a matrix of trait distances in some proportion (M. Cadotte et al., 2013). The trait-scaled phylogeny rescales the branch lengths of the tree itself (Fig. 1d), and it differs from the other three in one respect that matters: it is built on an explicit model of trait evolution rather than on a distance formula. We fit a multivariate Brownian-motion model to the measured traits on the phylogeny, which estimates how the traits co-evolve, and use it to infer the phenotype at every internal node and at every species with a missing record. We then replace each branch length with the phenotypic distance between the reconstructed values at the two nodes it connects, so that a branch along which much phenotypic change was inferred becomes long and one along which little was inferred becomes short (Fig. 2; Methods). Because the model is multivariate it uses many traits at once and accounts for their correlations, so redundant traits are not double-counted; because it tolerates missing values it uses every species for which any trait is known; and because only the branch lengths change, the topology and the reconstructed ancestral states are exactly those of the original phylogeny, so phylogenetic diversity and evolutionary distinctiveness remain defined on the result. The two combining routes are not interchangeable: blending returns a distance matrix and needs a mixing weight, whereas rescaling returns a phylogeny, with the original topology, on which phylogenetic diversity and evolutionary distinctiveness remain defined. Under clock-like evolution the trait-scaled and time-scaled trees are related monotonically, though not proportionally, because expected phenotypic change grows more slowly than elapsed time; as evolution departs from a clock the two diverge in rank as well as in scale, and it is those departures that a trait-scaled phylogeny is built to capture.

**Figure 1.**
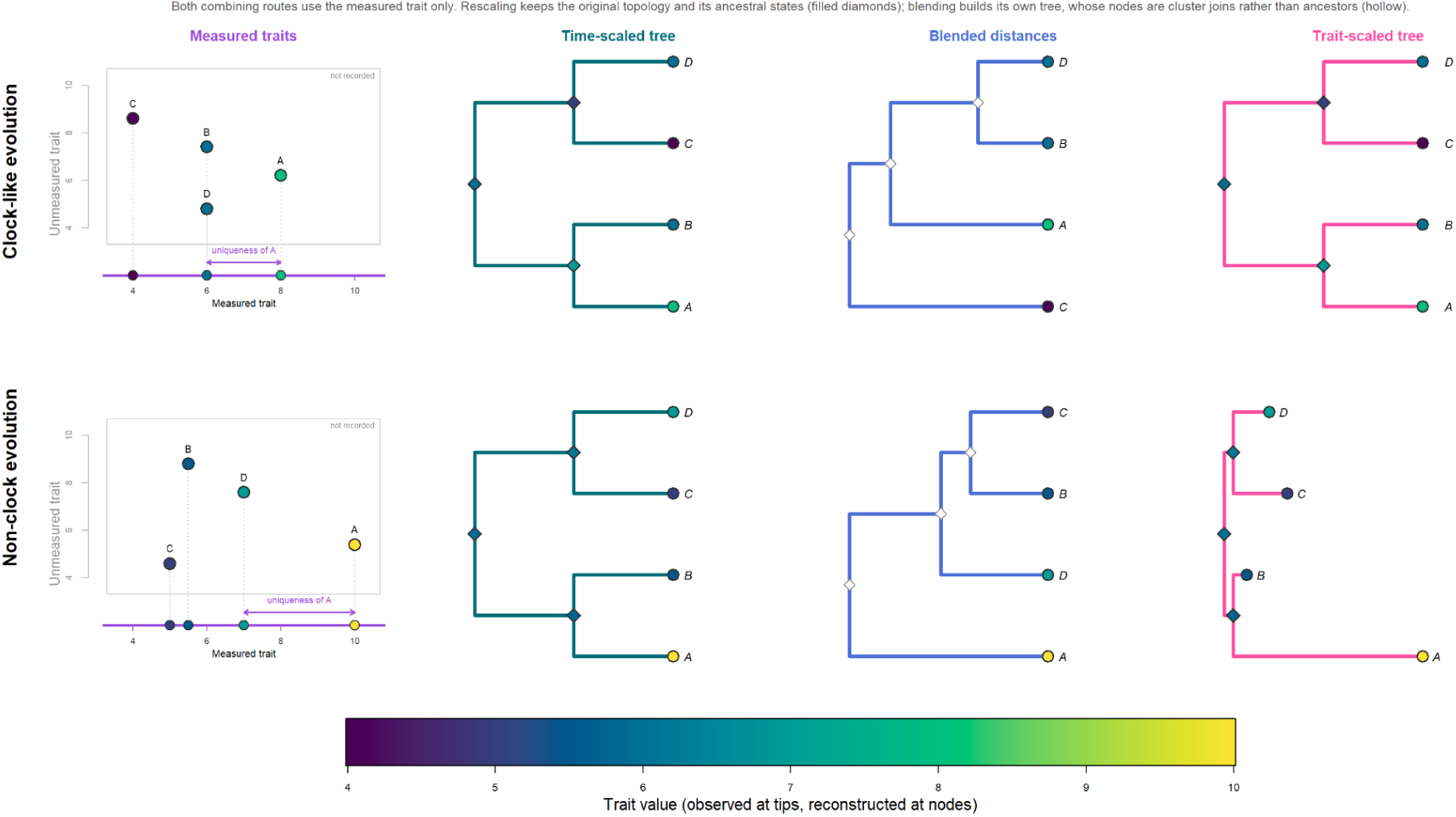
Four ways to describe how different two species are. Four hypothetical species (A to D) under clock-like evolution (top row) and non-clock evolution (bottom row). Symbols are filled by trait value on a shared scale throughout: circles are species, diamonds are internal nodes. Measured traits (left) place species in trait space. Only one axis was recorded, so the species are known by their positions along it (violet), and a species’ functional uniqueness is its distance to the nearest neighbour on that axis; the second axis exists but was never measured. A time-scaled tree (centre left) measures difference by time since divergence. The two remaining panels combine both sources by different routes. Blended distances (centre right) mix the phylogenetic and trait distance matrices and are shown here as the tree that mixture implies; its internal nodes are hollow because they are points at which clusters join, not reconstructed ancestors, and its branching order need not match the phylogeny, as in the bottom row. A trait-scaled tree (right) instead reconstructs the trait value at every internal node and replaces each branch length with the inferred phenotypic distance between the two nodes it connects, so branches express phenotypic change rather than elapsed time. Only the units change: the topology and the ancestral states are those of the original phylogeny. Both combining routes use only the one measured trait, together with the phylogeny; neither can see the second axis. Under clock-like evolution the trait-scaled and time-scaled trees rank branches the same way, but a branch twice as old carries less than twice as much inferred change; they are strictly proportional only when every branch has the same duration, as they do in this cartoon. As evolution departs from a clock the two diverge in rank as well as in scale (bottom row), and it is those departures that a trait-scaled phylogeny is built to capture.

**Figure 2.**
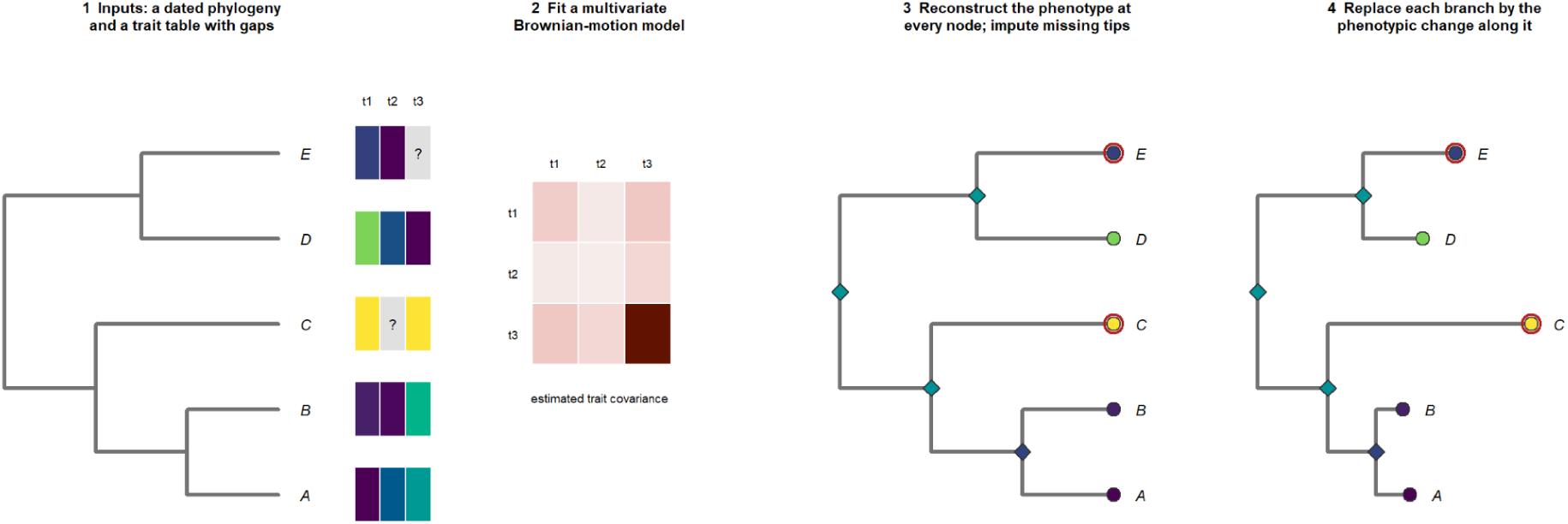
How a trait-scaled phylogeny is built. A miniature of the method on a five-species example. (a) The inputs are a dated phylogeny and a table of measured traits, here three traits with two missing records (grey cells marked with a question mark). (b) A multivariate Brownian-motion model is fitted to the traits on the phylogeny (Rphylopars), estimating the covariance among traits (red tiles, darker for larger values) and how much of each trait is explained by shared ancestry; species with missing records are retained rather than discarded. (c) The fitted model reconstructs the phenotype at every internal node (diamonds) and imputes the missing tip values (circles with a red ring); fills show the reconstructed value of the first trait on a shared colour scale. (d) Each branch length is replaced by the Euclidean distance, in standardized trait space, between the reconstructed phenotypes at the two nodes it connects, so branches express inferred phenotypic change rather than elapsed time. Only the branch lengths change: the topology and the ancestral states in (d) are those in (c). Here species C evolved fast, so its branch lengthens, whereas A and B, which barely diverged, are drawn close together. Because the model is multivariate it uses many traits at once and accounts for their correlations, so redundant traits are not double-counted; because it tolerates missing values it uses every species with any record; and because the result remains a phylogeny, phylogenetic diversity and evolutionary distinctiveness stay defined on it.

### Approach

We proceed in three steps. First, because a fair test must score each description against feature diversity, including the axes nobody measured, we use simulations in which the complete trait space is known: we evolve many traits on a phylogeny, treat only some as measured, and map which description best recovers the complete functional diversity as evolutionary rate variation and trait coverage change. Throughout, performance is measured as surrogacy (Mazel et al., 2018), the area under the curve of functional diversity captured as species are added by greedy complementarity, scaled so that one equals selecting for functional diversity directly and zero equals random selection (Methods). Because that objective, accumulating diversity across a set, differs from ranking individual species, we score both. Second, we test the same descriptions on real data: eight life-history traits from the Amniote database (Myhrvold et al., 2015) across 5,726 mammal species (every terrestrial mammal with a range map) and seven morphological traits from AVONET (Tobias et al., 2022) across 10,048 bird species (every mapped bird present in the phylogeny), with missing records imputed by the same phylogenetic model, on 100 replicate phylogenies per class (Li, 2023; McTavish et al., 2025).

### When time misleads about phenotypic difference

Only a simulation can score a description against feature diversity in full, including the axes nobody measured (Owen et al., 2019). We therefore asked how the choice among these descriptions depends on the two axes any real study faces, taking the three descriptions that require no free parameter: the measured traits, the dated phylogeny, and the trait-scaled phylogeny. Blending, which needs a mixing weight, is taken up below. On simulated phylogenies we evolved many continuous traits, treated only a fraction of them as measured, and scored each description against the full set of traits, measured and unmeasured alike, mapping the preferred one across the two axes any real study faces: how much evolutionary rates vary among lineages, and how completely traits are sampled (Fig. 3, Supplementary Table S8).

Which tool wins depends on both. When more than about three quarters of the traits are measured, selecting on the measured functional metric directly gives the highest surrogacy of the three. When traits are only partially sampled and rates vary among lineages, the broad and realistic regime, the trait-scaled tree is the best surrogate. The dated tree is preferred only in a narrow corner of near-constant rates and sparse sampling, where time is an unbiased if inefficient guide to phenotypic divergence and rescaling from a small sample adds more noise than it removes. Sampling the plane uniformly (Methods), the trait-scaled tree was the best tool in about two thirds of scenarios, the measured functional metric in about a third, and the dated tree in under four percent, falling to under two percent at the rate heterogeneity we estimate for real birds and mammals. The pattern holds across three functional-diversity metrics. Estimating the same axes for real birds and mammals places both far outside the region where a dated tree is preferred, since that depends only on rate heterogeneity, which we can estimate. Whether the trait-scaled tree or the measured traits are preferable depends on how completely feature diversity has been sampled, which no dataset reveals, so we turn to that question next (Fig. 3).

**Figure 3.**
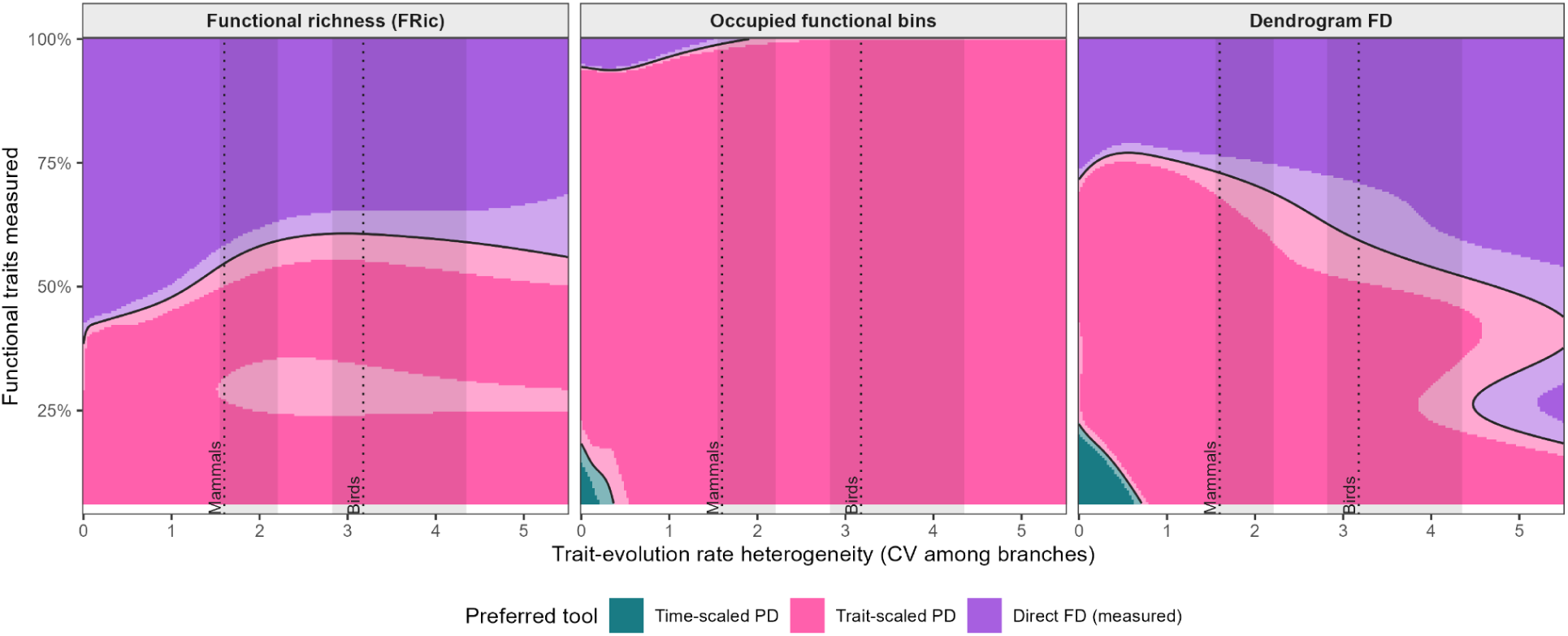
The best surrogate for functional diversity depends on how much evolutionary rates vary and how completely traits are sampled. Simulated assemblages (200 species on a pure-birth phylogeny) in which continuous traits evolved under Brownian motion on a tree whose branch-specific rates were drawn from an uncorrelated lognormal relaxed clock, so that all traits on a branch share its rate. A fraction of the traits was treated as measured, and three prioritization tools were compared by how well each recovers the assemblage’s complete functional diversity: the area under the functional-accumulation curve under greedy complementarity, evaluated against the full trait space including the traits that were never measured. The tools are time-scaled phylogenetic diversity (teal; PD on the dated tree), trait-scaled PD (pink; PD on a tree whose branch lengths are rescaled by the measured traits), and direct functional diversity (violet; greedy selection on the measured functional metric itself). Axes are the realized coefficient of variation of among-branch evolutionary rates and the fraction of the functional trait space that is measured. The parameter space was sampled densely near the boundaries (1,800 simulated assemblages) and each tool’s surrogacy smoothed with a generalized additive model: regions are coloured by the preferred tool, and black curves mark where the leading two are equal. Pale shading marks where the leading margin is within about one standard error of a tie. Panels show three functional-diversity metrics: functional richness (convex-hull volume), occupied functional bins, and dendrogram-based functional diversity. Vertical dotted lines give the rate heterogeneity estimated for real birds and mammals from their phylogenies and traits, with bands spanning the 10th to 90th percentile of a bootstrap across the measured traits. Direct functional diversity is preferred only when nearly all traits are measured; trait-scaled PD is preferred across the broad regime of incomplete sampling with appreciable rate variation; time-scaled PD, the current standard, is preferred only under near-constant rates with sparse sampling. Real birds and mammals fall far outside the region where a dated tree is preferred; which of the other two is preferable for them depends on trait coverage, which no dataset reveals.

The same advantage appears on real data. Using the mammal and bird trait sets described above, we took every possible subset of the measured traits (255 subsets of the eight mammal traits, 127 of the seven bird traits), rescaled the phylogeny using only that subset and scored the result against functional distinctiveness computed on the full trait set (Methods). The result is the one that matters most for practice. When limited to only one or two measured traits, as is common in less studied taxa, the rescaled tree described total functional distinctiveness better than the measured traits themselves: with a single trait, the correlation with complete functional uniqueness was 0.38 for the rescaled tree against 0.13 for the trait alone in birds, and 0.46 against 0.23 in mammals. This advantage was not confined to the traits used for rescaling: scored only against the traits held out of it, the rescaled tree still outperformed the measured traits at one or two traits (Supplementary Table S17), and in simulation it remained the preferred tool across 97 percent of the rate-by-coverage plane (Supplementary Fig. S22) unless rates were fully independent among traits (Supplementary Fig. S23). Measured traits overtook the rescaled tree only at three traits, in both classes (Supplementary Fig. S10). Against the full trait set, the trait-scaled tree exceeded the time-scaled tree at every level of coverage. Because the target in this test is defined by only seven or eight traits, whereas the feature diversity of a real organism has many more axes, the comparison understates rather than overstates the value of carrying traits on the tree.

The advantage does not depend on the assumed model of trait evolution, nor on correcting the way phenotypic distance scales with time. Repeating the simulations under an Ornstein-Uhlenbeck process, an early burst, a two-rate model, and a Brownian model in which rates themselves evolve, trait-scaled metrics were at least as good a surrogate for function as time-scaled metrics under every model, and the same held under alternative patterns of rate variation across traits, different numbers of simulated traits, alternative phylogeny-generating models, and different degrees of dimensionality reduction (Supplementary Figs. S1 to S5). Phylogenetic resolution matters more: as nodes are collapsed into polytomies the dated tree loses its signal first, and trait-scaling degrades gracefully, but below about half resolution the measured traits themselves become the better guide (Supplementary Fig. S6). Because expected phenotypic change accumulates with the square root of elapsed time rather than linearly (Letten & Cornwell, 2015), we also added a square-root-transformed dated tree as a fourth tool. It improved on the untransformed dated tree in 59 percent of simulated scenarios, but it occupied a negligible share of the rate-by-coverage plane and never became competitive where rates vary: correcting the functional form is worth doing, but it is not a substitute for using the trait data (Supplementary Fig. S7).

### Rescale to accumulate diversity, blend to rank species

Rescaling is not the only way to use both sources: the established alternative blends the two pairwise distance matrices, weighting phylogenetic against trait distances by a parameter the analyst chooses (M. Cadotte et al., 2013). We compared the routes on equal terms, giving each the same measured traits and phylogeny, letting each blend choose its own weight by cross-validation, and scoring all against the same complete trait space. Which route is better depends on the objective, and the difference is systematic. When the objective is to accumulate functional diversity across a growing set of species, the task in complementarity-based prioritization, the rescaled tree was the best of all descriptions in 56 percent of scenarios overall and in 76 percent where under a quarter of traits were measured; its surrogacy exceeded that of the better tuned blend by 13 to 16 percent wherever fewer than three quarters of traits were measured, and it beat that blend outright in 76 percent of scenarios (Fig. 4). Both combined routes far outperformed a dated tree, whose surrogacy was less than half theirs. When the objective is instead to rank individual species by distinctiveness, the ordering reverses: a blend was preferred in 40 percent of scenarios and the rescaled tree alone in under one percent, with the measured traits preferred in the rest, chiefly where coverage exceeded a quarter. Which tree a blend is built on matters little once its weight is tuned (Supplementary Methods). The same reversal appears on real data: blending predicted species’ total functional distinctiveness better than either tree wherever its weight could be tuned, which requires at least two traits, whereas with a single trait no blend is available and the rescaled tree is the best description that can be built (Supplementary Table S12). For selecting areas on real ranges the two routes were close, rescaling ahead for convex-hull richness and blending ahead for occupied-bin richness, and both exceeded the dated tree (Supplementary Table S14). That rescaling is the stronger route when diversity is accumulated is what makes it the natural choice for reserve and species selection, which we turn to next.

**Figure 4.**
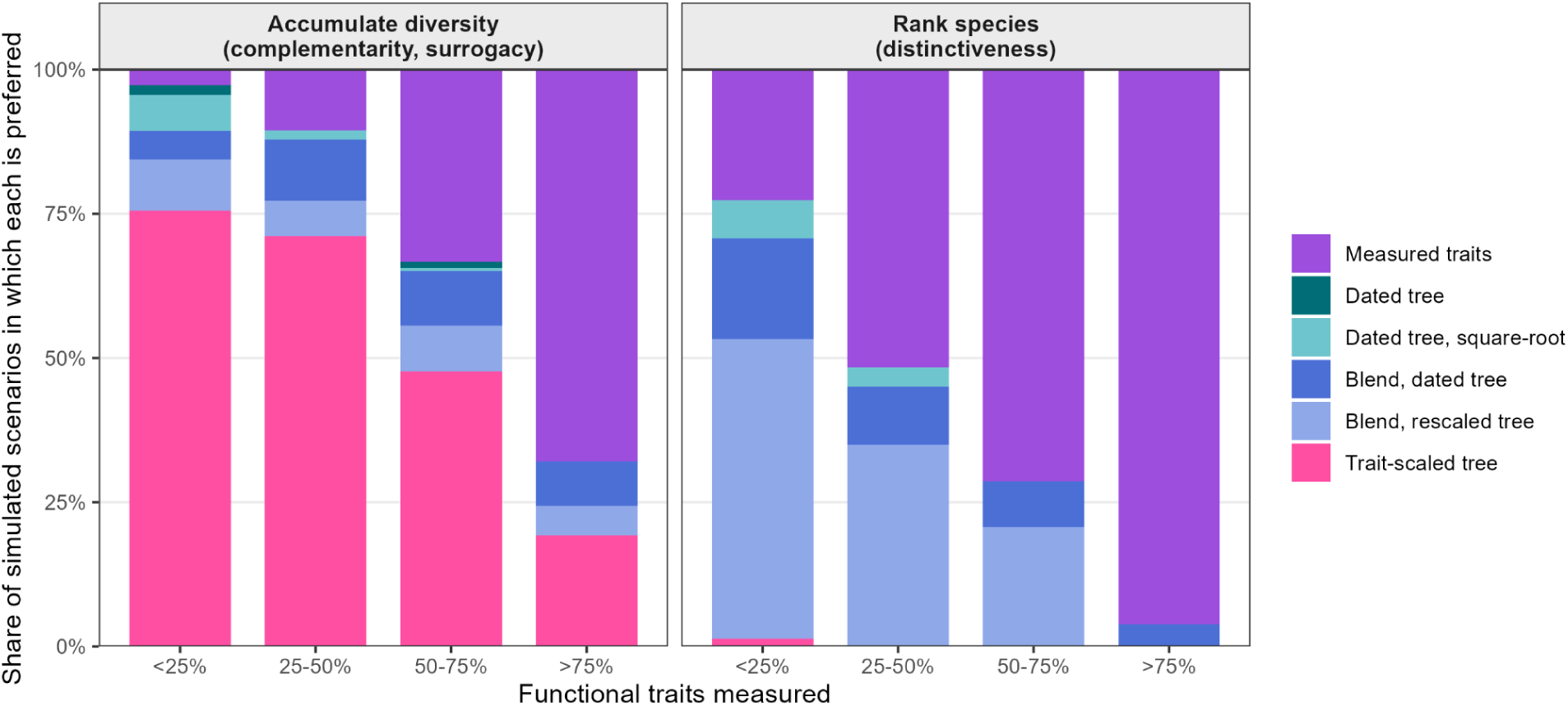
Which description of functional difference is preferred depends on the objective. Identical simulations, identical criteria, scored two ways against the same complete trait space, so that the two panels differ only in what is being asked. Left: the accumulation objective, the area under the curve of functional diversity captured as species are added by greedy complementarity, which is what representation-based prioritization asks. Right: the ranking objective, the correlation between each criterion’s nearest-neighbour distinctiveness and nearest-neighbour uniqueness in the complete trait space, which is what schemes that score individual species ask. Bars give the share of 250 simulated scenarios in which each criterion was preferred, within bins of how completely traits were measured; each criterion counts as one competitor. Both blended criteria choose their own mixing weight by cross-validation within the measured traits (Methods), so the comparison between them reflects the phylogenetic component rather than a weight that happens to suit one of them. Where the goal is to accumulate diversity the trait-scaled phylogeny is preferred most often (56 percent of scenarios, and 76 percent where under a quarter of traits are measured) and a blend in 15 percent; where the goal is to rank species the ordering reverses, with a blend preferred in 40 percent and the trait-scaled phylogeny alone in under one percent. Measured traits take over under both objectives once most traits are in hand, reaching 95 percent of scenarios above three-quarters coverage under the ranking objective. A dated tree, whether or not its branch lengths are square-root transformed, is preferred in under four percent of scenarios under either objective and at any level of coverage. Which tree a blend is built on makes little difference once each blend is tuned: the trait-scaled component is better in 53 and 54 percent of scenarios under the two objectives (Supplementary Methods).

Two practical differences separate the routes beyond performance. Blending returns a distance matrix rather than a tree, so phylogenetic diversity, evolutionary distinctiveness, and complementarity-based selection are not defined on it without first imposing a clustering that is no longer the phylogeny; and it requires a weight for which the literature offers no default, conventionally sweeping the whole range and reading the resulting curve as a diagnostic. A sweep yields a curve rather than a value, which is uninformative when a single ranking is needed, so we give a way to estimate the weight from the data in hand: each measured trait is held out in turn and the weight chosen to reproduce its distance structure from the remaining traits and the phylogeny. Tuned this way, and where the traits in hand are the target, the blend retains 94 percent of the performance of the weight that would have been chosen with hindsight, with the shortfall narrowing as trait coverage improves (Supplementary Table S13). Where a phylogeny itself is required, or where diversity is to be accumulated rather than species ranked, rescaling remains the better route; where species are to be ranked and only two or three traits are in hand, we recommend blending, tuned this way; with more traits than that the measured traits are as good or better, and the tuning itself can misfire.

### What real data can and cannot decide

On real data only two of the three tools can be compared head to head. Success has to be scored against the traits we actually have, which makes the measured-trait metric the denominator of the comparison rather than a competitor: it cannot lose against itself. What real data can decide is which set of branch lengths makes a phylogeny a better surrogate, and that is what we tested, using the surrogacy framework of Mazel et al. (Mazel et al., 2018). For a given taxon and trait set, surrogacy asks how much of the functional diversity gained by selecting species to maximize functional richness directly is also gained by selecting species to maximize phylogenetic diversity instead; a value of one means phylogeny is as good as maximizing function directly, and zero means it is no better than random (Fig. 5, Methods). In practice, a surrogacy of 0.9 means that selecting species on the phylogeny alone secures 90 percent of the functional diversity that selecting on the traits themselves would have added over a random choice; the index measures how little is lost by not having the traits, not how much diversity is protected in absolute terms. Across birds and mammals, and across both shared and taxon-specific trait sets, trait-scaled phylogenetic diversity was a strong surrogate, with mean surrogacy between 0.89 and 0.99. Time-scaled phylogenetic diversity was far weaker and highly variable, from near zero for mammals to about 0.6 for birds. Trait-scaled diversity was the better surrogate in 399 of the 400 replicate trees across taxa and trait sets (Supplementary Table S1). Because a taxon’s two trees differ only in their branch lengths, the entire difference is attributable to those lengths.

The same holds on the data of Mazel et al. (Mazel et al., 2018) themselves. We re-ran their analysis with their code, species, phylogenies, and four EltonTraits variables, changing only the branch lengths of the tree used to select the maximum-phylogenetic-diversity sets, which we rescaled with a subset of their own continuous traits (Supplementary Methods, Supplementary Table S16). In birds, rescaling with body mass alone raised their surrogacy index from 0.37 to 0.51, and all continuous EltonTraits axes raised it to 0.58, while the share of random species sets that beat the maximum-diversity set fell from 13 to about 6 percent. In mammals, body mass alone lowered surrogacy, to 0.33, but body mass with diet raised it from 0.52 to 0.72 and halved the unreliability. Two of the four traits that Mazel et al. measured were therefore enough to make their phylogeny a more reliable surrogate than the dated tree, on their own data and by their own index.

**Figure 5.**
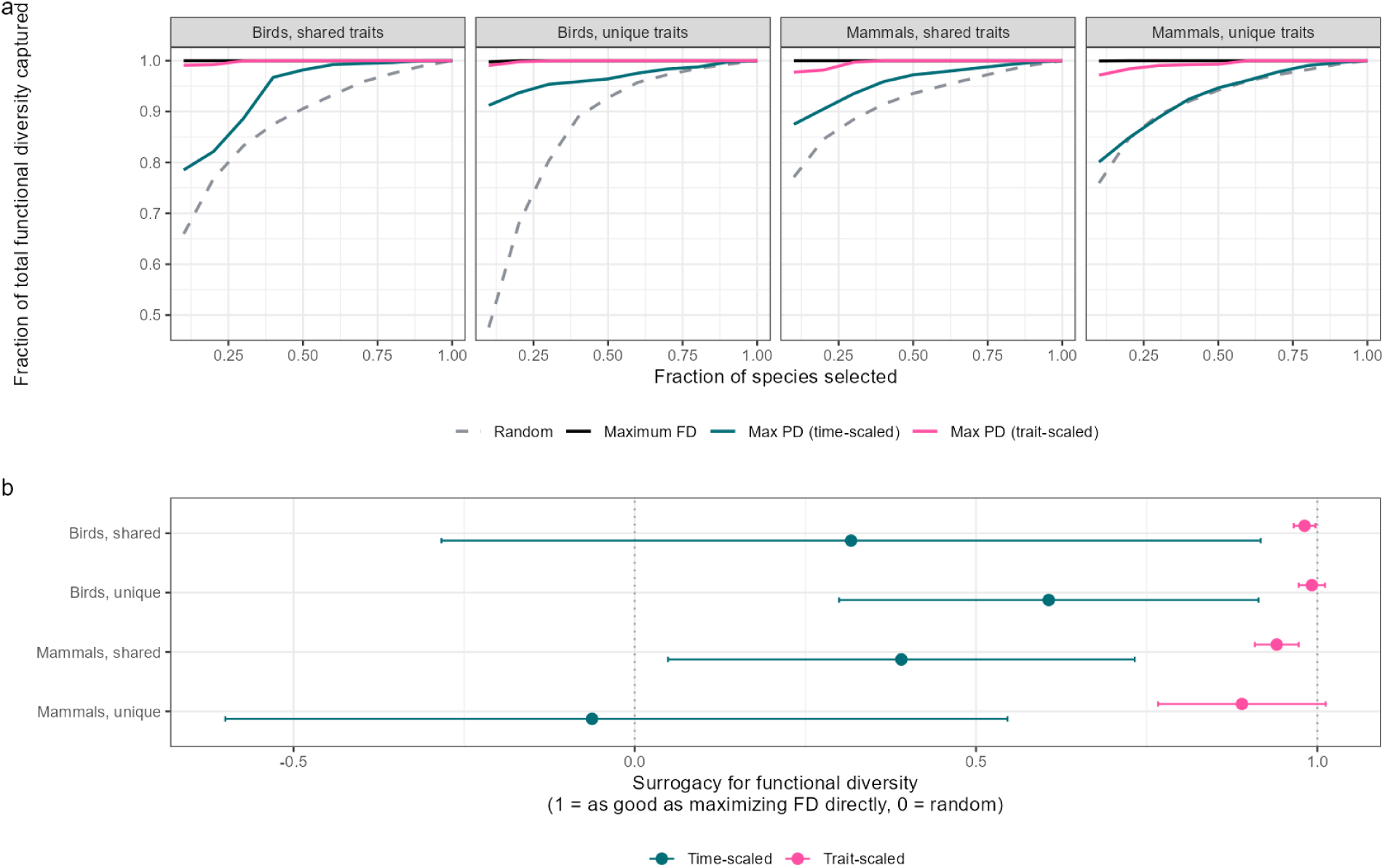
On real birds and mammals, trait-scaled phylogenetic diversity is a strong surrogate for functional diversity and time-scaled diversity is weak and variable. (a) Functional-diversity accumulation curves for birds and mammals under shared and unique trait sets: the fraction of total functional diversity captured as species are added by greedy complementarity, ordering species to maximize phylogenetic diversity on the trait-scaled tree (pink) or the time-scaled tree (teal), to maximize functional diversity directly (maximum FD, black), or at random (grey dashed). (b) Surrogacy for functional diversity (mean and 95 percent confidence interval over 100 replicate trees), where 1 means phylogenetic prioritization captures functional diversity as efficiently as maximizing it directly and 0 means no better than random, for the trait-scaled (pink) and time-scaled (teal) trees. Trait-scaled phylogenetic diversity is a strong surrogate (about 0.89 to 0.99) in every taxon and trait set, whereas time-scaled diversity is weaker and highly variable.

The gain comes from scaling to traits specifically, not merely from abandoning time. In mammals, a molecular phylogeny predicted functional uniqueness no better than the time-scaled tree (Supplementary Table S10), so substituting one non-trait currency for another does not help.

One caveat concerns how functional diversity itself is measured. Convex-hull functional richness, the standard metric and the one used above, is set entirely by the species at the edges of trait space, so it is fully captured as soon as those few extreme species are included and gives no further credit for protecting the functionally distinct species that lie in the interior (Supplementary Fig. S11). We therefore repeated the analysis with a density-aware alternative, occupied-bin richness (Mouillot et al., 2013), which counts the distinct regions of trait space that are actually filled and so rewards interior as well as extreme species (Methods). Trait-scaling remained the better surrogate under this metric as well, and at four of the five bin resolutions tested (Supplementary Table S6), confirming that its advantage reflects the branch lengths rather than a quirk of the convex-hull measure.

### Which species to protect

The choice of branch lengths changes which species a conservation programme would single out. Evolutionary distinctiveness, a standard criterion for prioritizing species and now an adopted indicator of the status of the tree of life (Gumbs, Chaudhary, et al., 2023; Robuchon et al., 2023), was only weakly to moderately correlated between the two trees (0.36 in mammals, 0.48 in birds), so the two single out substantially different species (Table 1, Fig. 6c,d). Only 29 of the 100 most distinct mammals and 21 of the 100 most distinct birds on the trait-scaled tree are among the top 100 on the dated tree (Supplementary Table S15), and the two lists differ in character: the dated tree favours long-isolated relicts such as the monotremes, the monito del monte (*Dromiciops gliroides*), the hoatzin (*Opisthocomus hoazin*), and the kagu (*Rhynochetos jubatus*), whereas the trait-scaled tree favours lineages whose phenotypes have changed most, among them the elephants (*Elephas* and *Loxodonta*), the naked mole-rat (*Heterocephalus glaber*), the kiwi (*Apteryx*), and the emu (*Dromaius novaehollandiae*). Species rise on the trait-scaled tree where much phenotypic change was inferred along their own branch, and fall where a long-isolated lineage has ordinary values on the measured traits, as the platypus (*Ornithorhynchus anatinus*) and the hoatzin do (Fig. 6c,d). More importantly, trait-scaled distinctiveness was a much better predictor of a species’ functional uniqueness than time-scaled distinctiveness (0.76 against 0.37 in mammals, 0.65 against 0.39 in birds; Fig. 7). This relationship is not guaranteed by construction: distinctiveness on the trait-scaled tree is a share of branch length summed over the whole phylogeny rather than a distance to a nearest neighbour, and the trait-subset sweep above shows that a tree carrying a single trait predicts uniqueness on the full trait set better than that trait does on its own. Prioritizing evolutionarily distinct species on a dated tree therefore systematically undervalues the species that are functionally most unusual, and rescaling branches to trait evolution corrects this using the same traits that any functional analysis already requires.

**Figure 6.**
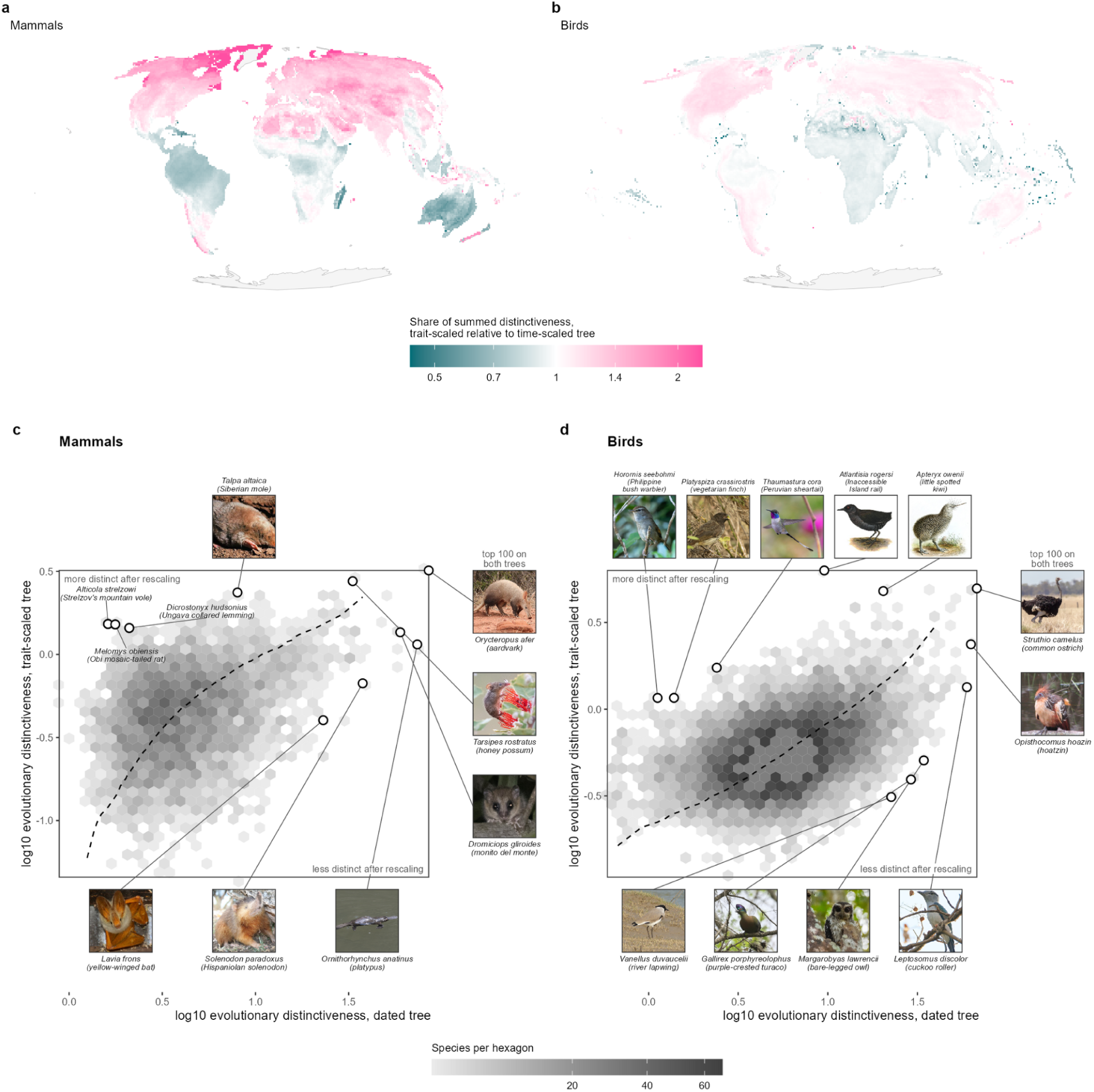
Rescaling branch lengths changes which species are prioritized far more than it changes where distinctiveness lies. (a, b) The share of each class’s summed evolutionary distinctiveness held by each 100 km cell on the trait-scaled tree, relative to the same share on the time-scaled tree, for mammals (a) and birds (b). Each species’ distinctiveness (fair proportion, averaged over 20 replicate trait-scaled trees) was divided by the class total and summed over the species present in a cell, so a cell’s value is the fraction of the class’s distinctiveness that occurs there; the map shows the ratio of the trait-scaled to the time-scaled fraction. Pink cells hold a larger share on the trait-scaled tree (2 means double), teal cells a smaller share (0.5 means half) and white cells the same share; both panels share one colour scale, clipped at 2.3-fold, and cells with fewer than five species are blank. The two shares are tightly correlated (Spearman 0.96 in mammals, 0.994 in birds): 93 percent of bird cells and 38 percent of mammal cells lie within 20 percent of equality, and in mammals the trait-scaled tree places more distinctiveness at high northern latitudes and in Patagonia and less in Amazonia and Australia. (c, d). Evolutionary distinctiveness on the time-scaled tree against the trait-scaled tree, both on log10 scales, for every mammal (c; 4,181 species) and bird (d; 9,715) with a trait record, shown as the number of species per hexagon. The dashed curve is the line of equal rank: at each dated-tree value it gives the trait-scaled value with the same percentile, so a species on the curve holds the same rank on both trees, a species above it ranks higher after rescaling and one below it lower; a 1:1 line is not meaningful because the axes have different units. Ringed points are examples, joined to a photograph where an openly licensed one exists: the three most distinct species on each tree and the three largest rank changes in each direction among species in the top 10 percent on either tree, limited to species with at least three quarters of the traits recorded and to one species per genus. Photographs along the top are species that rank higher after rescaling, those along the bottom rank lower, and those at the right are in the top 100 on both trees (credits and licences in Supplementary Table S18). Rank correlation between the trees is 0.30 in mammals and 0.41 in birds; 29 mammals and 21 birds are in the top 100 on both. Species rise where their measured traits changed greatly along their own branch and fall where a long-isolated lineage has unremarkable values on the measured axes, so that its distinctiveness lies on axes nobody measured.

**Figure 7.**
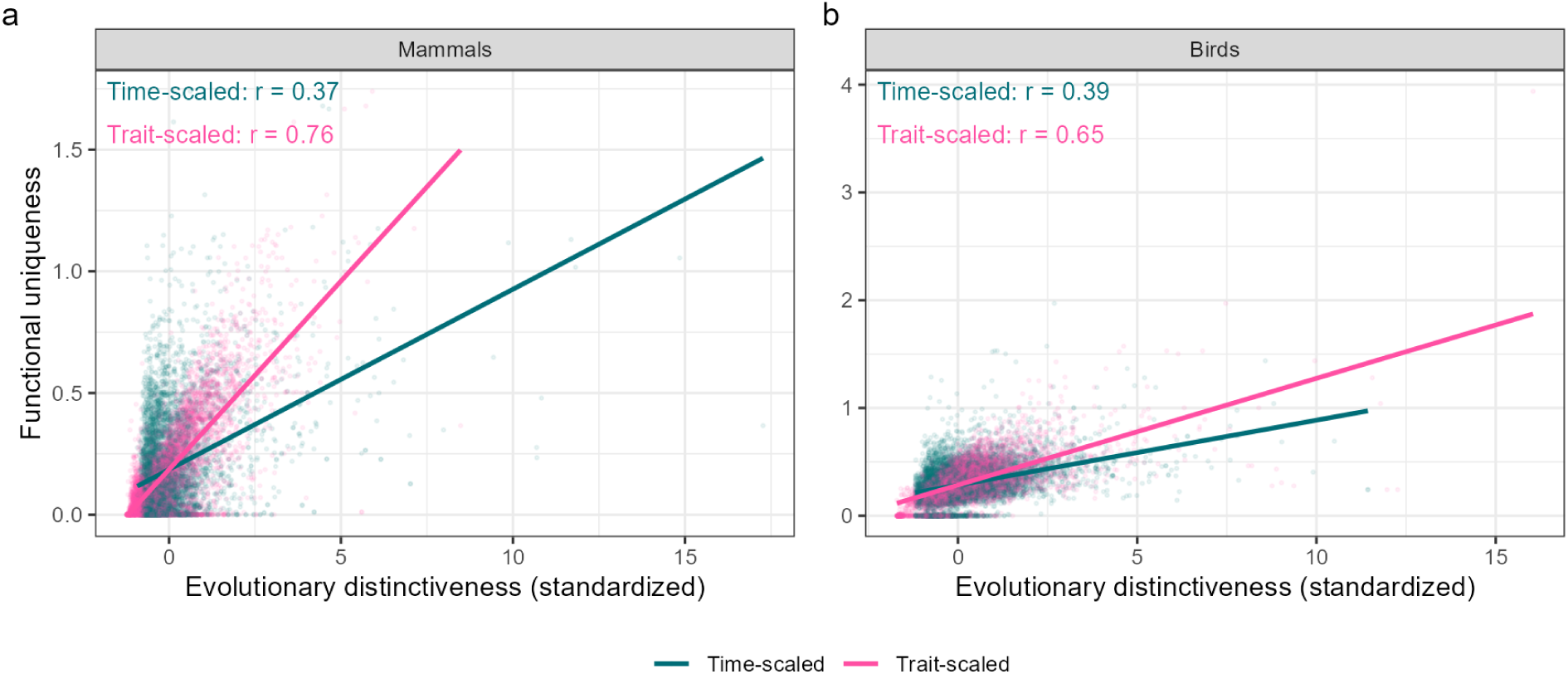
Trait-scaled evolutionary distinctiveness is a better guide to functional uniqueness than time-scaled distinctiveness. Each point is a species, plotted by its standardized evolutionary distinctiveness (ED) on the time-scaled (teal) or trait-scaled (pink) phylogeny against its functional uniqueness (its distinctiveness in multivariate trait space; Methods), for mammals (a) and birds (b). Solid lines are ordinary least-squares fits and r is the Pearson correlation between ED and functional uniqueness. Spearman rank correlations, which are insensitive to the long right tail of distinctiveness, give the same ordering (mammals 0.68 against 0.27, birds 0.62 against 0.35), as does excluding the species whose nearest neighbour has identical trait values (uniqueness of zero; 13 percent of mammals and 4 percent of birds). In both taxa the trait-scaled relationship is stronger and steeper (mammals r = 0.76 against 0.37; birds r = 0.65 against 0.39), so ranking species by time-scaled distinctiveness, a standard conservation criterion, systematically undervalues the functionally most unusual species, whereas rescaling branch lengths to trait evolution corrects this. Distinctiveness is z-scored within each taxon and tree; results use the taxon-specific (unique) trait sets and all species on the full imputed phylogeny. The reshuffling of distinctiveness between the two trees is shown in Fig. 6c,d (and on linear axes in Supplementary Fig. S15), and the shared-trait version of this figure in Supplementary Fig. S16.

**Table 1.** The ten most evolutionarily distinct mammals and birds on the dated and the trait-scaled phylogeny.

| **Taxon** | **Rank** | **Dated phylogeny** | **Trait-scaled phylogeny** |
|---|---|---|---|
| Mammals | 1 | *Orycteropus afer\** | *Orycteropus afer\** |
| Mammals | 2 | *Ornithorhynchus anatinus* | *Tarsipes rostratus* |
| Mammals | 3 | *Dromiciops gliroides* | *Talpa altaica* |
| Mammals | 4 | *Tachyglossus aculeatus* | *Ochotona koslowi* |
| Mammals | 5 | *Zaglossus bartoni* | *Elephas maximus* |
| Mammals | 6 | *Zaglossus bruijnii* | *Heterocephalus glaber* |
| Mammals | 7 | *Zaglossus attenboroughi* | *Loxodonta cyclotis* |
| Mammals | 8 | *Cyclopes didactylus\** | *Loxodonta africana* |
| Mammals | 9 | *Ptilocercus lowii* | *Cyclopes didactylus\** |
| Mammals | 10 | *Laonastes aenigmamus* | *Myocastor coypus* |
| Birds | 1 | *Struthio camelus\** | *Atlantisia rogersi* |
| Birds | 2 | *Struthio molybdophanes\** | *Struthio camelus\** |
| Birds | 3 | *Opisthocomus hoazin* | *Struthio molybdophanes\** |
| Birds | 4 | *Leptosomus discolor* | *Apteryx owenii* |
| Birds | 5 | *Anseranas semipalmata* | *Dromaius novaehollandiae* |
| Birds | 6 | *Steatornis caripensis* | *Sagittarius serpentarius\** |
| Birds | 7 | *Sagittarius serpentarius\** | *Apteryx haastii* |
| Birds | 8 | *Urocolius macrourus* | *Balaeniceps rex* |
| Birds | 9 | *Eurypyga helias* | *Apteryx rowi* |
| Birds | 10 | *Rhynochetos jubatus* | *Apteryx mantelli* |

Species are ranked by evolutionary distinctiveness (fair proportion) within each class, computed on all species of the full imputed phylogeny; values on both trees are averaged over 20 replicate phylogenies. The dated tree rewards long isolation whereas the trait-scaled tree rewards the amount of phenotypic change inferred along a lineage, so closely related species that share a long stem, such as four of the five kiwi, enter together. Asterisks mark species in the top ten on both trees. Supplementary Table S15 lists the top 100 species per class with their distinctiveness, rank on each tree, and functional uniqueness.

That evolutionary and functional priority rankings disagree is well documented (Pimiento et al., 2020; Somekh et al., 2025), but the prevailing response has been to adopt one currency or the other, with phylogenetic indices underpinning the lists used in conservation policy (Gumbs, Chaudhary, et al., 2023; Gumbs, Gray, et al., 2023; Isaac et al., 2007) and functional indices reported alongside them rather than merged with them. Attempts to use both are comparatively rare, and take one of two forms: a composite of two indices (Somekh et al., 2025), or a weighted mixture of two distance matrices (M. Cadotte et al., 2013). Correcting the branch lengths is a different kind of answer: it makes a single index track both, because the quantity being summed along the tree is phenotypic difference in the first place. The comparison here is between branch lengths, holding everything else equal; where the goal is specifically to rank species and trait data are already in hand, blending trait and phylogenetic distances does better still than either tree, and we return to that choice in the Discussion.

### Which places to protect, and what a richness null reveals

Which places to protect changes far less than which species. Selecting cells by complementarity to maximize phylogenetic diversity until no cell adds further diversity, 72 percent of the cells chosen on the trait-scaled tree were also chosen on the time-scaled tree in mammals and 78 percent in birds, whereas only about a quarter of the 100 most distinct species were shared between the trees (Supplementary Table S15); the places the two trees select are largely the same, and most lie outside the richest 5 percent of cells (Supplementary Fig. S21). The same agreement holds for where distinctiveness itself is concentrated: the share of a class’s summed distinctiveness held by each cell is nearly identical on the two trees in birds and, in mammals, differs mainly by a shift of distinctiveness toward high northern latitudes and Patagonia and away from Amazonia and Australia (Fig. 6a,b), a poleward shift that phylogenetic diversity itself shows in both classes (Supplementary Discussion 1, Supplementary Figs. S13, S14 and S19, Supplementary Table S11). Selecting 100 km grid cells by complementarity, we measured how much functional diversity accumulates as protected area grows, comparing cells chosen to maximize phylogenetic diversity on the time-scaled or the trait-scaled tree against cells chosen to maximize functional diversity directly or at random (Methods). Because the existing reserve network already holds most diversity at this coarse resolution, we built these curves from scratch rather than seeding them with current reserves, and report existing protection separately: at a 100 km grid scale the current network of strictly protected areas already contains roughly 86 percent of mammal and 90 percent of bird species and most of their functional and phylogenetic diversity (Supplementary Table S5), a coarse upper bound that reflects the grid scale rather than fine-scale protection. Against that backdrop, trait-scaled prioritization captured functional diversity better than time-scaled prioritization in all eight combinations of taxon, trait set and metric (Supplementary Fig. S18, Supplementary Table S2), with the underlying accumulation curves in Supplementary Fig. S12 and the full set of metrics and trait sets in Supplementary Fig. S17. The margins were smaller than among species, because a few species-rich cells already hold the extreme phenotypes that these metrics reward. In simulation, where cells can be scored against the unmeasured traits, trait-scaling is preferred across the same broad regime as for species (Supplementary Fig. S8).

Prioritizing at the level of grid cells also exposes an issue that applies to phylogenetic prioritization in general. Metrics that reward representing every functional group evenly, such as the total branch length of a functional dendrogram or a range-weighted measure of functional endemism, are governed mainly by the number of species a cell contains (Rodrigues & Gaston, 2002; Winter et al., 2013). Time-scaled phylogenetic diversity is itself strongly correlated with species richness, so on these metrics it appears to be an excellent surrogate; but a criterion that simply ranks cells by species richness does at least as well (Supplementary Fig. S18, Supplementary Tables S3, S4 and S7). The apparent advantage of time-scaling on these metrics is therefore a species-richness effect rather than a property of the branch lengths. Trait-scaling looks weaker on them for precisely the reason it is valuable elsewhere: it weights functionally distinct species above species counts, so it does not merely track richness.

When the objective emphasizes distinct rather than merely numerous functions, trait-scaling is the strongest criterion we tested. Ranking cells by functional endemism, which highlights where range-restricted and functionally unusual species concentrate, trait-scaled prioritization beat the species-richness baseline in every replicate, for every taxon and trait set, and matched or exceeded time-scaling on the taxon-specific trait sets (Supplementary Fig. S18, Supplementary Table S4). Reporting a species-richness baseline alongside phylogenetic prioritization thus separates genuine functional signal from richness, and shows that trait-scaling contributes most exactly where conservation planning cares most: in capturing the functionally distinct and the range-restricted.

## Discussion

These results resolve an argument that has run, unsettled, since phylogenetic diversity was first proposed (Faith, 1992; Mazel et al., 2017, 2018; Owen et al., 2019). Whether phylogenetic diversity captures functional diversity has been contested as though phylogeny were a single thing (Mazel et al., 2018; Owen et al., 2019), when in fact a tree bundles two separable claims: a topology, which encodes shared ancestry, and a set of branch lengths, which encodes how much difference that ancestry implies. The two can be separated in practice: Cadotte (M. W. Cadotte, 2015) found the relationship between phylogenetic diversity and ecosystem function insensitive to the branch lengths used, whereas for capturing functional diversity we find the branch lengths decisive. Our two trees share an identical topology, differing only in their branch lengths, so the failure that has been attributed to phylogeny belongs to the units alone. Read that way, both positions in the exchange were partly right: the tree does carry functional information, and time-scaled branch lengths do squander much of it. In replying to that exchange, Mazel et al. (2019) named trait choice, trait number and trait measurement as the essential next test of the gambit. Varying all three is what the coverage axis of Fig. 3 and the trait-subset sweep of Supplementary Fig. S10 do, and the answer is that the gambit holds or fails according to the units the branches are measured in rather than the traits chosen. The two currencies also fail in opposite directions for species nobody has measured: a dated tree grants such a species all of its elapsed time, a trait-scaled tree grants it nothing beyond its ancestors, and which error is preferable depends on how much of the clade is unmeasured, which is what the coverage axis of Fig. 3 maps.

The practical question that follows is which description of biological difference to use, and the answer turns on three things a researcher can assess for their own system: what the objective is, how completely traits are measured, and how much evolutionary rates vary. Combining traits with the phylogeny beats either alone wherever trait coverage is partial, which is the general result, but which route to combine by depends on the case. Rescaling the tree is preferred when species are selected to accumulate functional diversity, across all five models of trait evolution we tested. Blending the distances is preferred when the goal is to rank individual species and fewer than half the traits are measured; above that threshold the measured traits are best used directly. For selecting areas the two are close on real ranges (0.937 against 0.928 for convex-hull richness, rescaling ahead in seven of ten replicate trees, and 0.904 against 0.950 for occupied bins, blending ahead in seven of ten), and both remain ahead of a dated tree. We therefore recommend rescaling where diversity is accumulated, and blending where species are ranked and trait coverage is partial. Rescaling additionally returns a phylogeny, so it is the only one of the two that leaves phylogenetic diversity and evolutionary distinctiveness defined. In both cases a dated tree is the weakest option: across the space we mapped it was preferred in under four percent of scenarios, and in under two percent at the rate variation we estimate for birds and mammals. There is a further reason not to treat time as a fixed currency: the diversification histories that produce a dated tree are not uniquely identifiable from the tree itself (Louca & Pennell, 2020), so dated branch lengths already carry inferential uncertainty before any assumption about phenotype is added.The corner in which a dated tree is the best available choice is real, requiring near-constant rates and very few measured traits, but it is small, and it is precisely the corner that current practice implicitly assumes is everywhere.

Why the combination should win is worth stating plainly, because it runs against a common expectation that phylogenies are a stopgap to be retired as trait databases fill. Trait coverage is always partial, so a functional metric describes only the measured slice of feature diversity, and the gap will not close simply by measuring more (Laughlin, 2014; Mouillot et al., 2021). A phylogeny carries information about feature diversity whether or not it was measured, and comparing a rescaled tree with the traits used to rescale it gauges how much of that space those traits have covered: where the tree still outperforms them, the measured axes are not yet the whole story. Rescaling combines the two, and the result is not merely a better tree but a better description of function than the traits themselves provide: with one or two traits in hand, a rescaled tree recovered species’ total functional distinctiveness better than those traits did, in both birds and mammals, with measured traits overtaking it only once three or more were available. Because the target in that test was defined by seven or eight traits, whereas real feature diversity has many more axes, the comparison understates rather than overstates the value of putting traits on the tree. This bears on a broader question in conservation, whether protecting evolutionary history secures feature diversity that measuring traits directly cannot (Tucker et al., 2019): it can, provided the branches are measured in units of phenotype.

The consequences of changing the branch lengths are uneven across conservation applications, and the asymmetry is itself the result. Which species would be prioritized changes substantially, because distinctiveness computed on the two trees identifies largely different species and only the trait-scaled version tracks functional uniqueness closely (Fig. 6). Which places would be prioritized changes much less, because spatial phylogenetic diversity is strongly correlated with species richness (Rodrigues & Gaston, 2002; Winter et al., 2013), so much of what area-level phylogenetic prioritization achieves is a richness effect (Cardillo, 2023).

That distinction only became visible because we scored every criterion against a species-richness null, and we would argue that such a null belongs in any spatial prioritization that claims a benefit from phylogeny. Where the objective rewards distinct rather than numerous functions, the branch lengths matter again, and trait-scaling outperforms both alternatives.

Four practical boundaries deserve emphasis. First, imputing missing trait values is not a substitute for this approach and does not address the same problem: imputation fills gaps on axes somebody already chose to measure, whereas rescaling propagates divergence on axes nobody measured at all. Second, correcting how phenotypic distance scales with time is worth doing but is not a substitute either. Square-root transforming a dated tree, which matches the expected accumulation of phenotypic change under Brownian motion (Letten & Cornwell, 2015), improved on the untransformed tree in most simulated scenarios and was the better of the two on real mammal data when only a single trait was available, yet it never became competitive once rates varied among lineages. Third, the choice of functional metric matters as much as the choice of branch lengths (Tucker et al., 2017): convex-hull richness saturates once a few extreme species are captured, and it is on density-aware and distinctiveness-based metrics that trait-scaling helps most. Fourth, two evolutionary regimes limit the benefit: under strong stabilizing selection little functional signal survives for any tree to recover, and under an early burst, where divergence is concentrated deep in the tree, a dated tree already captures functional structure well.

Two limits and one direction remain. The approach is only as good as the traits chosen and the ancestral reconstruction used, and reconstructing ancestral states has intrinsic limits (Gascuel & Steel, 2020; Sober & Steel, 2014); reassuringly, the Brownian reconstruction used here was robust in simulation even when traits evolved under markedly non-Brownian processes. Rescaling also assumes a single evolutionary model, which points to the natural next step: detect the model that best fits each trait and rescale under it, rather than under an assumed Brownian process. Incorporating fossils would sharpen estimates of past trait change (Slater et al., 2012), and broader trait and taxon sampling would extend the approach across the tree of life. Requiring only a phylogeny and trait data, it already applies wherever both exist.

## Methods

### Phylogenies, traits, and ranges

We analysed birds and mammals, using 100 replicate phylogenies per taxon to propagate phylogenetic uncertainty: mammal trees were assembled with the rtrees package (Li, 2023) from 100 trees of the VertLife mammal phylogeny (Upham et al., 2019), grafting the 571 mapped species absent from that phylogeny at a random position within their genus or, where the genus was absent, their family, so that grafting uncertainty varies across replicates; synthesis trees of this kind recover phylogenetic diversity and related metrics computed on fully resolved trees closely (Li et al., 2019). Bird trees were sampled from the McTavish et al. (2025) global bird phylogeny with the clootl package (Miller et al., 2026). For each taxon we used two trait sets. A shared set of two traits available for both classes, adult body mass and litter or clutch size (Amniote database; Myhrvold et al., 2015), allows a direct cross-taxon comparison; taxon-specific sets capture more of each group’s functional variation, using mammalian life-history traits from the Amniote database and avian morphological traits from AVONET (Tobias et al., 2022). The Amniote traits dataset records maximum longevities of under one year for 108 mammal species, most of them data-entry errors, and a further 99 values implausibly short relative to the species’ closest relatives; we corrected these from independent databases where possible and otherwise set them to missing for imputation (Supplementary Methods). All traits were log-transformed, because they span orders of magnitude and are strongly right-skewed on their original scales whereas the Brownian model assumes approximately Gaussian change, and all were standardized to zero mean and unit variance, and strongly correlated traits were reduced to a single representative (Supplementary Methods). Species ranges were taken from the IUCN Red List (mammals; IUCN, 2024) and BirdLife International (birds; BirdLife International & Handbook of the Birds of the World, 2024), keeping extant, resident, breeding and non-breeding range and removing vagrant and passage portions. Both classes were restricted to species that live and feed on land: marine mammals (cetaceans, sirenians, pinnipeds and the sea otter *Enhydra lutris* , about 130 species) and seabirds (penguins, tubenoses, tropicbirds, gannets and boobies, frigatebirds, cormorants, pelicans, gulls and terns, skuas, auks and phalaropes, about 350 species), which feed at sea and come ashore only to breed or rest, were excluded, because their ranges are oceanic, so a terrestrial grid describes neither where they occur nor what protecting a cell would secure for them, and because their conservation operates through marine instruments; species that also hunt on land or along the shore, such as the polar bear (*Ursus maritimus*), which takes terrestrial prey and dens on land, were retained (Supplementary Methods). Ranges were projected to a cylindrical equal-area coordinate system, clipped to land, and rasterized at 100 km resolution, the grain at which expert range maps become reliable records of occurrence (Hurlbert & Jetz, 2007); a cell was scored as occupied if any part of a range polygon intersected it. This left 5,725 mammal and 10,050 bird species with ranges, all of which are in the mammal phylogeny and all but two in the bird phylogeny. One further mammal in the phylogeny, *Peromyscus dickeyi*, occupies no cell of the grid and enters only the species-level analyses. Because the bird phylogeny is complete, we pruned it, and the trait-scaled trees and trait tables derived from it, to the 10,048 mapped species, so that every analysis of either class uses the same species (Supplementary Methods).

### Four descriptions of functional difference

We compared four ways of describing how different species are, each given the same measured traits and the same phylogeny: the measured traits alone, the dated phylogeny alone, and two ways of combining them, blended distances and a trait-scaled phylogeny. Each is defined in turn below. The first uses the measured traits directly, as distances in the functional space defined below. The second uses the dated phylogeny, as patristic distance or as branch lengths on the tree itself. The remaining two combine both sources. Blended distances mix the two pairwise distance matrices as (a P^p + (1 − a) F^p)^(1/p), where P is phylogenetic distance and F is trait distance, with each matrix scaled to unit maximum first so that the weight *a* governs the two sources rather than their units (M. Cadotte et al., 2013); because a blended matrix is not a tree, and several of the criteria we evaluate require one, blends were converted to trees by UPGMA wherever a tree was needed. Trait-scaled phylogenies instead rescale the tree: we used scale_branches_multidimensional in the R package traittree (Maitner, 2026), which fits a multivariate Brownian-motion model and infers trait values at every internal node, and at any tips with missing data, as best linear unbiased predictions, using the phylopars method (Bruggeman et al., 2009) as implemented in Rphylopars (Goolsby et al., 2017); this reconstruction accounts for covariance among traits and for incomplete trait data, both common in trait datasets. Because these are point predictions, a species with no record in any trait is placed at the reconstructed value of its parent node and receives a terminal branch of zero length: the trait-scaled tree credits such a species with its ancestors’ change but with none of its own, whereas the dated tree credits it with its full elapsed time. This affects 27 percent of mammal species and 3 percent of bird species in the taxon-specific trait sets, none of which rank among the 100 most distinct species on the trait-scaled tree (Supplementary Fig. S20); the cost of unmeasured species is quantified along the trait-coverage axis of the simulations (Fig. 3), where the true traits are known. Each branch length is then replaced by the phenotypic distance between the reconstructed values at the two nodes it connects, measured as the Euclidean distance in standardized trait space, so that branches express inferred phenotypic change rather than time while the topology is left unchanged. The reconstruction operates on the raw standardized traits, not on reduced axes. Because the topology is preserved, the time-scaled and trait-scaled trees of a given replicate differ only in their branch lengths, and any difference in performance between them is attributable to the branch lengths alone. Under clock-like evolution the two trees rank branches alike, but they are not proportional. Expected phenotypic change grows with roughly the square root of elapsed time under Brownian motion, and with about the 0.8 power for the reconstructed values used here, because ancestral reconstruction shrinks internal states in a branch-length-dependent way. We rescaled using all selected traits jointly, since our focus is overall phenotypic difference rather than divergence along any one axis, and, for comparison, using each trait individually (Supplementary Methods). The blend requires a weight, which the trait-scaled tree does not; we estimate it by cross-validation within the measured traits and fix the exponent at one, the linear mixture, having confirmed that the conventional value of two (M. Cadotte et al., 2013) leaves the comparison with rescaling unchanged (Supplementary Methods).

### Functional space and functional-diversity metrics

For each taxon and trait set we placed species in a functional space defined by their traits. The two shared traits were used directly; the higher-dimensional unique trait sets were reduced by principal components analysis to four axes, within the three-to-six dimensions at which trait-space quality and tractability are balanced (Maire et al., 2015; Mouillot et al., 2021; Villéger et al., 2008). Within this space we computed three complementary measures of the functional diversity captured by a set of species. Convex-hull functional richness is the volume of the minimum convex hull enclosing the species; because it is fixed by the species at the boundary of trait space, it saturates once those extremes are captured and gives no credit for interior species (Supplementary Fig. S11). Occupied-bin richness divides each axis into equal-width bins and counts the occupied cells of the resulting grid (Mouillot et al., 2013), so that a species filling a previously empty region of the interior adds to the total; we scaled the number of bins per axis with dimensionality so that both trait sets used a comparable total of about 256 bins (16 per axis for two traits, four per axis for four axes). Dendrogram functional diversity is the total branch length of a functional dendrogram, built by UPGMA clustering of Euclidean trait distances, that is spanned by the species; it is the functional analogue of Faith’s phylogenetic diversity (Petchey & Gaston, 2002, 2006) and, unlike convex-hull richness, credits interior as well as extreme species. Robustness of the dendrogram measure to the clustering method (average, complete, and Ward linkage) is reported in Supplementary Table S7.

### Functional and phylogenetic endemism

To ask where range-restricted, distinctive biology concentrates, we computed phylogenetic endemism (Rosauer et al., 2009) and its functional analogue (Skeels & Yaxley, 2023). Phylogenetic endemism assigns each branch a weight equal to its length divided by its geographic range, the number of grid cells containing at least one species descended from that branch, and sums these weights over the branches present in a cell, so that cells holding evolutionary history found nowhere else score highest. Functional endemism applies the identical calculation to the branches of a functional dendrogram (Skeels & Yaxley, 2023), highlighting cells that hold functionally distinct phenotypes with small ranges. Because the two differ only in the branch lengths supplied, computing endemism on the time-scaled phylogeny, the trait-scaled phylogeny, and the functional dendrogram provides a direct test of whether trait-scaled branch lengths better capture the endemism of function.

### Two objectives

Descriptions were scored in two ways, because which is preferable depends on what is being asked. The accumulation objective asks how much functional diversity a growing set captures, following Mazel et al. (Mazel et al., 2018): we ordered species, or grid cells, by greedily maximizing at each step the diversity added under the criterion being tested, or nothing (random order), and recorded the functional diversity captured as a function of the fraction selected. Surrogacy is (A_criterion minus A_random) divided by (A_direct minus A_random), where A is the area under the accumulation curve, so that one means the criterion captures functional diversity as efficiently as maximizing it directly and zero means it does no better than random. In simulation the curves are evaluated against the complete trait pool, the simulated feature diversity, including traits that were never measured; on real data they are evaluated against the traits in hand, which makes the measured-trait criterion the denominator of the comparison rather than a competitor. The ranking objective instead asks how well a criterion orders individual species by distinctiveness, and is scored as the correlation between the criterion’s nearest-neighbour distinctiveness and nearest-neighbour uniqueness in the complete trait space. Both objectives are scored against the same target, so they differ only in functional form. Surrogacy was computed for each criterion, each functional metric, and each of 100 replicate trees per taxon and trait set.

### Simulations

To establish when and why each description helps, we simulated data under known evolutionary processes. Each replicate began with a pure-birth phylogeny (200 tips) rescaled to a common root age. We generated among-branch heterogeneity in the rate of trait evolution with an uncorrelated lognormal relaxed clock, in which each branch’s rate is an independent draw from a lognormal distribution with mean one and a log-rate standard deviation, sigma, that sets how strongly rates vary; we summarize the realized heterogeneity of each tree as the length-weighted coefficient of variation of its among-branch rates, a standard, estimable quantity comparable across simulated and real phylogenies and the horizontal axis of Fig. 3. On the rate-scaled tree we evolved a pool of continuous traits under Brownian motion, treated a fraction of them as measured, built the trait-scaled tree and the blends from the measured subset using the same procedures applied to the empirical data, and scored each description against the complete trait pool, and in a held-out variant against the unmeasured traits only, both under the main model and across the among-trait rate correlations of Supplementary Fig. S2. To place real taxa on the same axis, we estimated the among-branch coefficient of variation in trait-evolution rate for the empirical bird and mammal phylogenies, with an uncertainty band from bootstrapping across the measured traits.

Two sampling designs were used over the same two axes (the coefficient of variation of evolutionary rates among branches and the fraction of trait space measured) for two purposes. Preference boundaries were inferred from a design that samples densely near those boundaries (1,800 simulated assemblages, each with a pool of 32 traits) and smooths each description’s surrogacy with a generalized additive model, which resolves the boundaries efficiently but makes the resulting distribution of scenarios an artefact of the design. Any statement of the form “description X is preferred in Y percent of scenarios” is therefore quoted from a separate design that samples the plane uniformly: because the realized coefficient of variation under this clock is the square root of exp(sigma squared) minus one, a target value drawn uniformly inverts exactly to sigma equal to the square root of log(1 plus CV squared), giving a design uniform in rate heterogeneity and in trait coverage. Under the uniform design the raw win share, a post-stratified estimate, and the share of the mapped plane agree; under the boundary-refining design they do not, which is why only the uniform design is quoted. The uniform design comprised 400 simulated assemblages with a pool of 32 traits for the three descriptions compared in Fig. 3, and 250 with a pool of 16 traits for the comparison that includes blends (Fig. 4).

We confirmed the results under alternative trait-evolution models (Ornstein-Uhlenbeck, early burst, two-rate, and an autocorrelated rate-as-a-trait Brownian model), alternative patterns of rate variation across traits, different numbers of simulated traits, alternative phylogeny-generating models, and different degrees of dimensionality reduction (Supplementary Figs. S1 to S5, Supplementary Table S9). Phylogenetic and functional diversity converged as more traits were measured, but for time-scaled trees only under near-clock evolution (Supplementary Fig. S9). Full parameters, and an area-level simulation with explicit species ranges, are given in Supplementary Methods.

### Trait-coverage experiment

To test on real data whether a rescaled phylogeny describes functional differences better than the traits used to rescale it, we enumerated every non-empty subset of each taxon’s trait set (127 subsets for the seven bird traits, 255 for the eight mammal traits). For each subset we rescaled the phylogeny using only those traits and computed fair-proportion evolutionary distinctiveness, and separately computed functional uniqueness from the visible traits alone and from a blend of the visible traits with the phylogeny. All were scored by their correlation with the same target, functional uniqueness computed on the complete trait set, and separately against uniqueness computed on the held-out traits only, which removes any contribution of the measured traits to the target. Analyses used species with complete trait records only (9,737 birds, 1,025 mammals), because imputing missing values uses the phylogeny and would leak it into the target. We repeated the sweep across replicate trees. Under a multivariate Brownian model with complete data the reconstructed ancestral means are independent across traits, so the trait-scaled branch lengths for any subset follow from a single joint reconstruction per tree by summing squared reconstructed changes over that subset; we confirmed this matches per-subset refitting, and scale_branches_multidimensional, to within 1e-12.

### Species-level conservation metrics

For each replicate tree we computed the evolutionary distinctiveness of every species on the time-scaled and the trait-scaled tree using the fair-proportion method (Isaac et al., 2007; ed.calc in caper, Orme et al., 2025), and converted the scores to ranks. We summarized how much species prioritization shifts between the two trees as the Pearson correlation of distinctiveness scores and of ranks. To test whether trait-scaling makes distinctiveness a better guide to functional value, we computed each species’ functional uniqueness, the trait distance to its nearest neighbour in functional space (funrar Grenié et al., 2017; Violle et al., 2017), and compared how well time-scaled and trait-scaled distinctiveness predict it with linear models. Each species’ distinctiveness and uniqueness were averaged across 20 replicate trees, and correlations and model fits were computed on those means.

### Protected-area coverage baseline

To describe how much diversity the existing reserve network already contains, we used protected-area polygons from the World Database on Protected Areas (UNEP-WCMC & IUCN, 2026), keeping those in IUCN management categories I to II, which denote strict protection (Zupan et al., 2014). We rasterized these polygons onto the same 100 km grid used for the species ranges and classified a cell as protected when at least 10 percent of its area overlapped a protected area (results were similar at a 1 percent threshold). Treating species that occur in at least one protected cell as currently protected, we computed the fraction of species richness, convex-hull and occupied-bin functional richness, and time- and trait-scaled phylogenetic diversity retained by that set. Because a coarse cell is counted as protected even when only part of it is, these fractions are upper bounds on actual protection; we use them as a descriptive baseline rather than as a measure of fine-scale reserve adequacy.

### Use of large language models

The authors conceived the study, developed the method and its software, designed the analyses, produced the initial figures, and wrote the manuscript. Claude (Anthropic) was used under the authors’ direction as a programming and editing assistant: to extend and debug the authors’ analysis code, to run analyses, to revise and extend the figures from the authors’ specifications, and to draft and edit passages of text, which the authors then revised. The authors checked all code, results and text, made every analytical and interpretive decision, and take full responsibility for the content of this article.

## Data Availability

All data analysed in this study are available from their original sources. Mammal phylogenies are from VertLife (Upham et al., 2019) and bird phylogenies from McTavish et al. (2025), assembled with the rtrees (Li, 2023) and clootl R packages (Miller et al., 2026). Trait data are from the Amniote life-history database (Myhrvold et al., 2015) and AVONET (Tobias et al., 2022). Species ranges are from the IUCN Red List of Threatened Species, version 2024-2 (mammals; IUCN, 2024), and from BirdLife International and Handbook of the Birds of the World, version 2024.2 (birds; BirdLife International & Handbook of the Birds of the World, 2024); both are available from the providers on request, under terms that do not permit us to redistribute them. Protected areas are from the World Database on Protected Areas, August 2026 release (www.protectedplanet.net). The comparison with Mazel et al. (Mazel et al., 2018) uses the data and code released with that study. The trait-scaled phylogenies, simulation outputs and the result tables underlying every figure are archived at Zenodo (https://doi.org/10.5281/zenodo.24981802). Species range maps are not redistributed, in keeping with their data licences; only grid-cell summaries derived from them are archived.

## Code Availability

All code used for the analyses and figures is available at https://github.com/MaitnerLab/functional_phylogenetic_rarity under the MIT licence; the version used in this study (v1.0) is archived at Zenodo (https://doi.org/10.5281/zenodo.24981315).

Branch rescaling is implemented in the R package traittree (https://CRAN.R-project.org/package=traittree; version 0.1.0 archived at https://doi.org/10.5281/zenodo.24693544). Analyses were run in R 4.4.1; the versions of all packages are recorded in the renv lockfile in the repository.

## Acknowledgements

We dedicate this paper to the memory of Peter Cullen, who taught us the value of transformation. We thank Michael J. Sanderson for discussions that led to the development of these methods. We thank Wilfried Thuiller for comments on a previous draft.

## Author Contributions

B.S.M. conceived the study and the methods, performed the research, analysed the data and drafted the manuscript. B.S.M., W.P. and B.J.E. refined the study design. B.S.M., W.P., P.R., C.R.-P., C.V., and B.J.E. edited the manuscript.

