## Supplementary Information for "Phylogenies capture functional diversity when branch lengths measure phenotypic change"




- **Supplementary Information 3**
  - Supplementary Methods 3
    - Software 3
    - Phylogenies and trait selection 3
    - Species without trait records 6
    - Functional-diversity metrics 7
    - Functional and phylogenetic endemism 8
    - Surrogacy analyses 8
    - Species-level metrics 10
    - Molecular-phylogeny benchmark 10
    - Global diversity and the latitudinal gradient 11
    - Simulations 11
    - Comparing the two routes to combining 13
    - Which tree belongs inside a blend, and why the answer depends on the weight 14
  - Supplementary Discussion 15
  - Supplementary Figures 16
    - Figure S1. The preferred-surrogate phase diagram is robust to the model of trait evolution. 17
    - Figure S2. The preferred-surrogate phase diagram is robust to how strongly evolutionary rates are correlated across traits. 19
    - Figure S3. The preferred-surrogate phase diagram is robust to the total number of traits. 21
    - Figure S4. The preferred-surrogate phase diagram is robust to the phylogeny-generating model. 23
    - Figure S5. The preferred-surrogate phase diagram is robust to dimensionality reduction of the functional space. 25
    - Figure S6. The preferred surrogate depends on phylogenetic resolution. 26
    - Figure S7. Correcting how phenotypic distance scales with time does not substitute

for using trait data. 27

Figure S8. Trait-scaling is the preferred tool for spatial (area-level) prioritization, just as for species-level prioritization. 28

Figure S9. Phylogenetic diversity converges on functional diversity as more traits are measured, but for time-scaled trees only under near-clock evolution. 29

Figure S10. With few traits in hand, a phylogeny rescaled by those traits describes functional distinctiveness better than the traits themselves. 30

Figure S11. Convex-hull functional richness saturates at the trait-space extremes. 31

Figure S12. Area-level functional-diversity accumulation curves. 32

Figure S13. Global maps of phylogenetic diversity (PD) and the richness-standardized index (PDI) under time-scaled and trait-scaled phylogenies. 32

Figure S14. The poleward shift in trait-scaled phylogenetic diversity is robust to which single trait rescales the tree. 33

Figure S15. Evolutionary distinctiveness reshuffles between the time- and trait-scaled trees. 34

Figure S16. Conservation prioritization using the shared (cross-taxon) trait set. 35

Figure S17. Area-level surrogacy for functional diversity across both trait sets, with a species-richness baseline. 36

Figure S18. Trait-scaling improves functional-diversity surrogacy for functional extent and distinctiveness, and a species-richness baseline exposes a confound for richness-like metrics. 37

Figure S19. Rescaling to trait evolution shifts phylogenetic diversity toward the temperate zones. 39

Figure S20. Point predictions versus posterior draws for species without trait records. 39

Figure S21. The two trees prioritize largely the same places, and most of those places are not the richest cells. 40

Figure S22. The advantage of trait-scaling extends to traits the tree was never given. 41

Figure S23. The advantage on unmeasured traits persists under weak correlation in evolutionary rates among traits. 42

Supplementary Tables 43

Table S1. Species-level surrogacy of phylogenetic diversity for functional diversity (convex-hull FRic). 43

Table S2. Area-level surrogacy for two functional-diversity metrics (convex-hull FRic and occupied-bin richness). 43

Table S3. Dendrogram functional-diversity surrogacy with a species-richness baseline. 44

Table S4. Functional-endemism surrogacy under two framings, with a species-richness baseline. 44

Table S5. Protected-area coverage baseline. 45

Table S6. Sensitivity of occupied-bin richness surrogacy to bin resolution. 46

Table S7. Robustness of dendrogram functional-diversity surrogacy to the clustering method. 46

Table S8. Incomplete-traits simulation: surrogacy against the true, complete trait space. 47

Table S9. Robustness across evolutionary models. 47

Table S10. Molecular-phylogeny benchmark (mammals). 48

Table S11. Latitudinal-gradient slopes for phylogenetic diversity and the richness-standardized index. 49

Table S12. Blending trait and phylogenetic distances compared with rescaling branch lengths, by trait coverage. 49

Table S13. The blend’s exponent barely matters, its weight does, and cross-validation recovers the weight well only when the target is the traits in hand. 50

Table S14. For selecting areas on real ranges, blending and rescaling are close, and both beat a dated tree. 52

Table S15. The 100 most evolutionarily distinct mammals and birds on the dated and the trait-scaled phylogeny. 52

Table S16. Surrogacy of maximum-phylogenetic-diversity sets for functional diversity on the data of Mazel et al. (2018), with dated and trait-scaled branch lengths. 58

Table S17. Prediction of held-out trait axes in the trait-coverage experiment. 58

Table S18. Sources and licences of the images in Figure 6. 59

Supplementary References 60


### Supplementary Information

#### Supplementary Methods

##### Software

All analyses were conducted in R version 4.4.1 (R Core Team, 2026). For data processing, we used the R packages tidyverse version 2.0.0 (Wickham et al., 2019), arrow version 23.0.1.2 (Richardson et al., 2026), and readxl version 1.4.5 (Wickham & Bryan, 2025); for phylogenetic and comparative analyses, ape version 5.8.1 (Paradis & Schliep, 2019), phytools version 2.5.2 (Revell, 2024), phangorn version 2.12.1 (Schliep, 2011), rtrees version 1.0.3 (Li, 2023), clootl version 0.1.4 (Miller et al., 2025), caper version 1.0.4 (Orme et al., 2025), Rphylopars version 0.3.11 (Goolsby et al., 2026), mvMORPH version 1.2.1 (Clavel et al., 2015), PhyloMeasures version 2.1 (Tsirogiannis & Sandel, 2017), and traittree development version 0.0.0.9000 at commit 27bb9bb, the precursor of release 0.1.0 on CRAN (B. Maitner, 2026); for functional-diversity analyses, FD version 1.0.12.5 (Laliberté & Legendre, 2010), fundiversity version 1.1.1 (Grenié & Gruson, 2023), funrar version 1.5.0 (Grenié et al., 2017), geometry version 0.5.2 (Habel et al., 2025), cluster version 2.1.8.2 (Maechler et al., 2026), and FNN version 1.1.4.1 (Beygelzimer et al., 2024); for spatial analyses, sf version 1.1.3 (Pebesma & Bivand, 2023), terra version 1.9.50 (Hijmans et al., 2026), rnaturalearth version 1.2.0

(Massicotte & South, 2026), and tidyterra version 1.1.0 (Hernangómez, 2023); for statistical modelling, mgcv version 1.9.4 (Wood, 2011) and Matrix version 1.7.5 (Bates et al., 2026); for parallelization, foreach version 1.5.2 (Microsoft & Weston, 2022) and doParallel version 1.0.17 (Microsoft Corporation & Weston, 2022); and for visualization, ggplot2 version 4.0.3 (Wickham, 2016), ggpubr version 0.6.3 (Kassambara, 2026), ggforce version 0.5.0 (Pedersen, 2025), ggrepel version 0.9.8 (Slowikowski, 2026), ggbump version 0.1.99999 (Sjoberg, 2026), patchwork version 1.3.2 (Pedersen, 2025), scales version 1.4.0 (Wickham et al., 2025), colorspace version 2.1.2 (Zeileis et al., 2020), eulerr version 7.1.0 (Larsson & Gustafsson, 2018), and magick version 2.9.1 (Ooms, 2026). Packages were installed with devtools version 2.5.1 (Wickham, Hester, et al., 2026), package versions were recorded with renv version 1.2.4 (Ushey & Wickham, 2026), and package citations were compiled with citeR (B. S. Maitner, 2026). The photograph metadata for Figure 6 were retrieved with jsonlite version 2.0.0 (Ooms, 2014), and the traittree source used for the posterior draws was loaded with pkgload version 1.5.2 (Wickham, Chang, et al., 2026). The trait-scaled phylogenies were fitted on Windows. The analyses downstream of them were run on Linux in the rocker/geospatial 4.4.1 container image, in which several packages, including arrow, Matrix, mgcv, sf, and terra, were at newer versions than those listed here (recorded in cloud_package_versions.csv in the code repository), and the posterior draws for birds used traittree release 0.1.0.

#### Phylogenies and trait selection

**Trait selection.** From the Amniote database (Myhrvold et al., 2015) we retained continuous traits recorded for at least 25 percent of species and reduced pairs correlated at $|r| > 0.8$ to the better-covered trait (for example, maximum longevity was dropped in favour of longevity, and birth weight in favour of adult body mass). The shared cross-taxon set consisted of adult body mass and litter or clutch size, the only two continuous traits recorded for at least 40 percent of species in both birds and mammals. The mammal-specific set consisted of adult body mass, adult snout-vent length, female maturity age, gestation duration, litter or clutch size, litters per year, longevity, and weaning duration. Bird-specific morphological traits were taken from AVONET (Tobias et al., 2022) with species names reconciled to the clootl taxonomy (where several AVONET taxa mapped to one tip, 362 species, their trait values were combined as geometric means, so each species enters the model as a single record), and traits recorded for under 40 percent of species or correlated with a retained trait at $|r| > 0.8$ (for example, beak width, at 0.90 with beak depth) were removed, leaving beak length, beak depth, hand-wing index, tarsus length, wing length, tail length, and body mass, which are 97 percent complete across the species analysed. All traits were log-transformed before analysis, because body size and life-history traits vary over orders of magnitude and are strongly right-skewed on their original scales, whereas the Brownian model fitted here assumes approximately Gaussian change and would otherwise be dominated by the largest and longest-lived species. All traits were then standardized to zero mean and unit variance so that each contributes on a common scale to the Euclidean distances that become branch lengths.

**Range processing.** Range polygons were obtained from the IUCN Red List spatial data (mammals) and from BirdLife International (birds) and filtered on their attribute codes. We kept polygons coded as extant (presence code 1); as native, reintroduced, introduced, of uncertain origin, or assisted colonisation (origin codes 1, 2, 3, 5 and 6; vagrant polygons, code 4, were removed); and as resident, breeding or non-breeding range (seasonal codes 1 to 3; passage and seasonally uncertain polygons were removed). The criterion for both classes was whether a species feeds on land or only breeds and rests there. Mammals were first restricted to species that the IUCN flags as occurring in terrestrial systems, which removes the cetaceans and sirenians; we then removed the pinnipeds (Otariidae, Phocidae and Odobenidae) and the sea otter (*Enhydra lutris*), which carry the terrestrial flag only because they haul out on land and feed entirely at sea. The polar bear (*Ursus maritimus*), which hunts on sea ice but also takes terrestrial prey, scavenges and dens on land, and the marine otter (*Lontra felina*), which forages along rocky intertidal shores and dens on land, were retained under the same criterion. About 130 marine mammal species were excluded in this way (133 of the 5,911 species in the VertLife phylogeny belong to these groups). BirdLife ranges carry no equivalent flag, so seabirds were removed taxonomically: the orders Sphenisciformes, Procellariiformes and Phaethontiformes, the families Sulidae, Fregatidae, Phalacrocoracidae, Pelecanidae, Laridae, Stercorariidae and Alcidae, and the phalaropes (tribe Phalaropodini), about 350 species in the BirdLife taxonomy. These groups feed at sea and come ashore only to breed or roost; they were excluded because their ranges are oceanic, so a terrestrial grid describes neither where they occur nor what protecting a cell would secure for them, and because their conservation operates through marine instruments. Because these groups are excluded only from the range data, the complete McTavish phylogeny would otherwise have carried them, and 604 further tips without a polygon, into the species-level bird analyses, whereas the mammal phylogeny, built only for mapped species, carries none; we therefore pruned the bird phylogenies, the trait-scaled trees and the imputed trait tables to the 10,048 mapped species before every species-level analysis (04c_prune_birds_to_mapped.R). The trait-scaled branch lengths were not refitted: pruning with `ape::keep.tip` retains each surviving edge's inferred phenotypic change and sums the two edges that meet at a collapsed node, so a species whose sister taxon was removed inherits their shared stem (the Inaccessible Island rail, *Atlantisia rogersi*, whose extinct sister *A. podarces* has no range, gains terminal length in this way and ranks first on the trait-scaled tree), and the Rphylopars fit itself used the seabird trait records. Seabirds are not outliers in the bird trait space (they supply 17 percent of the convex-hull vertices from 3 percent of species, but removing them shrinks the hull by under 4 percent, and only the five pelicans, in beak length, exceed the range of the other birds on any trait), so their presence or absence changes the bird results only marginally. Marine mammals, by contrast, would dominate the standardized trait axes (cetaceans sit a median 2.9 standard deviations above the terrestrial mean in log body mass, and 18 percent exceed the heaviest terrestrial mammal), so their exclusion is also what makes the mammal functional space meaningful. Polygons were projected to the cylindrical equal-area coordinate system of a global 100 km template raster, clipped to land (GADM land polygons buffered by 1 km), and rasterized with terra (Hijmans et al., 2026) with `touches = TRUE`, so that a cell was scored as occupied if any part of the polygon intersected it; each species' occupied cells were stored in sparse format. We used a single grain of 100 km, the resolution at which expert range maps become reliable records of occurrence, whereas at finer grains they overestimate occupancy (Hurlbert & Jetz, 2007). Of the 5,725 mammal species with ranges, all are in the mammal phylogeny; of the 10,050 bird species with ranges, 10,048 are in the bird phylogeny, whose remaining 969 tips are excluded seabirds (365) and taxa, mostly recent splits, with no BirdLife polygon under the 2023 taxonomy.

**Longevity corrections.** The Amniote traits dataset records longevity of under one year for 108 mammal species (the same values appear in its maximum-longevity field), 105 of them as exact whole months. No mammal has a maximum longevity much below one year, and sub-annual values are impossible for the bats, carnivores, macropods, lagomorphs, and gymnures among these species, so we treated the affected records as data-entry errors, most likely sub-annual ages such as weaning age misfiled as longevity. Because longevity is log-transformed before reconstruction, a one-month value becomes an outlier of roughly four standard deviations that dominates the trait-scaled distinctiveness of that species. We corrected the records in three steps. First, where an independent database held a value we used it: AnAge, build 15 (Tacutu et al., 2018) for four species and PanTHERIA (Jones et al., 2009) for two. For one of these six, *Eligmodontia typus*, PanTHERIA confirmed the Amniote value of 0.80 y, which was retained; the other five were replaced (*Vespadelus darlingtoni* 8.0 y, *V. pumilus* 5.0 y, *V. vulturnus* 9.1 y and *Ellobius talpinus* 6.4 y from AnAge; *Microtus oregoni* 1.25 y from PanTHERIA). Second, for the remaining species we treated the value as an error and set it to missing, to be imputed by the same phylogenetic model used for all other missing traits, if it was below six months, which is impossible for any mammal, or if the species was not a small (under 100 g) rodent or shrew, the only groups in which maximum longevities of six to twelve months are documented; this affected 73 species. Third, the 29 remaining values, all small rodents and shrews with longevities of six to twelve months and no independent record, were retained as plausible. The same misfiling also produces values above one year (for example, a 4.6 kg porcupine, *Hystrix crassispinis*, at 17 months, and Lichtenstein's hartebeest, *Alcelaphus lichtensteinii*, at 2.9 years), but values of one to five years are usually correct (the median ratio of AnAge or PanTHERIA to Amniote is 1.0 in every band of longevity, and among species over 1 kg with an independent value every value below five years is genuine), so neither a higher cutoff nor a body-mass criterion separates the errors. We therefore screened every value of one year or more against the species' relatives: a value was flagged if it was more than threefold below the shortest independent maximum longevity recorded for any congener (or any confamilial, where the genus had no independent record), unless the species' own independent value was within 1.5-fold of it. Applied to the 1,280 mammals with an independent value, this rule produced no false positives and caught four of the five known discrepancies of threefold or more. It flagged 99 species (median value 2.1 years; 32 heavier than 1 kg); four were replaced by their AnAge value and 95 were set to missing and imputed as part of the workflow. For species with plausible values, the Amniote traits dataset agreed closely with AnAge (log-log Pearson $r = 0.96$, $n = 981$) and with PanTHERIA ($r = 0.96$, $n = 1,009$), supporting these databases as correction sources. Every decision is recorded in an audit log distributed with the code (tables/longevity_corrections_log.csv; R/correct_longevity.R).

#### Species without trait records

**Point predictions and posterior draws.** The rescaling used throughout takes point predictions: Rphylopars returns the conditional mean (best linear unbiased prediction) of every internal node and every missing tip value, and each branch length is the phenotypic distance between the point predictions at its two ends. Under Brownian motion the expected change along a branch is zero, so a species with no record in any trait is predicted to sit exactly at its parent node and receives a terminal branch of zero length; species with some traits measured are shifted away from the parent by their measured traits and by the estimated covariance, and only fully unmeasured species collapse onto it. In the taxon-specific trait sets this affects 27 percent of mammal species and 3 percent of bird species (311 of 10,048; Supplementary Fig. S20a). The same framework offers an alternative, implemented in `traittree` as `scale_branches_multidimensional_with_variation`: fit the model once, then draw joint samples of all node and missing-tip values from their posterior by conditioning by kriging (an unconditional Brownian realization over the tree, reconstructed from its own simulated observations, with the residual added to the posterior mean of the real data, which respects the correlations among nodes and among traits), rescale the tree on each draw, and average any downstream quantity over draws. Under draws an unmeasured species' terminal branch is its expected phenotypic change for its duration, which tracks the square root of elapsed time (correlation with time 0.93 in mammals and 0.95 in birds), and unmeasured species regain terminal branches as long as measured ones.

**Comparison.** We rescaled the first replicate tree of each class both ways, with 20 posterior draws, and compared branch lengths, evolutionary distinctiveness (fair proportion), and the relationship between distinctiveness and functional uniqueness (tables/posterior_draw_sensitivity_*.csv; 32_posterior_draw_sensitivity.R). The point-prediction tree reproduces the tree used in the main analyses exactly for mammals; for birds it was fitted here on the phylogeny of the 10,048 mapped species, whereas the main analyses fitted the complete phylogeny and then pruned it, so the two differ slightly (branch-length correlation 0.998), and all comparisons use the tree fitted here. Averaging over draws lengthens every branch, not only the unmeasured ones, because the mean of a distance exceeds the distance of the means whenever the endpoints are uncertain: total tree length rose 3.3-fold in mammals and 2.5-fold in birds, and the terminal branches of measured species 2.7- and 2.1-fold, with the largest gains on the least certain branches. This changes what the tree measures. Distinctiveness under draws correlated only moderately with distinctiveness under point predictions ($r = 0.41$ in mammals, 0.54 in birds; 29 and 35 of the top 100 species shared) and more strongly with distinctiveness on the dated tree (0.78 and 0.65, against 0.33 and 0.45 for point predictions), because where data are sparse the expected change is set by elapsed time. Its value as a guide to function fell accordingly: the correlation between distinctiveness and functional uniqueness was 0.73 under point predictions, 0.40 under draws, and 0.35 on the dated tree in mammals, and 0.63, 0.40, and 0.36 in birds, and the fall holds among measured species alone (0.71 against 0.45 in mammals; 0.60 against 0.46 in birds). Under draws 23 mammal and 11 bird species with no trait record entered the top 100, compared with 19 and none on the dated tree.

**Why we use point predictions.** The two treatments answer different questions. Point predictions measure the phenotypic change the data support, and credit a species with none it cannot demonstrate; that is the property that lets the trait-scaled tree pick out lineages whose phenotypes are known to have changed, and it is why it predicts functional uniqueness so much better. Posterior draws measure expected change, and convert uncertainty into branch length, so that a poorly measured clade regains the weight it would have on a dated tree and the tree drifts back toward time. For prioritization this is a real trade-off rather than an error in either direction: point predictions cannot recommend an unmeasured species for its own distinctiveness, whereas draws recommend it for what the model expects. The cost of unmeasured species to point predictions is what the trait-coverage axis of the main simulations quantifies, since there the true traits are known and rescaling remains preferred across most of the coverage range; where a study's aim is to protect unmeasured species for their expected divergence, the posterior-draw variant is available in the same package.

#### Functional-diversity metrics

**Convex-hull saturation.** Convex-hull functional richness is determined solely by the species forming the vertices of the hull, so it can be captured in full by a few extreme species while the interior of trait space is left unprotected. As an illustration, in a two-dimensional trait space the four corner species define a hull enclosing the entire occupied area (100 percent of convex-hull richness), yet a measure of whether each species has a functionally similar protected counterpart is satisfied for only about 7 percent of species (Supplementary Fig. S11). This vertex saturation motivates the density-aware metrics (occupied-bin richness and dendrogram functional diversity) reported alongside convex-hull richness.

**Occupied-bin richness: number of bins.** Occupied-bin richness depends on the number of bins per axis, which sets the resolution at which trait space is partitioned; too few bins saturate immediately, while very many bins approach a simple species count. We therefore scaled the bins per axis so that trait sets of differing dimensionality used a comparable total of about 256 bins. A sensitivity analysis on the two-trait data varied the resolution from 4 to 24 bins per axis (16 to 576 bins total): the metric was uninformative at the coarsest resolution, and trait-scaling was the better surrogate at 8, 12, and 16 bins per axis, the last being the resolution of the main analyses. At 24 bins per axis the time-scaled ordering scored higher in the single replicate analysed: the trait-scaled ordering captured more bins up to 1 percent of the area but then left one of 326 occupied bins unrepresented until more than a quarter of the area had been selected, and the index, which integrates over half the area, is dominated by that bin (Supplementary Table S6).

**Dimensionality of the functional space.** We computed convex-hull richness on principal-components axes of the trait data, retaining four axes for the higher-dimensional unique trait sets, consistent with evidence that three to five dimensions capture functional-space structure well (Maire et al., 2015) and with the practice of Mazel et al. (2018). Dimensionality reduction is needed for tractable hull computation at these species numbers, and is distinct from fitting evolutionary models to principal-components axes, which can mislead inferences about trait evolution (Uyeda et al., 2015): the branch-length rescaling itself is performed on the raw traits, not on principal components.

**Dendrogram functional diversity: clustering method.** Dendrogram functional diversity requires a method to build the trait dendrogram; we used UPGMA (average linkage) throughout (Sokal & Michener, 1958), following the dendrogram formulation of functional diversity (Petchey & Gaston, 2002, 2006), implemented with hclust in R and converted to a tree with ape (Paradis & Schliep, 2019). Repeating the area-level dendrogram-diversity surrogacy under complete and Ward linkage gave the same qualitative result, with the time-scaled and species-richness orderings capturing dendrogram diversity better than the trait-scaled ordering (the richness confound described in the main text), confirming that this outcome does not depend on the clustering algorithm (Supplementary Table S7).

#### Functional and phylogenetic endemism

For a tree or dendrogram aligned to the species present in the region, we identified the tips descended from each branch and defined that branch’s range as the number of grid cells containing at least one of those tips. Branch weights, each branch's length divided by its range, were summed over the branches present in a cell to give the cell's endemism, which is phylogenetic endemism in the sense of Rosauer et al. (2009). Applying this procedure to the time-scaled phylogeny, the trait-scaled phylogeny, and the UPGMA functional dendrogram (Supplementary Methods, functional-metric details) yields phylogenetic, trait-scaled, and functional endemism respectively (Rosauer et al., 2009; Skeels & Yaxley, 2023). Two complementary notions of the endemism captured by a set of protected cells are used in the surrogacy analyses (Methods, Surrogacy analyses): the summed per-cell endemism of the selected cells, a hotspot criterion, and the endemism-weighted branch length represented at least once anywhere in the selection, a complementarity criterion (Margules & Pressey, 2000).

#### Surrogacy analyses

**Surrogacy computation details.** Marginal phylogenetic diversity, and marginal weighted branch coverage for dendrogram functional diversity and endemism, are submodular functions and were maximized with a lazy greedy algorithm (Minoux, 1978), which caches and refreshes marginal gains, giving results identical to exhaustive re-scoring at each step but far faster. The convex-hull-richness ceiling was computed with a marginal-volume greedy algorithm restricted to the species that form vertices of the global hull, since only those can change the hull volume. The occupied-bin ceiling used a max-coverage greedy algorithm over occupied bins. The species-richness ordering is the greedy algorithm that maximizes the number of species represented, implemented as maximum phylogenetic diversity on a star tree with unit branch lengths. At the species level, the maximum-functional-diversity ceiling was taken as the upper envelope of greedy functional-diversity selections over a tuned penalty parameter that trades off adding extreme versus central species, so that the achievable maximum is not underestimated. Areas under the accumulation curves were obtained by trapezoidal integration; area-level curves were evaluated at fractions of area of 0.0002, 0.0005, 0.001, 0.002, 0.005, 0.01, 0.02, 0.05, 0.1, 0.25, and 0.5, and species-level curves at evenly spaced fractions of species up to complete sampling. All analyses used 100 replicate trees per taxon and trait set; we report mean surrogacy and the percentage of replicates in which trait-scaled prioritization exceeded time-scaled prioritization and, at the area level, the species-richness baseline.

**Replication on the data of Mazel et al. (2018).** To test whether rescaling helps when only a few trait axes are available, we repeated the mammal and bird analyses of Mazel et al. (2018) with their released code (github.com/FloMazel/FD_PD_Max), their species and phylogenies, and their traits, changing only the branch lengths of the tree used to select species. Traits were the four EltonTraits variables they used (Wilman et al., 2014): diet (percentage use of ten categories), log body mass, activity period, and foraging stratum. Phylogenies were the first five of the 1,000 trees of Faurby and Svenning (2015) for mammals (5,039 species with trait records) and of the Hackett-backbone trees of Jetz et al. (2012) for birds (9,993 species). As in their study, functional space was built from Gower distances on the four traits, summarized by principal coordinates analysis, and functional diversity was the convex-hull volume of the selected species. Mazel et al. retained the axes needed to explain 70 percent of the variance; this gave four axes for mammals, which we used, but eight for birds, for which hull volumes of thousands of species are computationally prohibitive, so for birds we retained six axes (64 percent of the variance); Mazel et al. reported that a higher threshold did not change their conclusions. For each tree we selected sets of 10 to 100 percent of the species in steps of 10 percent, three maximum-phylogenetic-diversity sets per tree with their greedy algorithm (a reimplementation with an incremental running minimum that returns identical sets under the same random seed, verified on test trees), 1,000 random sets per fraction, and a functional-diversity ceiling from their penalized greedy maximization of hull volume over a grid of penalty parameters. Surrogacy was their integral index, the area under the curve of (FD of the maximum-diversity set minus mean FD of random sets) divided by (ceiling minus random), over the ten fractions, and unreliability was the share of random sets with more functional diversity than the maximum-diversity set, averaged over fractions. The dated tree gives their analysis; the rescaled trees replace its branch lengths with inferred phenotypic change on the continuous EltonTraits axes only, with one redundant category dropped from each set of percentages: body mass alone; body mass with the diet percentages; and, for birds, body mass with diet and foraging-stratum percentages, the latter being categorical in mammals. Convex hulls of the largest bird sets occasionally fail qhull's precision checks; these were recomputed with joggled input (qhull's "QJ" option, which adds a negligible random perturbation to the input coordinates), which affected 3,669 of about 12,000 hull computations. Results are in Supplementary Table S16 and the script is 31_mazel_replication.R.

**Protected-area processing.** The global World Database on Protected Areas was obtained from Protected Planet (August 2026 release) and filtered to polygons with IUCN category Ia, Ib, or II. Polygons were rasterized to the 100 km equal-area template with fractional cell coverage, and cells meeting the coverage threshold were retained as protected. Coverage of each diversity metric was computed as the metric value for the protected species divided by its value for all species: for the functional metrics, the convex-hull volume or occupied-bin count of the protected species relative to all species; for phylogenetic diversity, the branch length of the subtree spanning the protected species relative to the whole tree; averaged over replicate trait reconstructions and trees. At 100 km resolution the IUCN category I to II network contained approximately 86 percent of mammal and 90 percent of bird species, 90 to 100 percent of their functional diversity, and 93 to 96 percent of their time- and trait-scaled phylogenetic diversity (Supplementary Table S5).

#### Species-level metrics

Evolutionary distinctiveness used the fair-proportion allocation of branch length among descendants (Isaac et al., 2007). Functional uniqueness was the regional nearest-neighbour distance in the standardized trait space. For each of the 100 replicate trees we recomputed distinctiveness, its rank, and the linear models relating time- and trait-scaled distinctiveness to functional uniqueness, and we report means and among-replicate variation. The species-level comparisons that do not involve ranges (Fig. 7, Table 1, Supplementary Table S15, Supplementary Fig. S15) use every species on the full imputed phylogeny rather than the subset with range data, with distinctiveness and uniqueness averaged over 20 replicate trees and imputations. Because functional uniqueness is computed from the traits and does not depend on the tree, the difference between the two trees in how well their distinctiveness predicts it reflects the branch lengths alone.

#### Molecular-phylogeny benchmark

Because branch lengths are sometimes expressed in units of molecular divergence rather than time, we asked whether a molecular phylogeny already captures functional differences better than a time-scaled one, and how both compare with trait-scaling. Using the DNA-only mammal phylogeny of Upham *et al.* (2019), whose branch lengths reflect molecular divergence rather than time and which derives from the same study as the node-dated completed trees underlying our time-scaled analyses, we restricted the comparison to the species shared with our time-scaled trees and used only observed, non-imputed trait values, so that any advantage of trait-scaling could not arise from imputation. On each of the time-scaled, molecular, and trait-scaled (shared and unique) trees we computed evolutionary distinctiveness by fair proportion (ed.calc in caper; Orme et al., 2018) and correlated it with species’ functional uniqueness. Trait-scaled distinctiveness predicted functional uniqueness far better than either time-scaled or molecular distinctiveness, which were similar to each other: functional-uniqueness correlations were about 0.35 for trait-scaled, 0.13 for time-scaled, and 0.12 for molecular on the two shared traits, and about 0.73, 0.39, and 0.33 respectively on the unique trait set. The same ranking held when the analysis was restricted to species with complete trait records, and correlations for all branch-length types rose as more traits were included. Molecular divergence is therefore no better a surrogate for functional difference than time, and the advantage of trait-scaling does not stem from trait imputation (Supplementary Table S10).

#### Global diversity and the latitudinal gradient

**Diversity mapping.** For each 100 km grid cell we calculated phylogenetic diversity, the total branch length spanning the species present (Faith, 1992), and a phylogenetic diversity index (PDI) that standardizes this for species richness (Tsirogiannis & Sandel, 2016), on both the time-scaled and the trait-scaled tree, using pd.query in PhyloMeasures. Phylogenetic-diversity rasters were standardized to zero mean and unit variance for comparison; PDI is already richness-standardized. We mapped the difference between trait- and time-scaled values, and, to ask how branch-length choice reshapes the latitudinal diversity gradient, fit linear models of each metric against distance from the equator, separately for birds and mammals, summarizing the slopes and their variation across the 100 replicate trees. As a sensitivity analysis we repeated the rescaling using each trait individually (Supplementary Fig. S14).

**Latitudinal-gradient details.** Distance from the equator was measured as absolute latitude, expressed in units of 1000 km. Linear models of phylogenetic diversity and of the phylogenetic diversity index against distance from the equator were fit separately for each taxon and each of the 100 replicate trees, and we report mean slopes with their among-replicate ranges. To assess sensitivity to the traits chosen, phylogenies were also rescaled by each trait individually and the gradients recomputed (Supplementary Fig. S14).

#### Simulations

**Simulation design.** To establish when and why trait-scaling helps, we simulated data under known evolutionary processes. Throughout, rate heterogeneity refers to variation among branches in the rate of phenotypic (trait) evolution, that is, how fast traits diverge along different lineages, and not to variation in lineage diversification (speciation and extinction) rates; this trait-evolution rate variation is exactly what trait-scaling captures and what time-scaled branch lengths ignore. Each replicate began with a pure-birth phylogeny (200 tips) rescaled to a common root age. Among-branch heterogeneity in the rate of trait evolution was generated by an uncorrelated lognormal relaxed clock: each branch received an independent trait-evolution rate multiplier drawn from a lognormal distribution with mean one and log-rate standard deviation sigma, and its length was multiplied by that rate to give a rate-scaled tree on which a unit-rate Brownian process produces the branch-specific amounts of trait change. Sigma controls the degree of rate variation, with sigma of zero recovering a strict clock (trait evolution proportional to time); we summarize the realized heterogeneity of each tree as the length-weighted coefficient of variation of its among-branch trait-evolution rates, a standard, estimable quantity comparable across simulated and real phylogenies and the horizontal axis of Fig. 3. On this rate-scaled tree we evolved a pool of continuous traits under Brownian motion, treated a fraction of them as measured, and built the trait-scaled tree from the measured subset using the same multivariate reconstruction applied to the empirical data. For each simulated community we compared three tools: greedy selection by phylogenetic diversity on the time-scaled tree, by phylogenetic diversity on the trait-scaled tree, or by the measured functional metric directly. Each tool’s performance was the area under the functional-accumulation curve scored against the complete trait pool, including the traits that were never measured, so that success is judged against the full functional space rather than the measured slice. We sampled the plane of trait-evolution rate heterogeneity and sampling completeness broadly, with additional sampling concentrated along the boundaries between tools and an extension to high rate heterogeneity, and inferred the preferred tool by smoothing each tool’s surrogacy with a generalized additive model and taking the best performer; boundaries are the curves where the leading two tools are equal. To place real taxa on the same axis, we estimated the among-branch coefficient of variation in trait-evolution rate for the empirical bird and mammal phylogenies from their trait-scaled and time-scaled branch lengths, with an uncertainty band from bootstrapping across the measured traits.

**Robustness to the evolutionary model.** To test whether these results depend on the assumed trait process, we repeated the analysis with traits evolved under an Ornstein-Uhlenbeck process (attraction to an optimum, alpha set to roughly two phylogenetic half-lives over the tree), an early burst (rate declining about tenfold from root to tips), and a two-rate model (one randomly chosen clade of about a third of the tips evolving four times faster), each layered on the same lognormal rate backbone so the rate-heterogeneity axis stays comparable, and, as a further alternative, an autocorrelated rate-as-a-trait Brownian model in which per-branch rates are the square of a Brownian process on the tree. Across all five models the preferred-tool pattern was unchanged (Supplementary Fig. S1), and it was likewise unchanged under alternative patterns of rate variation across traits (Supplementary Fig. S2), different numbers of simulated traits (Supplementary Fig. S3), and alternative phylogeny-generating models (a birth-death process, a high-turnover birth-death process, and a coalescent; Supplementary Fig. S4), and to the number of principal-component axes retained for the functional metrics, including no reduction at all (Supplementary Fig. S5).

**Held-out validation.** Because the complete trait pool includes the traits used to rescale the tree, we repeated the species-level simulation with every tool scored against the unmeasured traits only (the pool minus the measured subset), so that neither the trait-scaled tree nor the direct functional metric can score by recovering its inputs. All other steps were unchanged, including reduction of the target to four principal-component axes when more than four traits were held out. Coverage was capped at 30 of 32 traits so that at least two traits remained to hold out. We ran this variant under the main model with a uniform sample of the plane (400 simulated communities; Supplementary Fig. S22), and across the among-trait rate correlations of Supplementary Fig. S2 with the sampling design of that figure (500 simulated communities per correlation; Supplementary Fig. S23). The empirical counterpart, in which each subset of the trait-coverage experiment is scored against functional uniqueness on the held-out traits, is given in Supplementary Table S17, and the three analyses are summarized in Supplementary Discussion 2.

**Spatial (area-level) simulation.** The simulations above treat each species as its own unit; to confirm that the same conclusions hold when prioritization operates over space, and to test them where the empirical area analysis cannot (against traits that were never measured), we repeated the design at the level of geographic areas. Using the same trait generation (traits evolved on the lognormal rate-scaled tree, a fraction treated as measured, and the trait-scaled tree rebuilt from that subset), we placed each species on a gridded landscape following Rangel, Diniz-Filho and Colwell (2007): a species’ range position was treated as a phylogenetically evolving trait, its centroid given by two coordinates evolving under Brownian motion on the tree so that closely related species occupy nearby regions, and each species received a contiguous range of heavy-tailed size grown around that centroid. Four tools then selected grid cells: greedy phylogenetic diversity on the time-scaled tree, greedy phylogenetic diversity on the trait-scaled tree, greedy selection on the measured functional metric directly, and a strict species-richness selection (greedy maximization of the number of species represented). As in the species-level simulation, each tool was scored by the area under its functional-accumulation curve evaluated against the complete trait pool, including unmeasured traits, and we mapped the preferred tool across rate heterogeneity and sampling completeness (Supplementary Fig. S8). The spatial result mirrors the species-level one: trait-scaled phylogenetic diversity is the preferred tool across the broad regime of incomplete sampling with appreciable rate variation, the measured functional metric directly is preferred only when nearly all traits are measured, and time-scaled phylogenetic diversity is preferred only in the corner of near-constant rates with sparse sampling. Strict species richness never becomes the preferred tool anywhere on the mapped plane, although it is the top performer in about a sixth of individual simulated landscapes, concentrated where rates are near-constant and few traits are measured, and by small margins; the apparent species-richness advantage on dendrogram functional diversity in the empirical analysis therefore reflects our ability to score only against measured traits there, rather than a genuine superiority of richness.

**Phylogenetic versus functional diversity as more traits are measured.** Following Tucker *et al.* (2018), we also asked how the correlation between phylogenetic and functional diversity across communities changes as the number of traits grows. For time-scaled trees this correlation strengthens with the number of traits only under near-clock evolution and saturates well below one as rate heterogeneity increases, whereas for trait-scaled trees it stays high throughout: the classic expectation that phylogeny approximates functional diversity given enough traits holds for time-scaled branch lengths only when rates are near-constant (Supplementary Fig. S9).

#### Comparing the two routes to combining

Blended distances follow the functional-phylogenetic distance of Cadotte et al. (2013), $(a P^p + (1 - a) F^p)^{(1/p)}$, where $P$ is the phylogenetic distance between two species and $F$ is the distance between them in trait space, each matrix scaled to unit maximum first so that $a$ weights the two sources rather than their units. Because a blended distance matrix is not a tree, and several criteria we evaluate require one, blends were converted to trees by UPGMA wherever a tree was needed, so that every criterion could be applied to every description. We report blends at fixed weights and at a weight chosen by cross-validation within the measured traits, holding out each trait in turn and selecting the weight that best reproduces its distance structure from the remaining traits and the phylogeny. The weight was searched over values from 0 to 1 in steps of 0.125, so 0.125 is the finest distinction the procedure can draw. Analyses in the main text use $p = 1$; $p = 2$, the convention (Cadotte et al., 2013), is reported in Supplementary Table S13 and makes the blend slightly weaker.

We estimate the mixing weight but not the exponent, having checked whether the exponent should be estimated too. Scoring a two-dimensional grid over both showed that performance varies little across exponents (a range of 0.04 in correlation with the target, against 0.17 separating the two routes), that the best exponent is usually below the conventional value of 2, and that cross-validation recovers the best exponent in under a tenth of trait subsets, systematically choosing values that are too small. Estimating the exponent as well as the weight therefore gained 0.009 on average while relying on an unreliable estimator, and p-norms with exponents below one are not true norms, so the resulting dissimilarity would no longer satisfy the triangle inequality. We therefore fix the exponent at one and estimate only the weight, reporting the conventional value of two in Supplementary Table S13.

#### Which tree belongs inside a blend, and why the answer depends on the weight

A blend needs a phylogenetic component, and the natural question is whether substituting the trait-scaled tree for the dated tree improves it. The answer turns almost entirely on how the mixing weight is set, which is why we report it here rather than in the main text.

Scored at a single fixed weight of 0.25 for both, the trait-scaled component appears clearly better, in 87 and 88 percent of scenarios under the accumulation and ranking objectives in the main sweep, and 89 and 88 percent across the five trait-evolution models. That comparison is confounded, because the two components do not prefer the same weight, so a common fixed value flatters whichever it happens to suit. Tuning each blend separately by cross-validation within the measured traits, the rule a practitioner can actually apply, most of the difference disappears: the trait-scaled component is better in 53 and 54 percent of scenarios in the main sweep, and 60 and 61 percent across the five models. For selecting areas over simulated ranges the two components are likewise indistinguishable, the trait-scaled one ahead in 55 percent of landscapes.

Real data point the other way. Across all 765 trait subsets of the eight mammal traits, with each component given its own best weight on the same grid, the trait-scaled component was better in 16.6 percent of subsets (mean correlation with functional uniqueness 0.850 against 0.856), and at the fixed weight of 0.25 in 3.1 percent (0.817 against 0.838). We therefore make no claim that the tree inside a blend should be rescaled. What the tree is matters much less than what weight it is given, and the weight is the thing we provide a way to choose.

The same confound explains the one place where our simulated and empirical spatial results had appeared to disagree. At a fixed weight the simulated blend held a small edge over rescaling for area selection, in 56 percent of simulated landscapes, which did not reproduce on real ranges; with the weight cross-validated the simulated comparison is a dead heat as well (48 percent, mean margin 0.0002), consistent with the small and metric-dependent differences on real ranges in Supplementary Table S14.

### Supplementary Discussion

**Supplementary Discussion 1. The latitudinal diversity gradient as a corroboration of trait-scaling.**

A rescaled phylogeny should recover known geographic patterns in the rate of trait evolution, and the latitudinal diversity gradient offers such a test. In both classes, rescaling to trait evolution raised diversity in the temperate zone relative to the tropics: the slope of phylogenetic diversity against distance from the equator shallowed, and the richness-standardized index shifted poleward, rising steeply in mammals and flattening and reversing sign in birds (Supplementary Fig. S19, Supplementary Table S11). The two groups reach the same relative shift by opposite routes, mammals through higher trait-scaled diversity in the temperate zone with the tropics little changed, birds through lower trait-scaled diversity in the tropics with the temperate zone little changed. Both are consistent with one interpretation: lineages accumulate fastest in the tropics, but phenotypes diverge fastest at higher latitudes, so the tropics hold the most lineages while the temperate zones hold the most recent phenotypic change. The shift is not attributable to any single trait, since rescaling by each trait individually reproduces it, most strongly for life-history traits in mammals and dispersal ability in birds (Supplementary Fig. S14). That this recovers a pattern independently supported by direct estimates of faster trait evolution at high latitude (Lawson & Weir, 2014; Safi et al., 2011) is the point of reporting it: it corroborates that the rescaling captures a biologically meaningful signal, rather than resting a claim on the method itself. We note that latitudinal patterns in lineage diversification could in principle bias a rescaling that does not model them, which is why we treat this result as corroboration rather than as a finding about the gradient.

#### Supplementary Discussion 2. The advantage of trait-scaling extends to traits that were not used to rescale the tree.

The criterion throughout this study is feature diversity as far as it can be measured, which by definition includes the traits used to rescale the tree. To check that the gain from rescaling is not confined to those traits, we repeated three analyses with every tool scored against the held-out traits only, the portion of feature diversity the rescaled tree was never given. On real data (Supplementary Table S17), the rescaled tree predicted held-out uniqueness better than the measured traits did with one or two traits, and matched or exceeded the dated tree from two traits in mammals and three in birds; with a single trait the dated tree was marginally better (0.35 against 0.29 in birds, 0.43 against 0.39 in mammals). In simulation under the main model (Supplementary Fig. S22), trait-scaled phylogenetic diversity was preferred over 97 percent of the rate-by-coverage plane, and its surrogacy on held-out traits varied little with coverage (0.55 to 0.63, against about 0.27 for the dated tree). The dated tree was preferred only under near-clock evolution with sparse measurement; the single-trait empirical result is likewise at the sparsest coverage. Relaxing the correlation among traits in per-branch rate (Supplementary Fig. S23) showed where the held-out gain comes from. At the rate heterogeneity estimated for real birds and mammals (coefficient of variation 1.5 to 3.5), the trait-scaled tree beat the dated tree on held-out traits in 100, 100, 98 and 87 percent of simulations at correlations of 1, 0.75, 0.5 and 0.25, and in 37 percent with independent rates, where against the full target it still won 86 percent. Under near-clock evolution the two trees tied on held-out traits at every correlation. The advantage on unmeasured traits therefore persists under even weak correlation in rates among traits, and disappears only when rates are fully independent, the one case in which the full-target advantage reflects the measured traits alone.

### Supplementary Figures

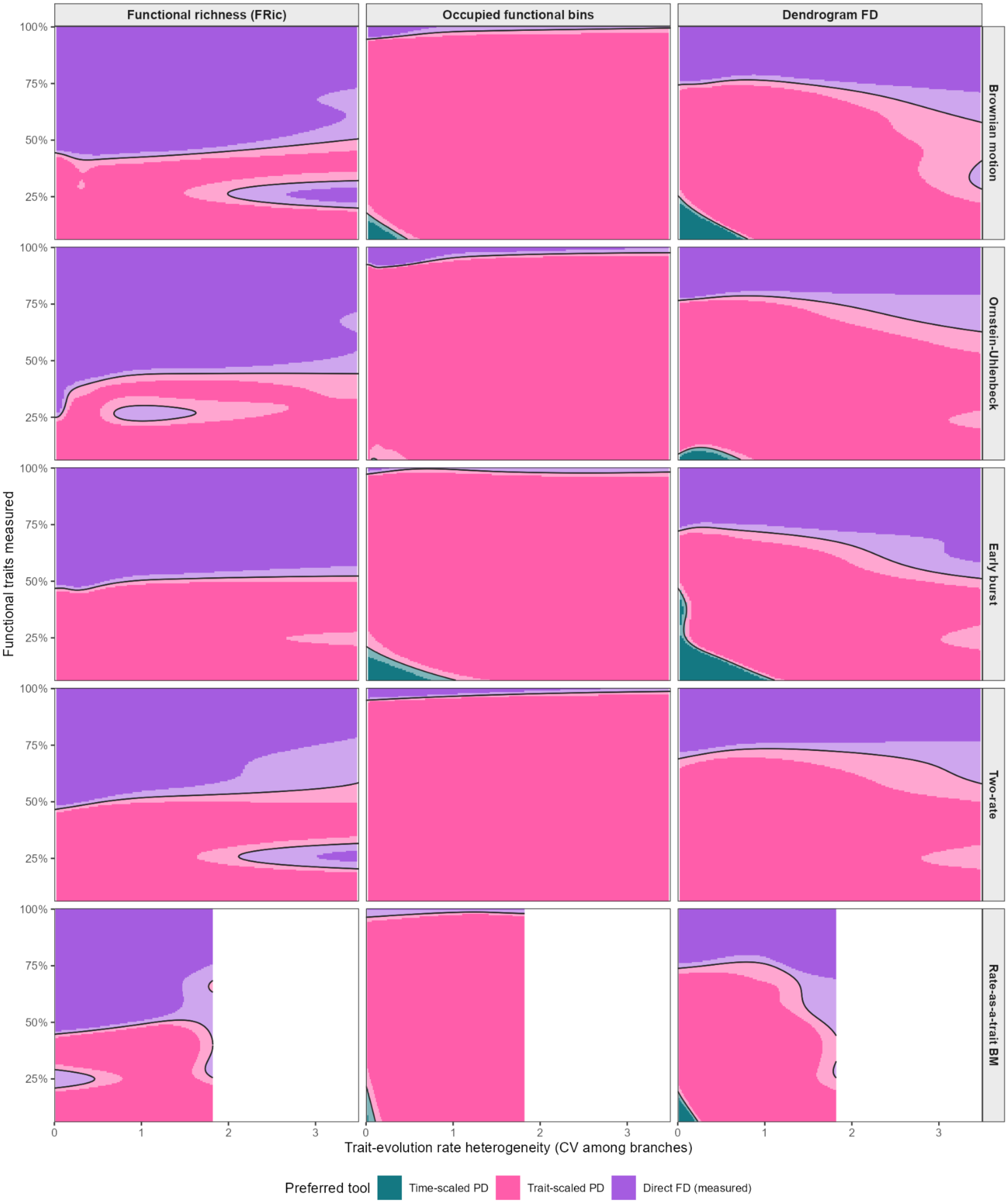


**Figure S1. The preferred-surrogate phase diagram is robust to the model of trait evolution.**

Each panel repeats the analysis of Fig. 3 for a combination of functional-diversity metric (columns: functional richness, occupied functional bins, and dendrogram-based functional diversity) and trait-evolution model (rows: Brownian motion, Ornstein-Uhlenbeck, early burst, a two-rate model, and the rate-as-a-trait Brownian model). As in Fig. 3, colour shows which of three tools best recovers a simulated community’s complete functional diversity, time-scaled phylogenetic diversity (teal), trait-scaled PD (pink), or direct functional diversity (violet), as a function of the coefficient of variation of among-branch evolutionary rates (horizontal axis) and the fraction of the functional trait space that is measured (vertical axis). Black curves are the boundaries where the leading two tools are equal (generalized additive model fits to 1,400 simulated communities per model), and pale shading marks where the leading margin is within about one standard error of a tie. To keep the rate-heterogeneity axis comparable across models, the four models in the upper rows share the same rate-generating backbone (an uncorrelated lognormal relaxed clock) and differ only in the trait-evolution process layered on it; the rate-as-a-trait Brownian model (bottom row) generates rate heterogeneity by its own mechanism, which saturates near a coefficient of variation of about two, so its panels span a shorter range. Model parameters are given in the Supplementary Methods. Across every model, trait-scaled PD is preferred throughout the broad regime of incomplete trait sampling with appreciable rate variation, direct functional diversity is preferred only when nearly all traits are measured, and time-scaled PD is preferred only under near-constant rates with sparse sampling, mirroring the main-text result and confirming that it does not depend on the assumed model of trait evolution.

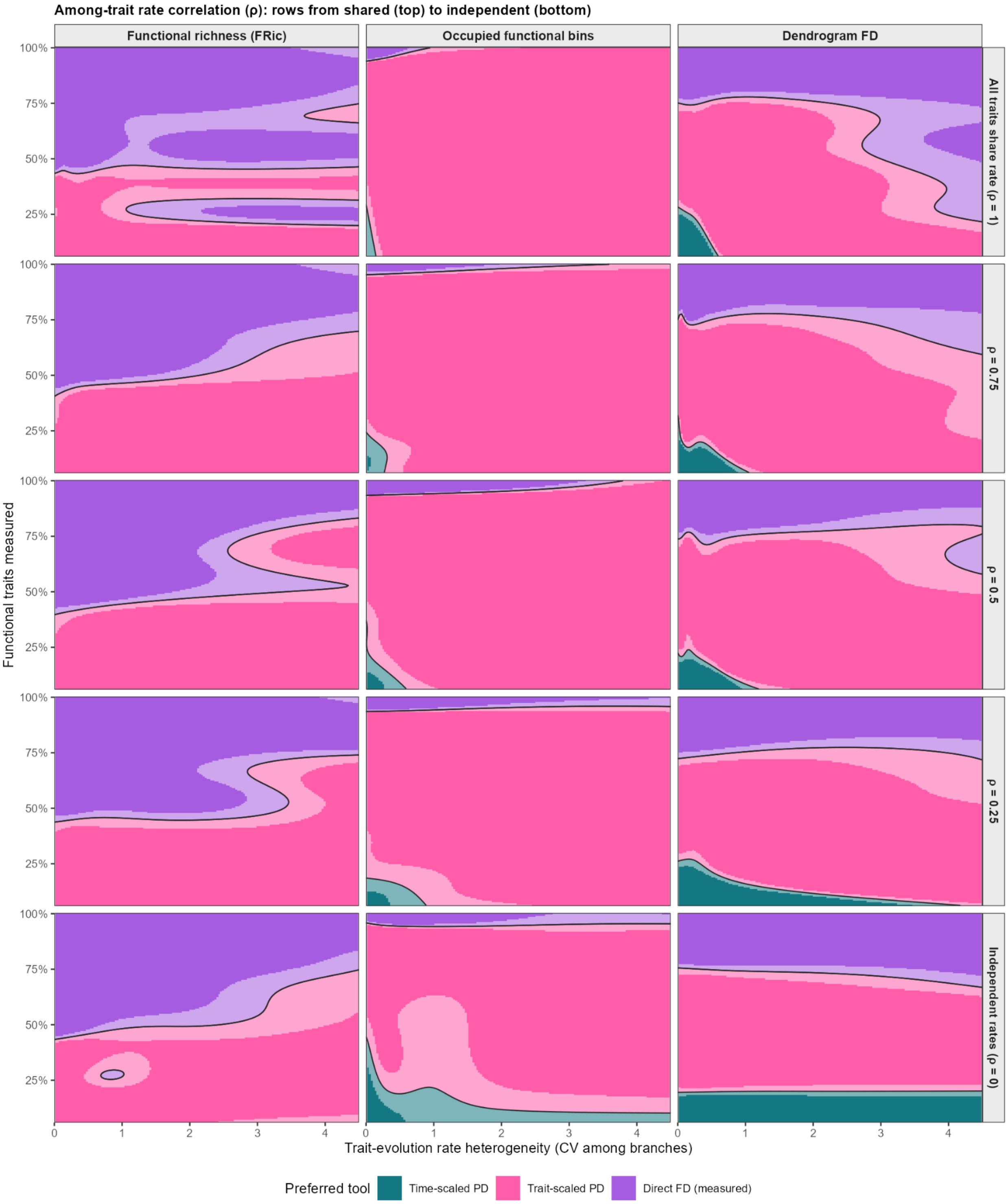



**Figure S2. The preferred-surrogate phase diagram is robust to how strongly evolutionary rates are correlated across traits.**

Each panel repeats the analysis of Fig. 3 for a combination of functional-diversity metric (columns: functional richness, occupied functional bins, and dendrogram-based functional diversity) and the degree to which the per-branch rate of trait evolution is shared across traits (rows, top to bottom: among-trait rate correlation $\rho = 1$, 0.75, 0.5, 0.25, and 0). At $\rho = 1$ all traits on a branch evolve at the same rate, the assumption of the main analysis, so the measured traits fully inform the evolutionary rate of the unmeasured ones; at $\rho = 0$ each trait has its own independent pattern of rate variation, so the measured traits carry no information about the rates of the unmeasured ones. As in Fig. 3, colour shows which of three tools best recovers a simulated community’s complete functional diversity, time-scaled phylogenetic diversity (teal), trait-scaled PD (pink), or direct functional diversity (violet), as a function of trait-evolution rate heterogeneity (the coefficient of variation of among-branch rates; horizontal axis) and the fraction of traits measured (vertical axis). Black curves are the boundaries where the leading two tools are equal (generalized additive model fits to 900 simulated communities per row), and pale shading marks where the leading margin is within about one standard error of a tie. Trait-scaled PD remains the preferred tool across the broad regime of incomplete sampling with appreciable rate variation at every value of $\rho$; lowering $\rho$ mainly cedes the sparsely sampled, near-clock corner to time-scaled PD (most visibly for dendrogram functional diversity), because when the measured traits no longer predict the rates of the unmeasured ones, rescaling from a small sample adds noise and time becomes the safer default. Trait-scaling therefore degrades gracefully rather than collapsing as rate variation becomes idiosyncratic among traits. Supplementary Fig. S23 repeats this analysis scored against the unmeasured traits only.

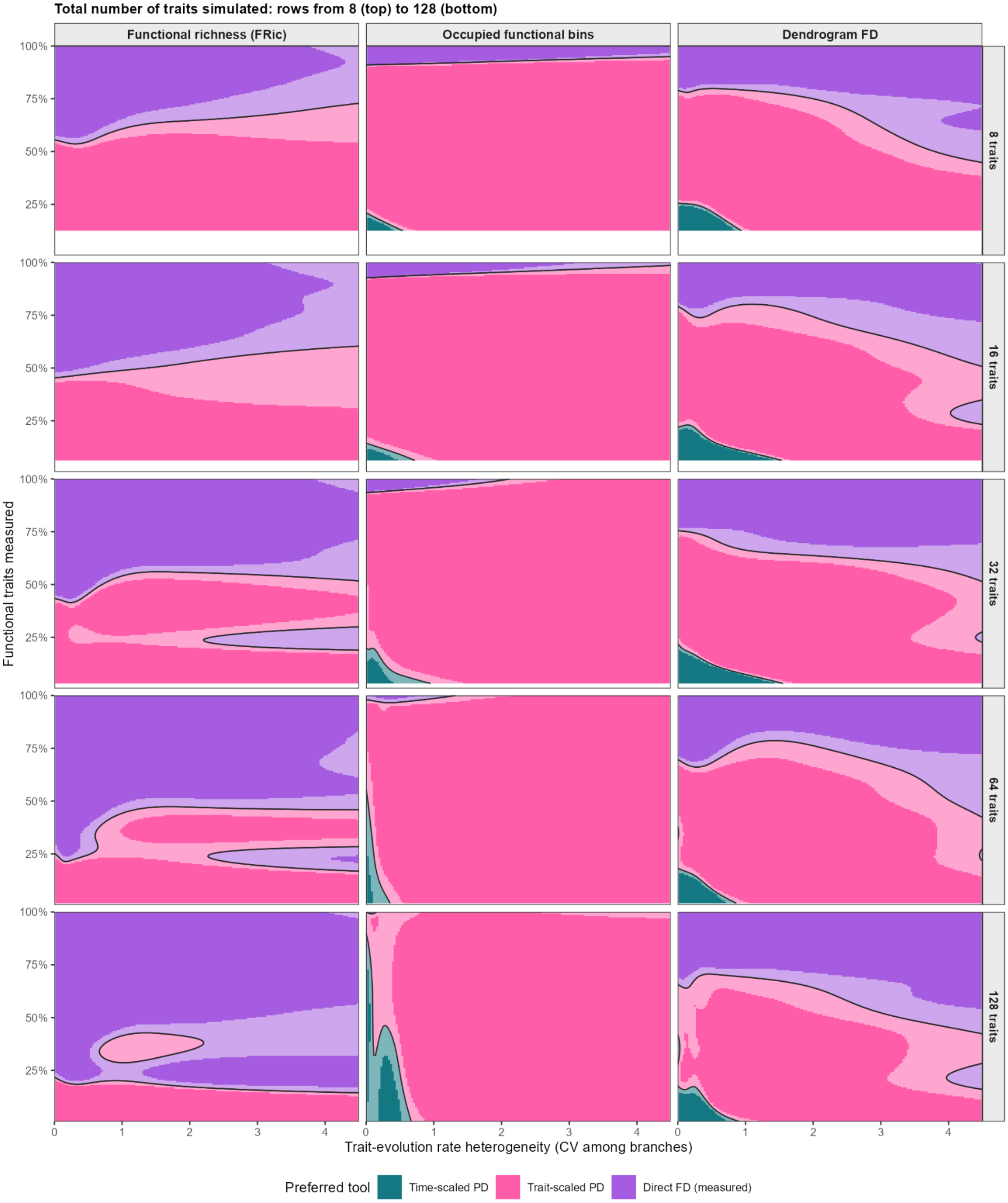


**Figure S3. The preferred-surrogate phase diagram is robust to the total number of traits.**

Each panel repeats the analysis of Fig. 3 for a combination of functional-diversity metric (columns) and the size of the simulated trait pool (rows, top to bottom: 8, 16, 32 (the main-text value), 64, and 128 traits). Colour shows which of three tools best recovers a simulated community’s complete functional diversity, time-scaled phylogenetic diversity (teal), trait-scaled PD (pink), or direct functional diversity (violet), as a function of trait-evolution rate heterogeneity (horizontal axis) and the fraction of the trait pool that is measured (vertical axis). Functional-diversity metrics are computed on four principal-components axes regardless of pool size, so the convex hull stays four-dimensional and tractable. Black curves are the boundaries where the leading two tools are equal (generalized additive model fits to 900 simulated communities per row), and pale shading marks a near-tie (within about one standard error). Trait-scaled PD is the preferred tool across the incomplete-sampling regime at every pool size. The one systematic trend is that the direct functional-diversity region (violet) expands as the pool grows, because the vertical axis is the fraction measured: a fixed fraction of a larger pool is a larger absolute number of measured traits, and measuring many traits directly makes functional diversity the best tool. What matters is therefore the absolute number of traits in hand rather than the pool size itself, and trait-scaled PD remains preferred wherever sampling is genuinely incomplete. The blank strip at the bottom of the 8- and 16-trait rows reflects the floor of one measured trait (a minimum fraction of 1/n_total) on the shared vertical axis.

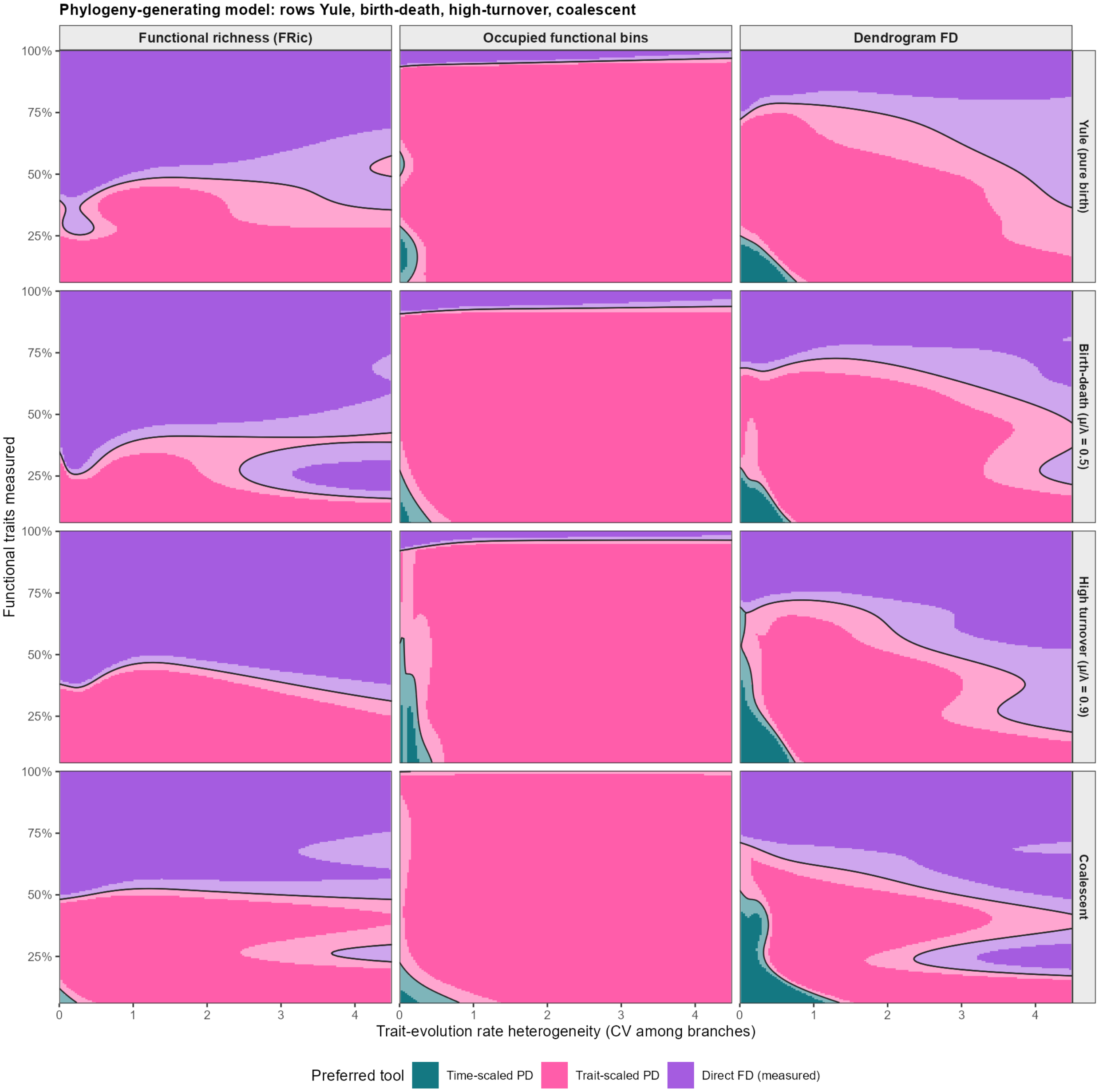


**Figure S4. The preferred-surrogate phase diagram is robust to the phylogeny-generating model.**

Each panel repeats the analysis of Fig. 3 for a combination of functional-diversity metric (columns) and the model used to simulate the phylogeny (rows: a pure-birth Yule process, the default for the other simulations; a birth-death process with an extinction-to-speciation ratio of 0.5; a high-turnover birth-death process (ratio 0.9); and a coalescent). All trees are rescaled to a common root age, so they differ only in shape (the distribution of node depths and branch lengths). Colour shows which of three tools best recovers a simulated community’s complete functional diversity, time-scaled phylogenetic diversity (teal), trait-scaled PD (pink), or direct functional diversity (violet), as a function of trait-evolution rate heterogeneity (horizontal axis) and the fraction of traits measured (vertical axis); black curves are boundaries where the leading two tools are equal (generalized additive model fits to 700 simulated communities per row) and pale shading marks a near-tie (within about one standard error). The preferred-tool pattern is essentially unchanged across tree models: trait-scaled PD is preferred throughout the broad regime of incomplete sampling with appreciable rate variation. The only visible effect of tree shape is that the very tippy coalescent trees, and to a lesser extent the high-turnover birth-death trees, hand a slightly larger share of the sparsely sampled near-clock corner to time-scaled PD, consistent with those trees being structurally more clocklike near the tips.

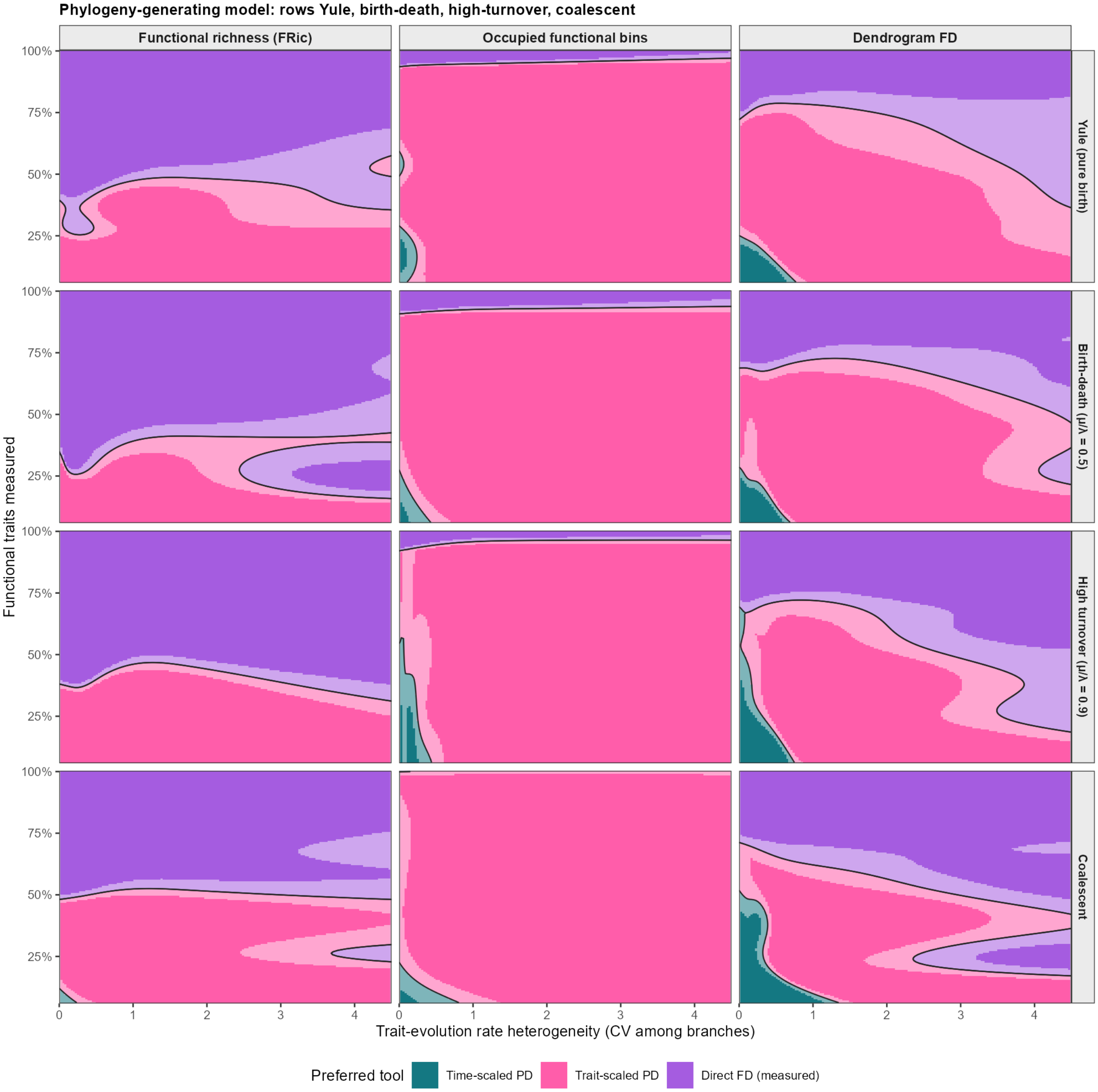

**Figure S5. The preferred-surrogate phase diagram is robust to dimensionality reduction of the functional space.**

Each panel repeats the analysis of Fig. 3 for a combination of functional-diversity metric (columns) and the number of principal-components axes retained before the metrics are computed (rows: 2, 3, and 4 axes, and no reduction, that is, all traits). Because convex-hull functional richness is computationally intractable beyond about six dimensions, the total trait pool was set to six so that the no-reduction row is feasible; the fraction-measured axis is therefore coarse (six levels), and occupied-bin resolution was scaled so that spaces of different dimensionality use a comparable total number of bins. Colour shows which of three tools best recovers a simulated community’s complete functional diversity, time-scaled phylogenetic diversity (teal), trait-scaled PD (pink), or direct functional diversity (violet), as a function of trait-evolution rate heterogeneity (horizontal axis) and the fraction of traits measured (vertical axis); black curves are boundaries where the leading two tools are equal (generalized additive model fits to 400 simulated communities per row) and pale shading marks a near-tie. The preferred tool is unchanged across every level of reduction, including no reduction at all: trait-scaled PD is preferred throughout the broad regime of incomplete sampling with appreciable rate variation. Reducing to fewer axes leaves these large regions intact but does introduce some additional fine structure in the boundaries (small islands and wiggles, most apparent at two axes), so this fine structure should not be over-interpreted in any of the phase diagrams; retaining four axes in the main analysis neither creates nor distorts the result.

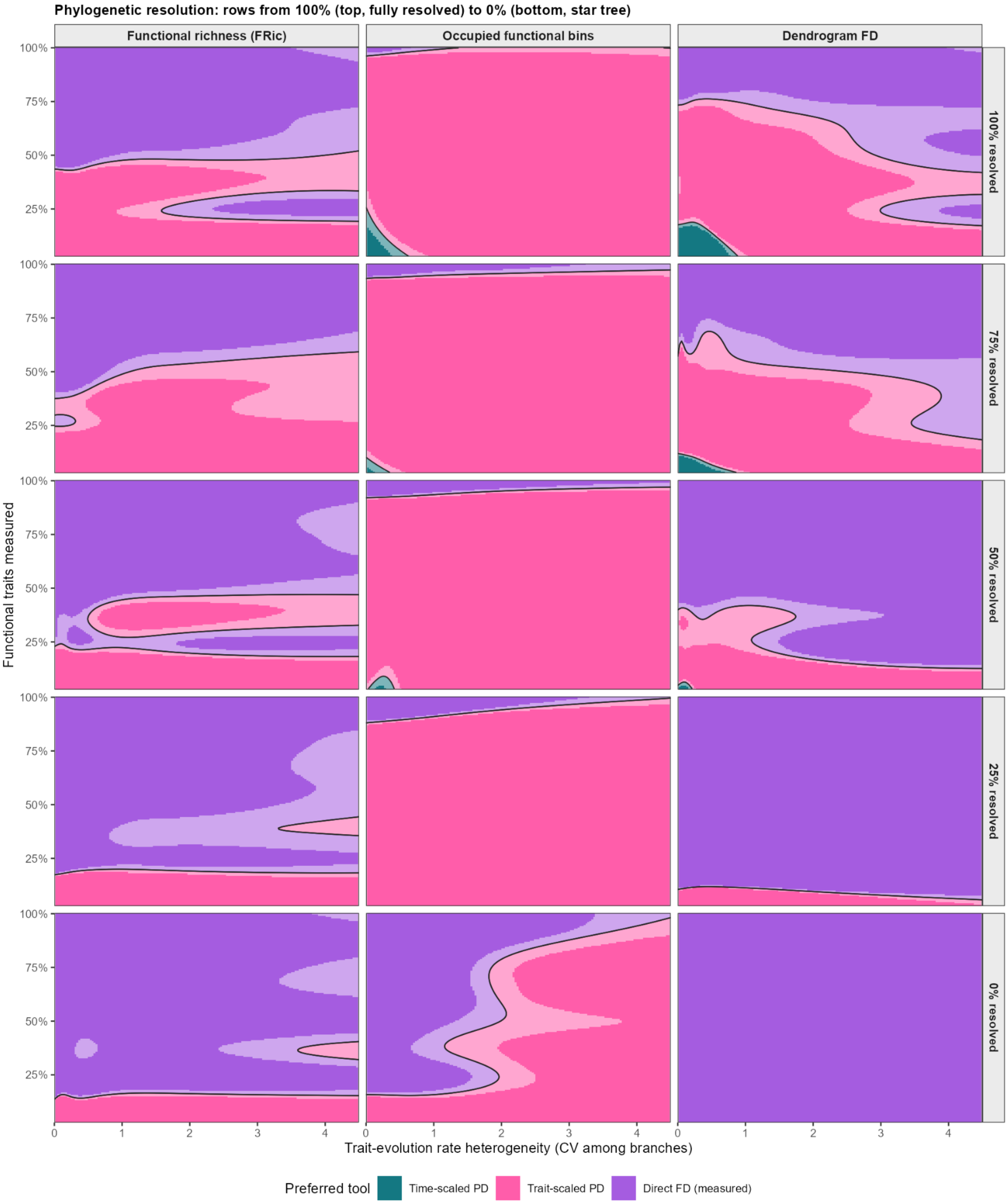



**Figure S6. The preferred surrogate depends on phylogenetic resolution.**

Preferred-tool phase diagrams (as in Fig. 3: trait-evolution rate heterogeneity on the x-axis, fraction of traits measured on the y-axis, one column per functional metric) computed at five levels of phylogenetic resolution, from a fully resolved tree (top) to a completely unresolved star tree (bottom). Traits and the true functional space are simulated on the fully resolved tree; internal nodes are then randomly collapsed to the target resolution (tip depths preserved, so only branching order is lost) before any tool sees the tree, and the trait-scaled tree is rebuilt from measured traits on the collapsed topology. As resolution declines, time-scaled phylogenetic diversity degrades sharply (falling below random on a star tree), whereas trait-scaled diversity degrades far more gracefully and beats time-scaled across essentially the entire space (from 79% of the design at full resolution to 99% at a star tree). Below roughly 50% resolution, however, using the measured traits directly outperforms either phylogenetic approach: rescaling by traits salvages much of a poorly resolved phylogeny's value, but does not make the tree indispensable.

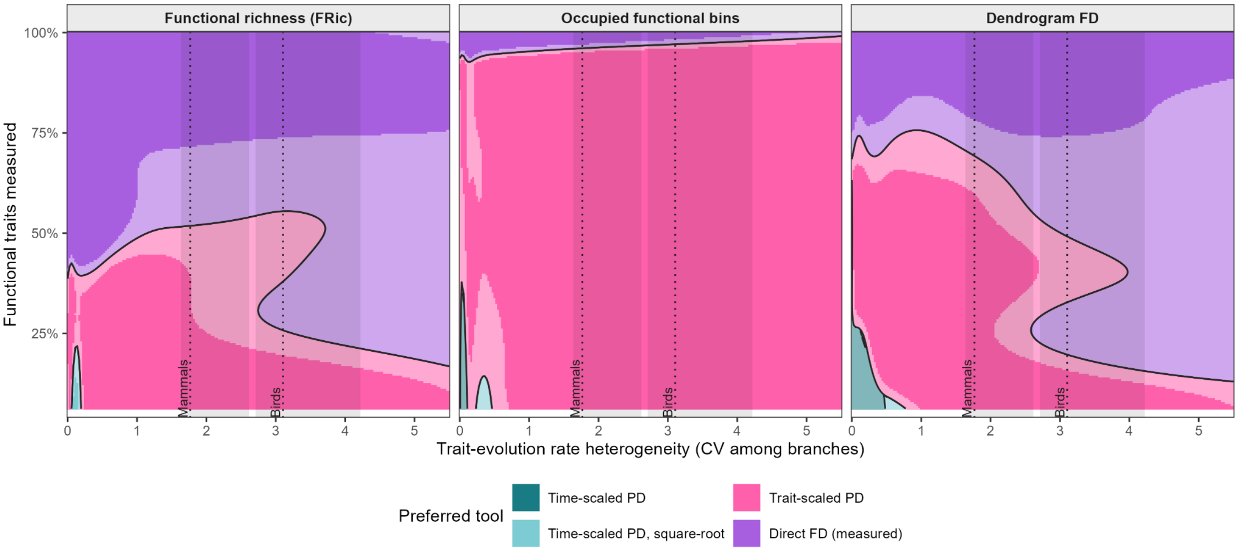


**Figure S7. Correcting how phenotypic distance scales with time does not substitute for using trait data.**

The preferred-tool phase diagram of Fig. 3, repeated with a fourth tool: greedy selection on a dated tree whose branch lengths have been square-root transformed. Under Brownian motion the expected Euclidean phenotypic change along a branch grows with the square root of its duration rather than linearly, so a dated tree is a misspecified scale for phenotypic difference even under a strict clock (Letten & Cornwell, 2015), and this arm asks whether correcting that functional form alone, using no trait data, is enough. It is not. The transformed tree improved on the untransformed one in 59 percent of simulated scenarios, but it occupies under one percent of the mapped plane in every panel, confined to the same sparse, near-clock corner the untransformed dated tree occupies, and it never becomes competitive once evolutionary rates vary. Axes, shading and the real bird and mammal rate bands are as in Fig. 3.

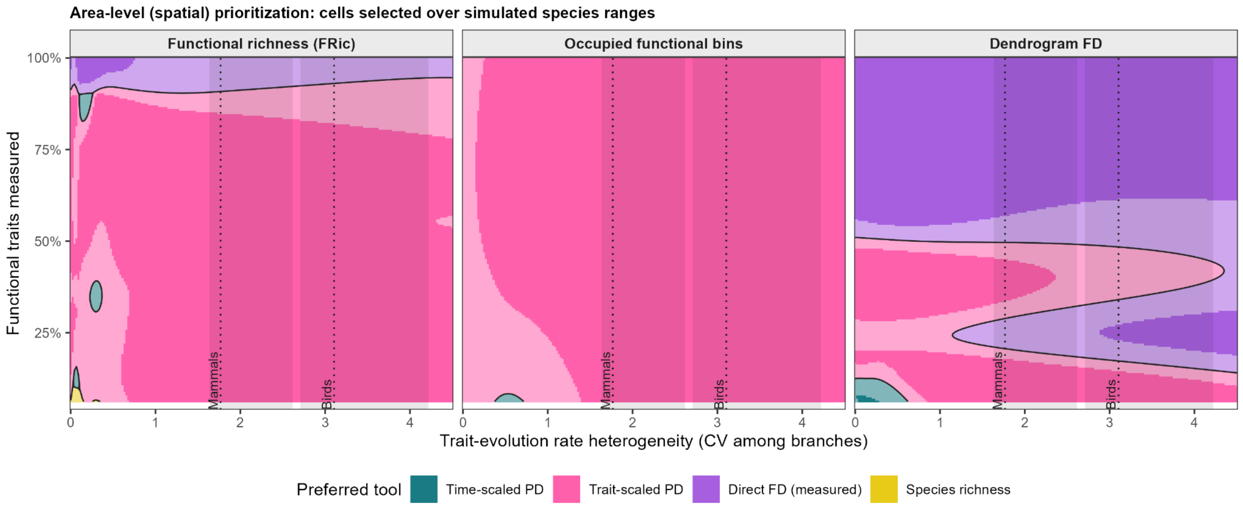


**Figure S8. Trait-scaling is the preferred tool for spatial (area-level) prioritization, just as for species-level prioritization.**

Area-level version of Figure 3: each simulated species is given a geographic range on a grid and the tools select grid cells rather than individual species. Following Rangel, Diniz-Filho and Colwell (2007), range position is treated as a phylogenetically evolving trait (each species’ range centroid is two coordinates evolving under Brownian motion on the tree, so closely related species occupy nearby regions), and each species receives a contiguous range of heavy-tailed size grown around its centroid. Colour shows which of four tools best recovers a simulated assemblage’s complete functional diversity, time-scaled phylogenetic diversity (teal), trait-scaled PD (pink), the measured functional metric directly (violet), or a strict species-richness selection (gold), as a function of trait-evolution rate heterogeneity (the coefficient of variation of among-branch rates of trait evolution; horizontal axis) and the fraction of the trait space that is measured (vertical axis). Because the simulation knows the full trait space, each tool is scored against all traits, measured and unmeasured, by the area under its functional-accumulation curve; this is the fair comparison the empirical area analysis cannot make. Panels are three functional-diversity metrics: functional richness (convex-hull volume), occupied functional bins, and dendrogram-based functional diversity. Black curves are the boundaries where the leading two tools are equal (generalized additive model fits to 1,200 simulated landscapes), and pale shading marks where the leading margin is within about one standard error of a tie. Vertical dotted lines give the rate heterogeneity estimated for real birds and mammals from their phylogenies and traits (Rphylopars reconstruction), with bands spanning the 10th to 90th percentile of a bootstrap across the measured traits. As in the species-level analysis (Fig. 3), trait-scaled PD is preferred across the broad regime of incomplete sampling with appreciable rate variation, the measured metric only when nearly all traits are measured, and time-scaled PD only under near-constant rates with sparse sampling. Strict species richness never becomes the preferred tool anywhere on the mapped plane, although across individual simulated landscapes it is the top performer in about a sixth of them, concentrated where rates are near-constant and few traits are measured, and by small margins. Its apparent advantage on dendrogram functional diversity in the empirical analysis therefore reflects scoring against measured traits alone rather than a genuine superiority of richness.

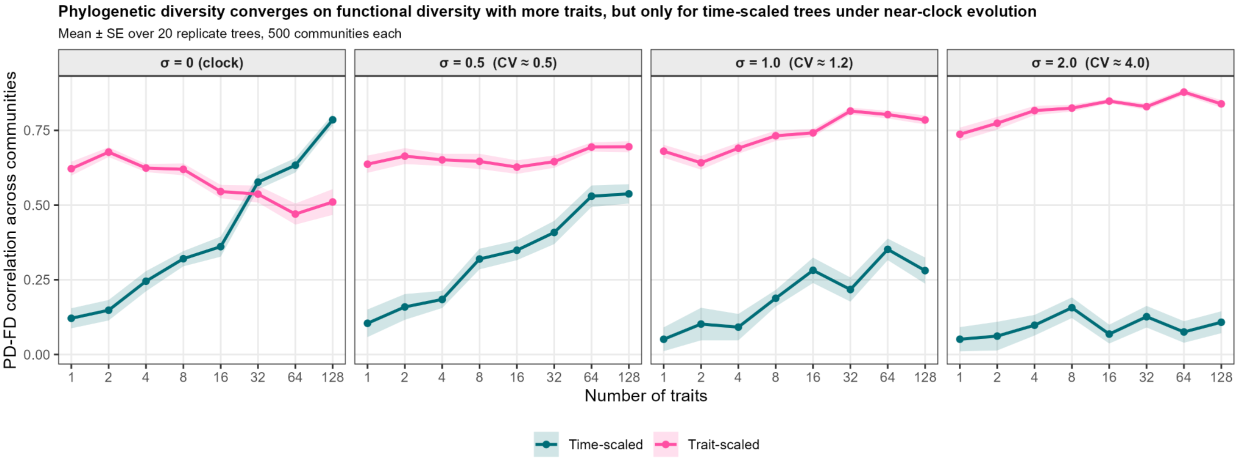


**Figure S9. Phylogenetic diversity converges on functional diversity as more traits are measured, but for time-scaled trees only under near-clock evolution.**

Following Tucker *et al.* (2018), for random communities we correlated phylogenetic mean pairwise distance with functional mean pairwise distance (Euclidean distance in standardized trait space) across communities, as a function of the number of traits, separately for the time-scaled tree (teal) and the trait-scaled tree (pink). Panels are increasing levels of trait-evolution rate heterogeneity (from a strict clock, left, to a coefficient of variation of about four, right; the realized value is given in each panel). Points and bands are the mean and standard error over 20 replicate trees, each summarized over 500 communities. Under a strict clock the time-scaled correlation rises steadily with the number of traits, reproducing Tucker et al. and eventually exceeding the trait-scaled correlation (with no rate variation to exploit, trait-scaling only adds reconstruction noise). As rate heterogeneity increases, the time-scaled correlation saturates at progressively lower ceilings (about 0.8 under the clock, falling to about 0.1 at the highest rate variation), so no number of traits makes time-scaled phylogenetic diversity a good surrogate for functional diversity, whereas the trait-scaled correlation stays high (about 0.7 to 0.9) throughout. The rate heterogeneity estimated for real birds and mammals (coefficient of variation about 1.6 to 3.2) falls between the two rightmost panels.

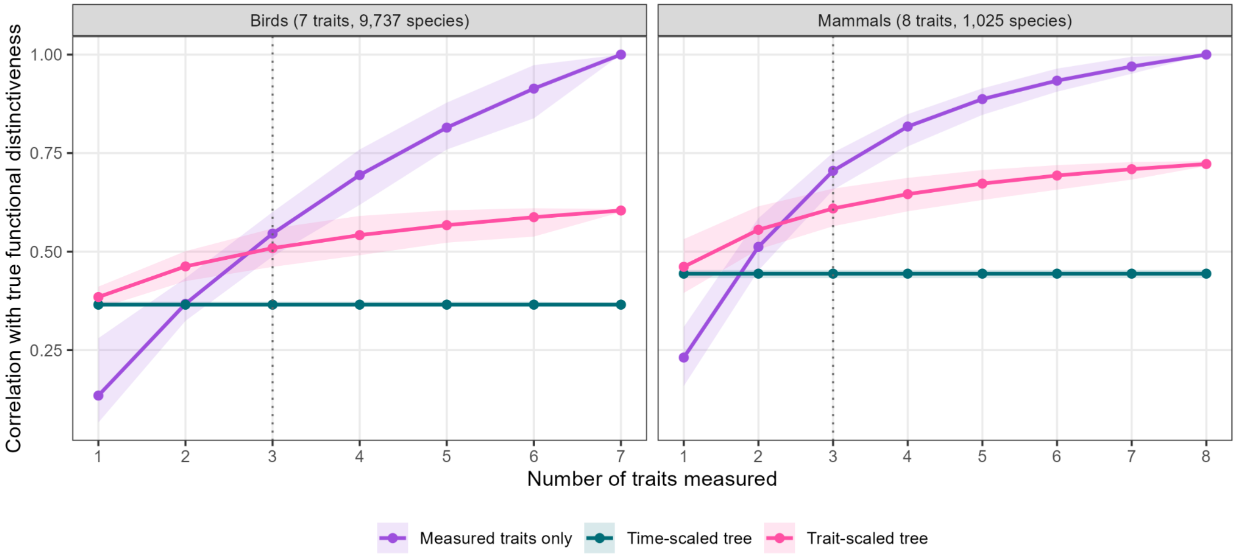


**Figure S10. With few traits in hand, a phylogeny rescaled by those traits describes functional distinctiveness better than the traits themselves.**

For every non-empty subset of a taxon’s measured traits (all 127 subsets for birds, all 255 for mammals), three descriptions were scored by how well they recover each species’ functional distinctiveness over the complete trait set: uniqueness computed from the visible traits alone (violet), evolutionary distinctiveness on the dated tree (teal), and evolutionary distinctiveness on a tree rescaled using only the visible traits (pink). Points are means across subsets and replicate trees, bands span the 10th to 90th percentile across subsets, and the dotted line marks the coverage at which measured traits overtake the rescaled tree, which is three traits in both classes. The rescaled tree is the better description at one and two traits, ahead of the measured traits in 100 percent of bird subsets and in 100 and 71 percent of mammal subsets, and it exceeds the dated tree at every level of coverage. The same comparison scored against the held-out traits only is given in Supplementary Table S17. Analyses use species with complete trait records (9,737 birds, 1,025 mammals) so that no imputation, which would itself use the phylogeny, can enter the target. The crossover depends on the distinctiveness metric: under nearest-neighbour distinctiveness rather than fair-proportion distinctiveness it falls at two traits in birds.

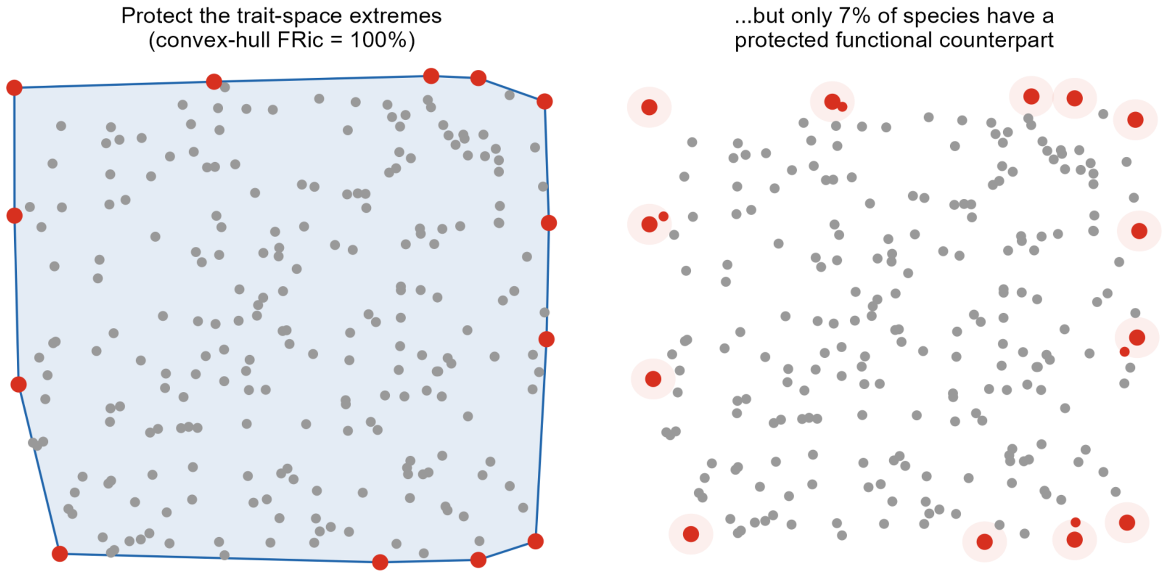


**Figure S11. Convex-hull functional richness saturates at the trait-space extremes.**

In a schematic two-dimensional trait space (grey points are species), the species at the vertices of the occupied region (red) define the convex hull (blue) and so capture 100 percent of convex-hull functional richness (left). Protecting only these extreme species leaves the functional interior unrepresented: here only 7 percent of species fall within a small trait distance (shaded circles) of a protected species (right). This vertex saturation motivates the density-aware metrics (occupied-bin richness, dendrogram functional diversity) used in the main analyses.

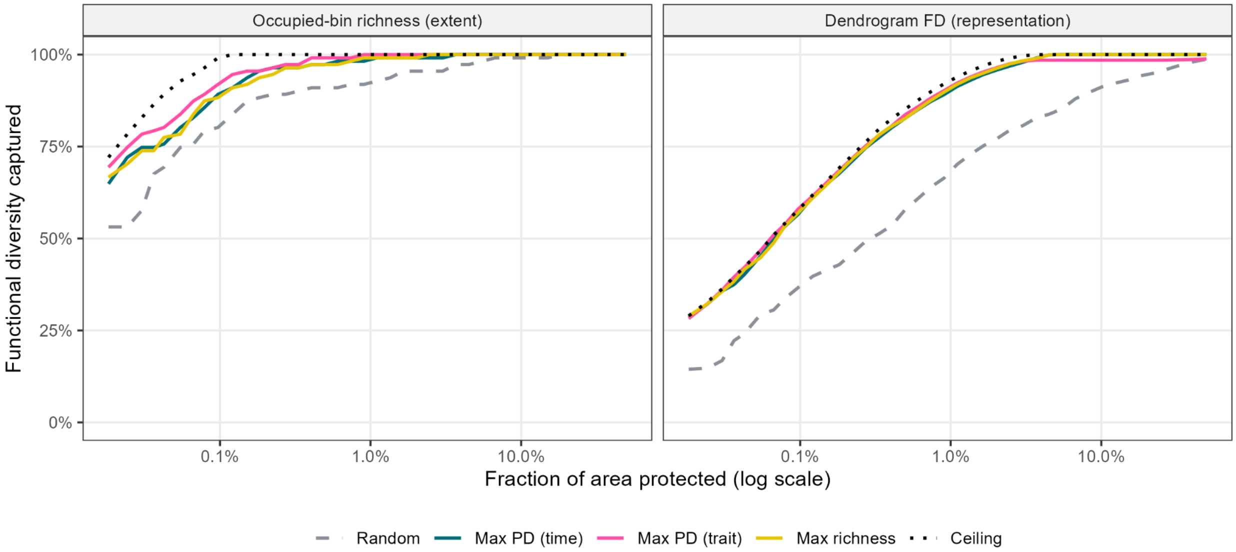

**Figure S12. Area-level functional-diversity accumulation curves.**

For a representative mammal replicate (unique traits), the fraction of a functional metric captured as protected area accumulates when 100 km grid cells are selected from scratch by random order, maximum phylogenetic diversity on the time-scaled or trait-scaled tree, maximum species richness, or by maximizing the metric directly (ceiling). Left: occupied-bin richness (a functional-extent metric); right: dendrogram functional diversity (a representation metric). The horizontal axis is log-scaled to resolve the informative sub-one-percent regime. Differences among orderings are small in absolute capture but integrate into the surrogacy differences summarized in Supplementary Fig. S17, Supplementary Fig. S18, and Supplementary Tables S2 to S4.

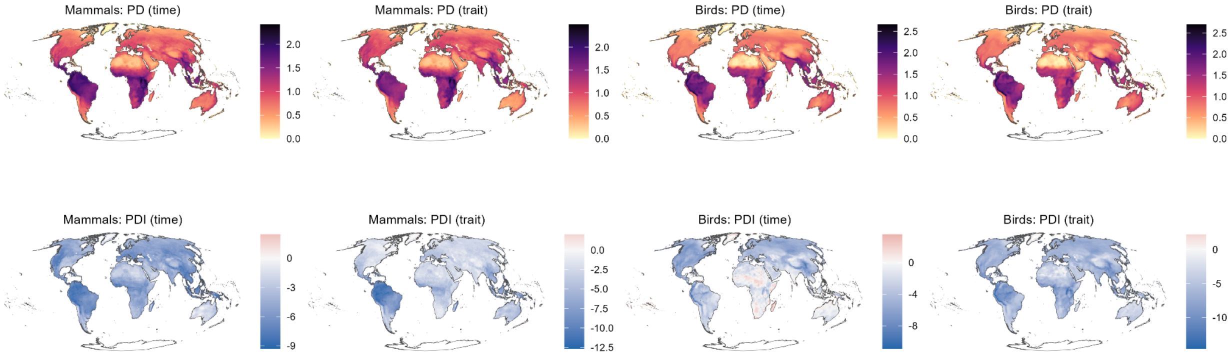


**Figure S13. Global maps of phylogenetic diversity (PD) and the richness-standardized index (PDI) under time-scaled and trait-scaled phylogenies.**

For each 100 km equal-area grid cell, PD and PDI were computed on the time-scaled (dated) tree and on the trait-scaled tree (branch lengths rescaled by the measured traits), for mammals and birds, averaged over the posterior tree distribution. Top row: PD, shown on a sequential magma scale (light = low, dark = high) and scaled without centring within each map so that the time-scaled and trait-scaled maps are directly comparable. Bottom row: PDI, phylogenetic diversity standardized by species richness, a signed index shown on a colourblind-safe diverging scale centred at zero (blue = below the richness expectation, indicating phylogenetic clustering; red = above it, indicating overdispersion). Columns are, left to right, mammals (time-scaled), mammals (trait-scaled), birds (time-scaled), birds (trait-scaled). These are the underlying maps from which the trait-minus-time difference maps in Supplementary Fig. S19a to d are derived.

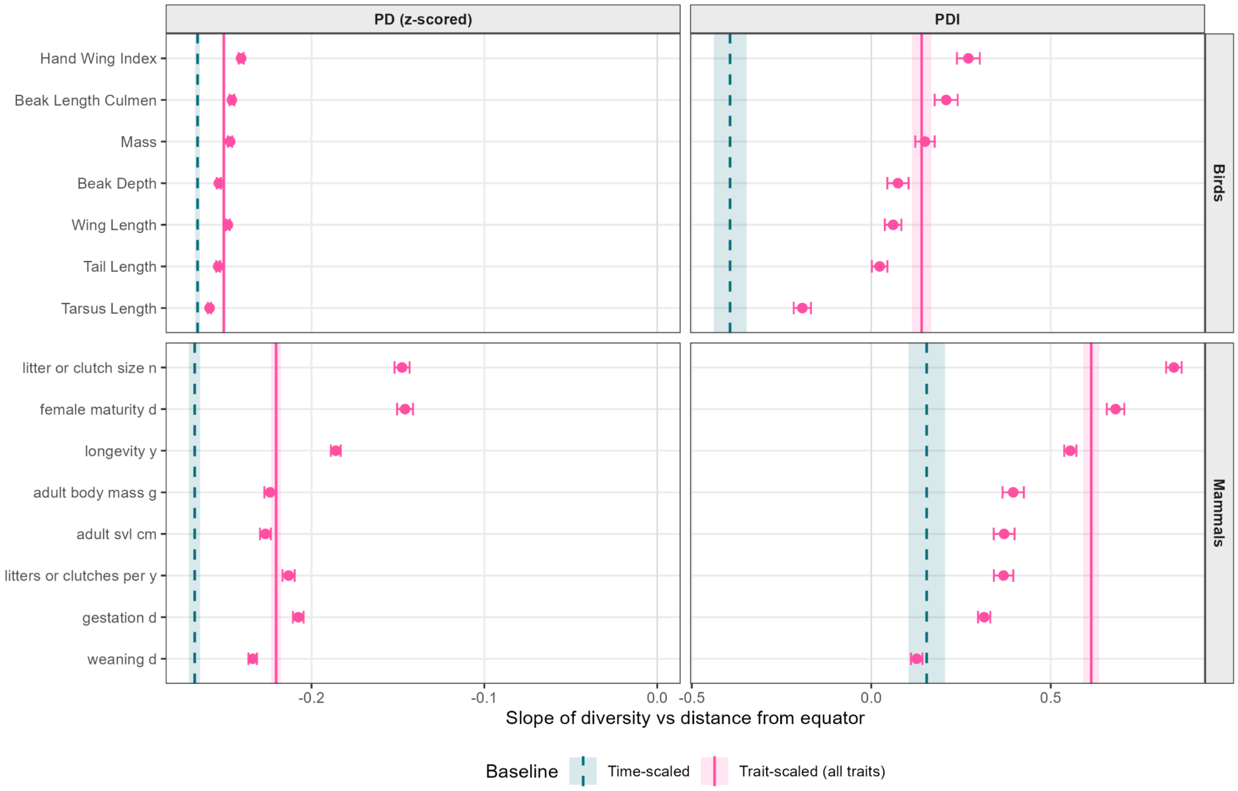


**Figure S14. The poleward shift in trait-scaled phylogenetic diversity is robust to which single trait rescales the tree.**

For each taxon (rows) and each functional trait, the phylogeny was rescaled by that one trait (across 20 posterior trees) and the slope of diversity against distance from the equator was recomputed for z-scored PD (left) and PDI (right). Pink points are the per-trait (single-trait, trait-scaled) slopes, with horizontal bars spanning ±1 standard deviation across the 20 posterior trees. Reference lines give the two baselines, computed identically across the same trees: the time-scaled tree (teal dashed) and the tree scaled by all traits jointly (pink solid), each with a shaded band of ±1 standard deviation across trees. Traits are ordered by their PDI slope. For PDI, nearly every single trait raises the slope above the time-scaled baseline (the shift toward higher latitudes), and no single trait accounts for it: the effect is strongest for life-history traits in mammals (litter or clutch size, age at female maturity) and for dispersal ability in birds (hand-wing index). PD slopes, which largely track species richness, are similar across traits and close to both baselines. The across-tree spread is small throughout, so the slopes are robust to phylogenetic uncertainty.

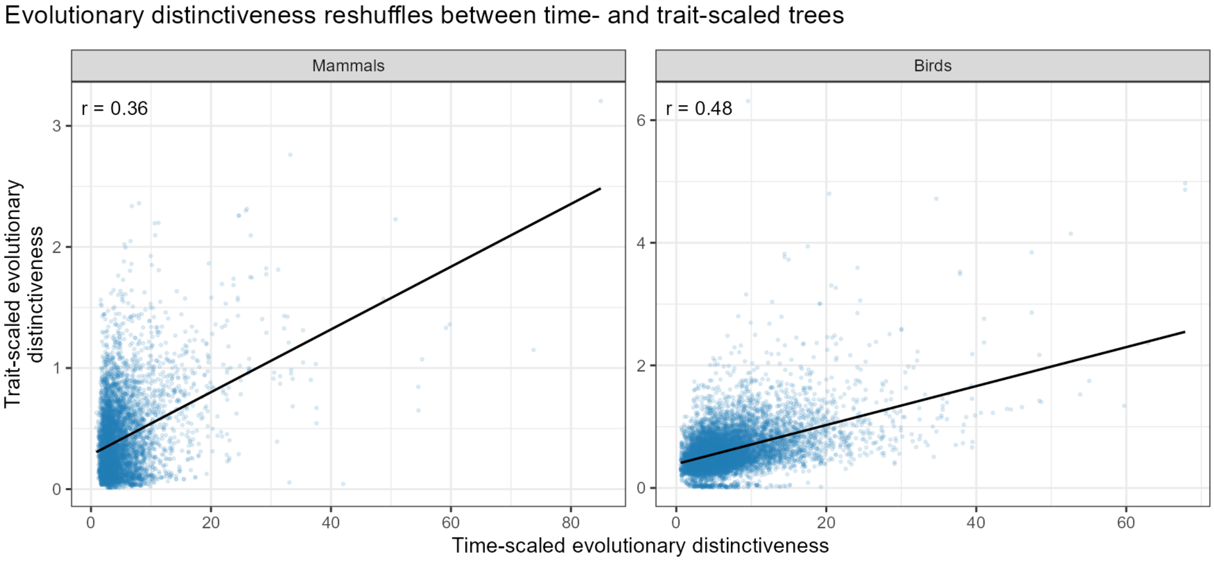


**Figure S15. Evolutionary distinctiveness reshuffles between the time- and trait-scaled trees.**

Per-species evolutionary distinctiveness on the trait-scaled tree against that on the time-scaled tree, for mammals and birds (unique trait sets, full imputed phylogeny). The two are only weakly to moderately correlated (r = 0.36 in mammals, 0.48 in birds), so the two branch-length choices prioritize substantially different species.

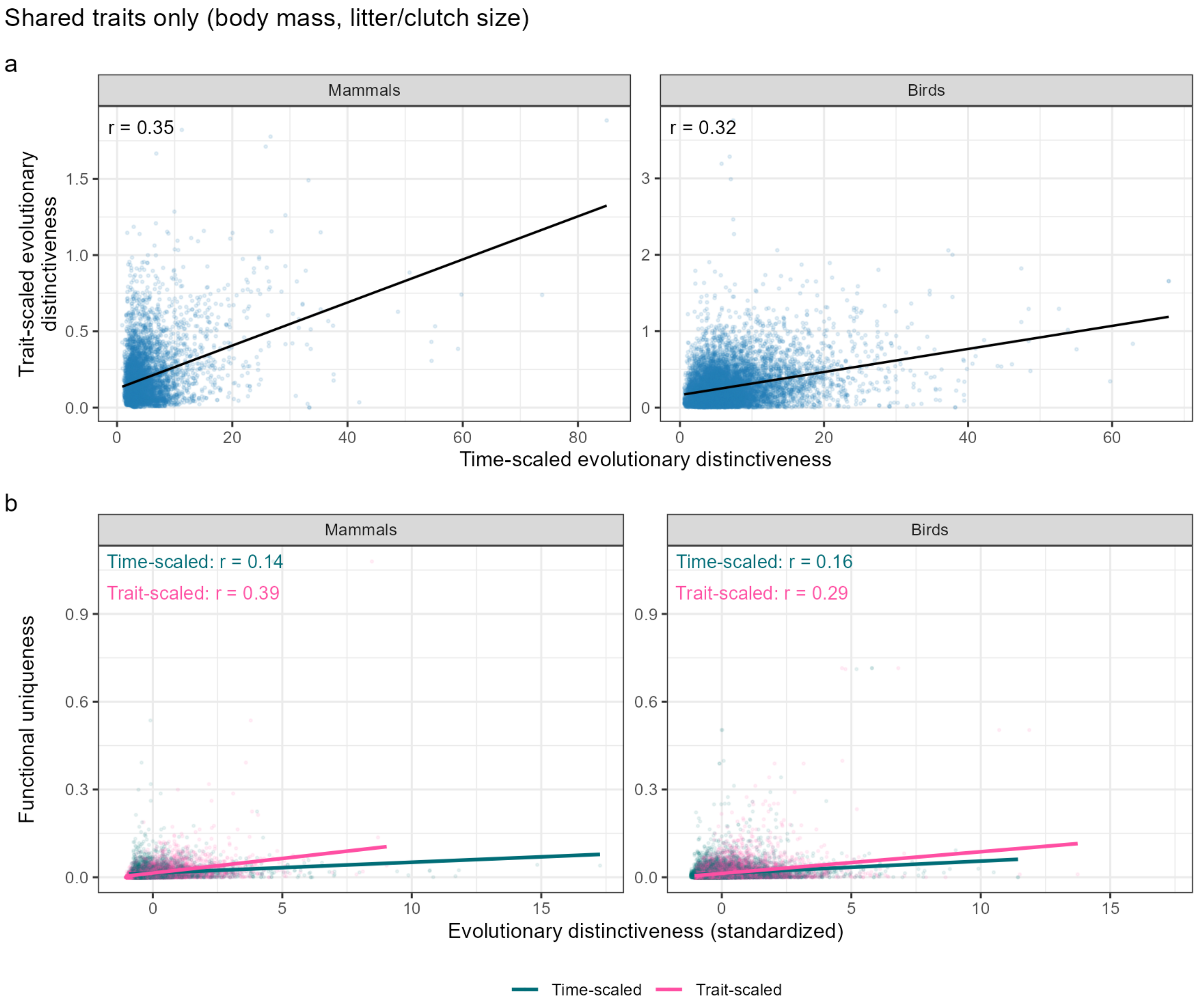



**Figure S16. Conservation prioritization using the shared (cross-taxon) trait set.**

The shared-trait version of Figure 7 and Supplementary Figure S15 combined: (a) evolutionary distinctiveness on the trait- versus time-scaled trees, and (b) functional uniqueness against standardized distinctiveness on each tree, ffor mammals and birds using the two traits measured in both (body mass and litter or clutch size). With only two traits the relationship with uniqueness is weaker for both trees (Spearman correlations of 0.41 against 0.18 in mammals and 0.24 against 0.13 in birds), and in birds the trait-scaled advantage rests largely on species whose nearest neighbour has identical trait values, so the shared set supports the direction of the main-text result but not its size.

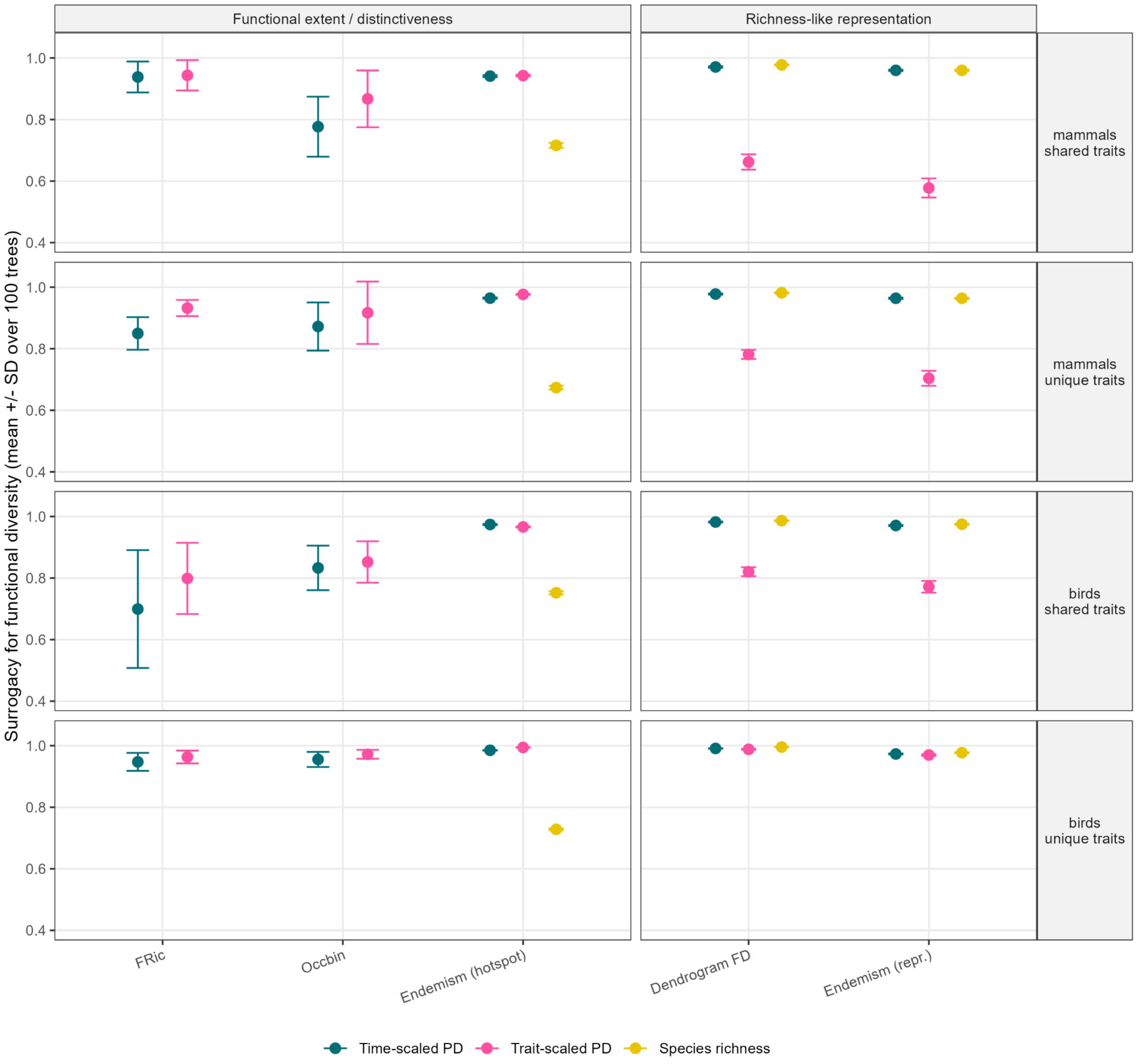


**Figure S17. Area-level surrogacy for functional diversity across both trait sets, with a species-richness baseline.**

The full version of Supplementary Figure S18, adding the shared (cross-taxon) trait set. Grid cells of 100 km were selected by complementarity to maximize phylogenetic diversity on the time-scaled tree (teal) or the trait-scaled tree (pink), or to maximize species richness (gold). Rows are taxon by trait set; columns separate metrics that reward functional extent and distinctiveness (convex-hull volume, occupied-bin richness, and functional endemism scored as hotspot overlap) from richness-like representation metrics (dendrogram functional diversity and range-weighted functional endemism). Points are means over 100 replicate trees and bars are one standard deviation. A species-richness baseline is not defined for convex-hull volume or occupied-bin richness and is therefore not plotted for those metrics. On the extent and distinctiveness metrics, trait-scaled prioritization equals or exceeds time-scaled prioritization in all four taxon by trait-set combinations, with one exception, endemism hotspots in birds on the shared trait set (0.966 versus 0.974), and the richness baseline falls far behind on endemism (0.67 to 0.75). On the richness-like metrics, ranking cells by species richness alone performs as well as either phylogenetic criterion while trait-scaled surrogacy falls to 0.58 to 0.82; birds on the taxon-specific trait set are the exception, with all three criteria tied near the ceiling. The accumulation curves underlying one of these cells are shown in Supplementary Figure S12, and per-replicate values are in Supplementary Tables S2, S3, and S4.

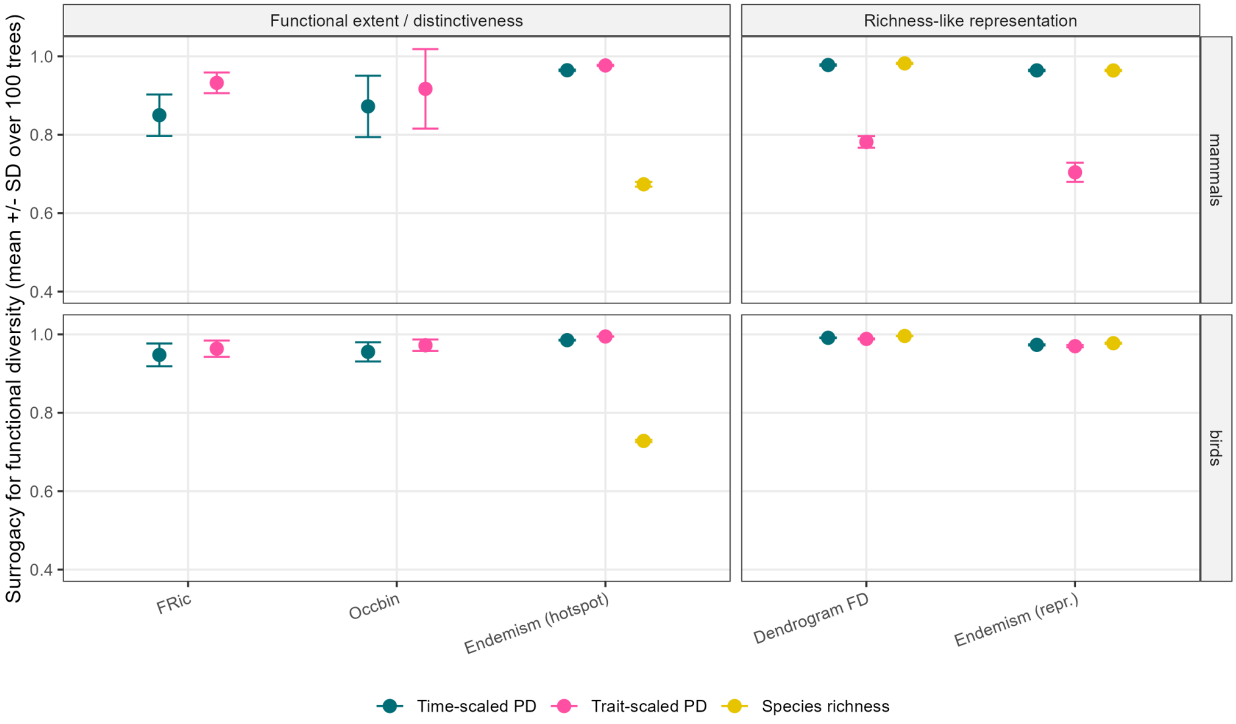


**Figure S18. Trait-scaling improves functional-diversity surrogacy for functional extent and distinctiveness, and a species-richness baseline exposes a confound for richness-like metrics.**

Surrogacy for functional diversity when 100 km grid cells are selected by complementarity to maximize phylogenetic diversity on the time-scaled tree (teal) or the trait-scaled tree (pink), or simply to maximize species richness (gold), for mammals (top row) and birds (bottom row). Surrogacy is scaled so that one means the criterion captures as much of the target metric as maximizing that metric directly and zero means it does no better than selecting cells at random (Methods). Points are means over 100 replicate trees and bars are one standard deviation. Left panels show metrics that reward functional extent and distinctiveness: convex-hull volume (FRic), occupied-bin richness (Occbin), and functional endemism scored as overlap with endemism hotspots. Trait-scaled prioritization matches or exceeds time-scaled prioritization on all three, and the richness baseline falls far behind on endemism (0.67 in mammals and 0.73 in birds). Right panels show richness-like representation metrics, functional-dendrogram diversity and range-weighted functional endemism, on which time-scaled prioritization appears excellent but ranking cells by species richness alone does as well or better, showing that the apparent advantage of time-scaling on these metrics is a species-richness effect rather than a property of the branch lengths. Results use the taxon-specific (unique) trait sets; a species-richness baseline is not defined for FRic and occupied-bin richness and is therefore not plotted for those metrics. Values for all taxa and both trait sets are in Supplementary Tables S2, S3, and S4.

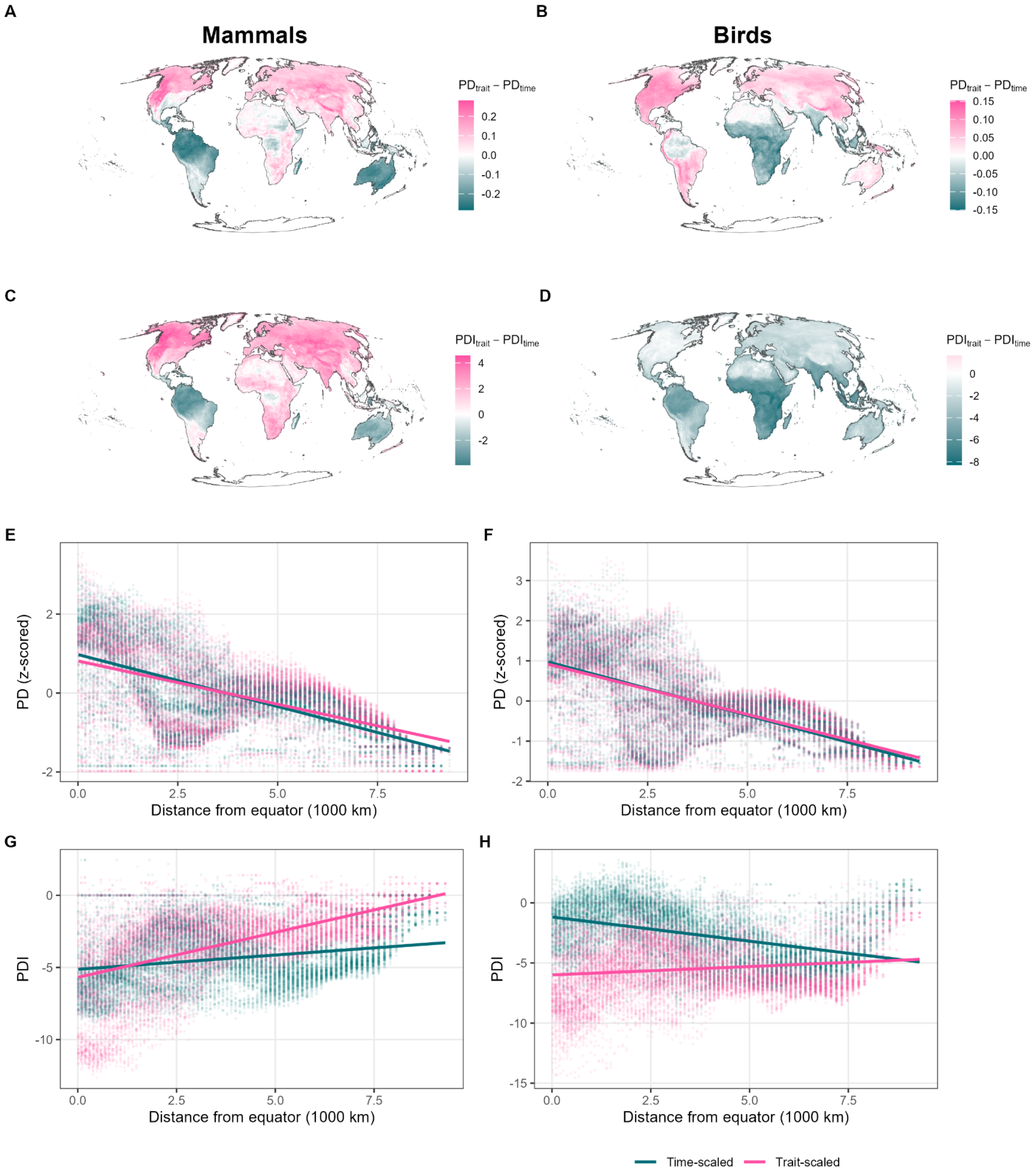

**Figure S19. Rescaling to trait evolution shifts phylogenetic diversity toward the temperate zones.**

(A to D) Difference between trait- and time-scaled diversity per 100 km cell (mean over 100 replicate trees, unique trait sets): phylogenetic diversity (PD; A mammals, B birds) and the richness-standardized index (PDI; C mammals, D birds). Pink indicates higher trait-scaled diversity, teal higher time-scaled; PD is standardized before differencing (the underlying time- and trait-scaled maps are in Supplementary Fig. S13). (E to H) The same metrics against absolute distance from the equator for time-scaled (teal) and trait-scaled (pink) trees: PD (z-scored; E, F) and PDI (G, H). In both taxa, rescaling raises diversity in the temperate zone relative to the tropics: in mammals via higher trait-scaled diversity in the temperate zone (pink, A and C), and in birds via lower trait-scaled diversity in the tropics (teal, B and D).

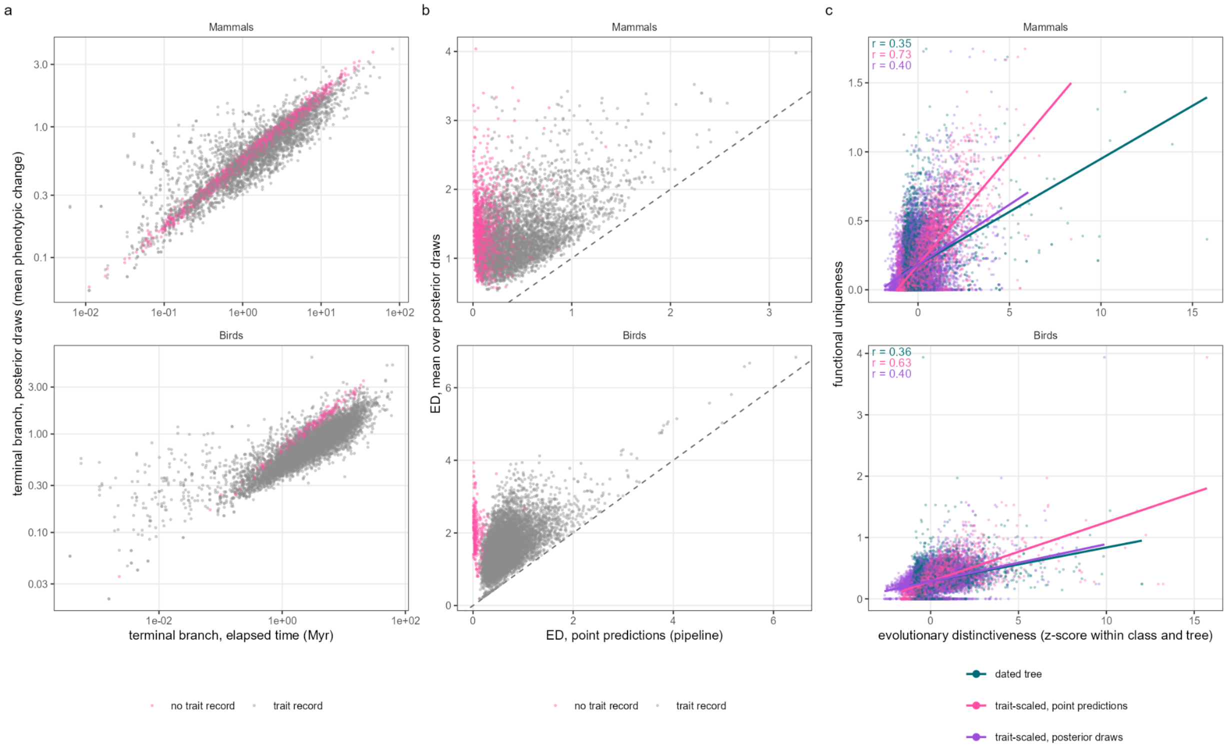



**Figure S20. Point predictions versus posterior draws for species without trait records.**

Comparison of the two ways of rescaling branches in the same framework, for the first replicate tree of mammals (upper row) and birds (lower row). (a) Terminal branch length under posterior draws (mean phenotypic change over 20 joint draws) against elapsed time, for species with a trait record (grey) and without (pink); under point predictions, used in the main analyses, every pink species has a terminal branch of zero. (b) Evolutionary distinctiveness under point predictions against its mean over draws; the dashed line is equality, and species with no trait record (pink) rise from the axis. (c) Functional uniqueness against standardized evolutionary distinctiveness on the dated tree (teal), the trait-scaled tree with point predictions (pink), and the trait-scaled tree with posterior draws (violet), with least-squares fits and Pearson correlations. Draws lengthen every uncertain branch and pull the tree toward time, and the trait-scaled tree's advantage as a guide to functional uniqueness is largely lost.

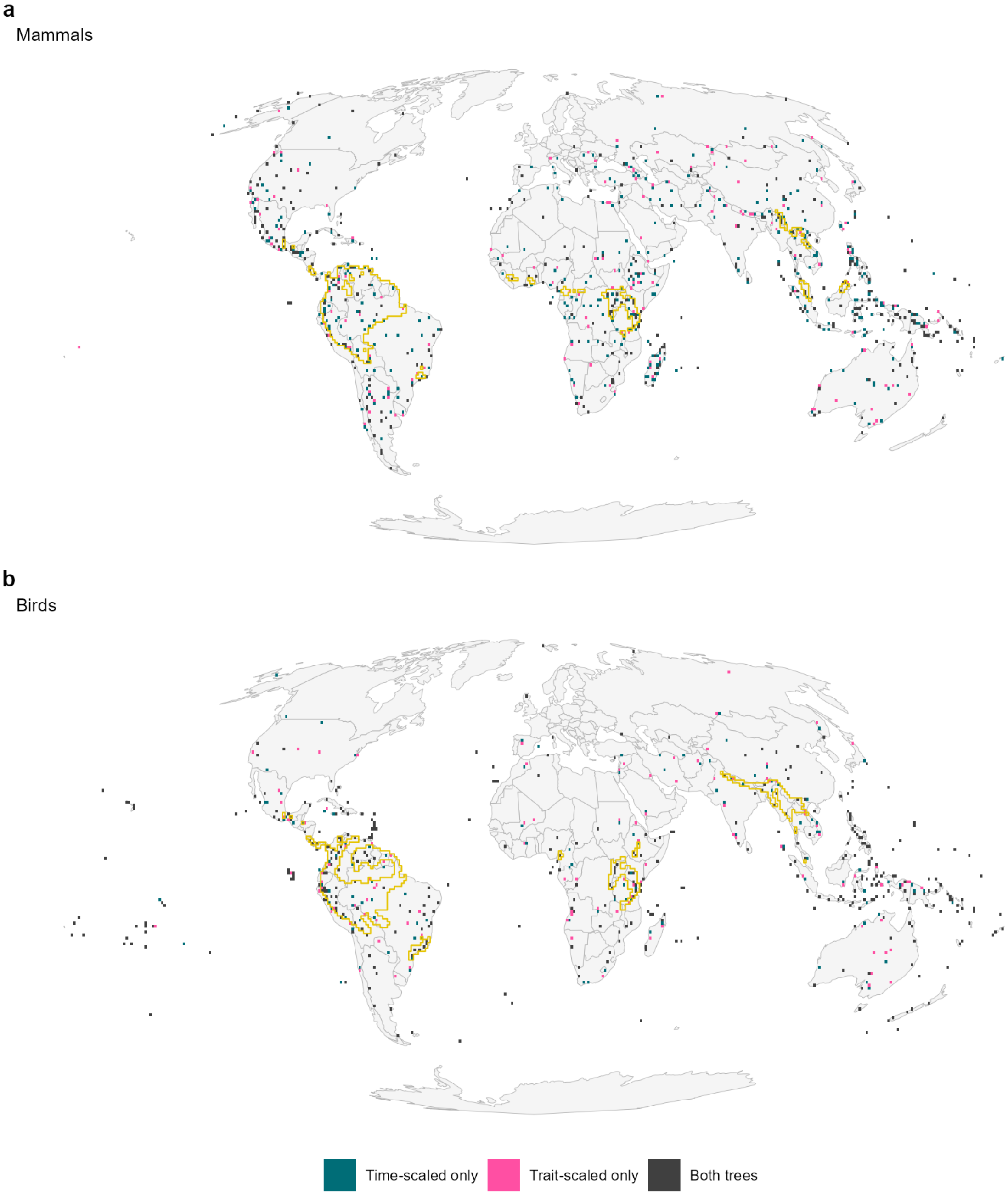


**Figure S21. The two trees prioritize largely the same places, and most of those places are not the richest cells.**

Grid cells of 100 km selected by greedy complementarity to maximize phylogenetic diversity on the time-scaled tree and on the trait-scaled tree, for mammals (a) and birds (b). Cells were added in the order of the phylogenetic diversity they contributed, only while they contributed any, up to 5 percent of land cells; selection was repeated on 10 replicate trees of each kind, and a cell counts as a priority cell for a tree if it was selected in at least half of the replicates. Dark grey cells are priority cells on both trees, pink cells only on the trait-scaled tree, and teal cells only on the time-scaled tree. Gold outlines enclose the richest 5 percent of cells by species richness. Priority cells concentrate in the tropical Andes and Central America, West and East Africa, Madagascar, Southeast Asia and the islands of the western Pacific. Of the trait-scaled priority cells, 72 percent (mammals) and 78 percent (birds) are also time-scaled priority cells (Jaccard similarity of the two sets 0.44 and 0.63), whereas only 13 percent (mammals) and 19 percent (birds) fall inside the richest 5 percent of cells. The trait-scaled tree saturates in fewer cells than the dated tree in mammals (523 against 722), because species with no trait record have a terminal branch of zero on the trait-scaled tree, so cells holding only such species add no diversity (Methods). Phylogenetic diversity is Faith’s PD; trait-scaled trees use the taxon-specific trait sets.

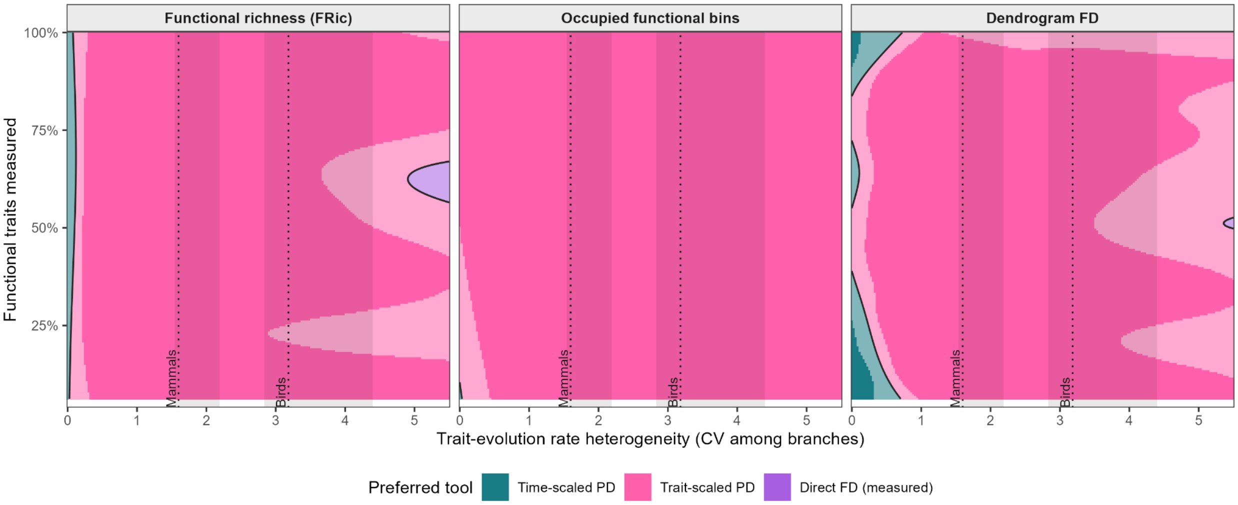


**Figure S22. The advantage of trait-scaling extends to traits the tree was never given.**

The analysis of Fig. 3 with every tool scored against the unmeasured traits only: the pool of 32 simulated traits minus the measured subset, so that neither the trait-scaled tree nor direct functional diversity can score by recovering its inputs. Colour shows the preferred tool, time-scaled phylogenetic diversity (teal), trait-scaled PD (pink), or direct functional diversity (violet), as a function of the coefficient of variation of among-branch evolutionary rates (horizontal axis) and the fraction of traits measured (vertical axis; 2 to 30 of 32 traits). Black curves are the boundaries where the leading two tools are equal (generalized additive model fits to a uniform sample of 400 simulated communities), and pale shading marks where the leading margin is within about one standard error of a tie. Vertical dotted lines and bands give the rate heterogeneity estimated for real mammals and birds, as in Fig. 3. Trait-scaled PD is preferred over 97 percent of the plane, and time-scaled PD only under near-constant rates with sparse sampling. Direct functional diversity sees none of the target and is shown only for comparability with Fig. 3; it leads only in small patches within one standard error of a tie.

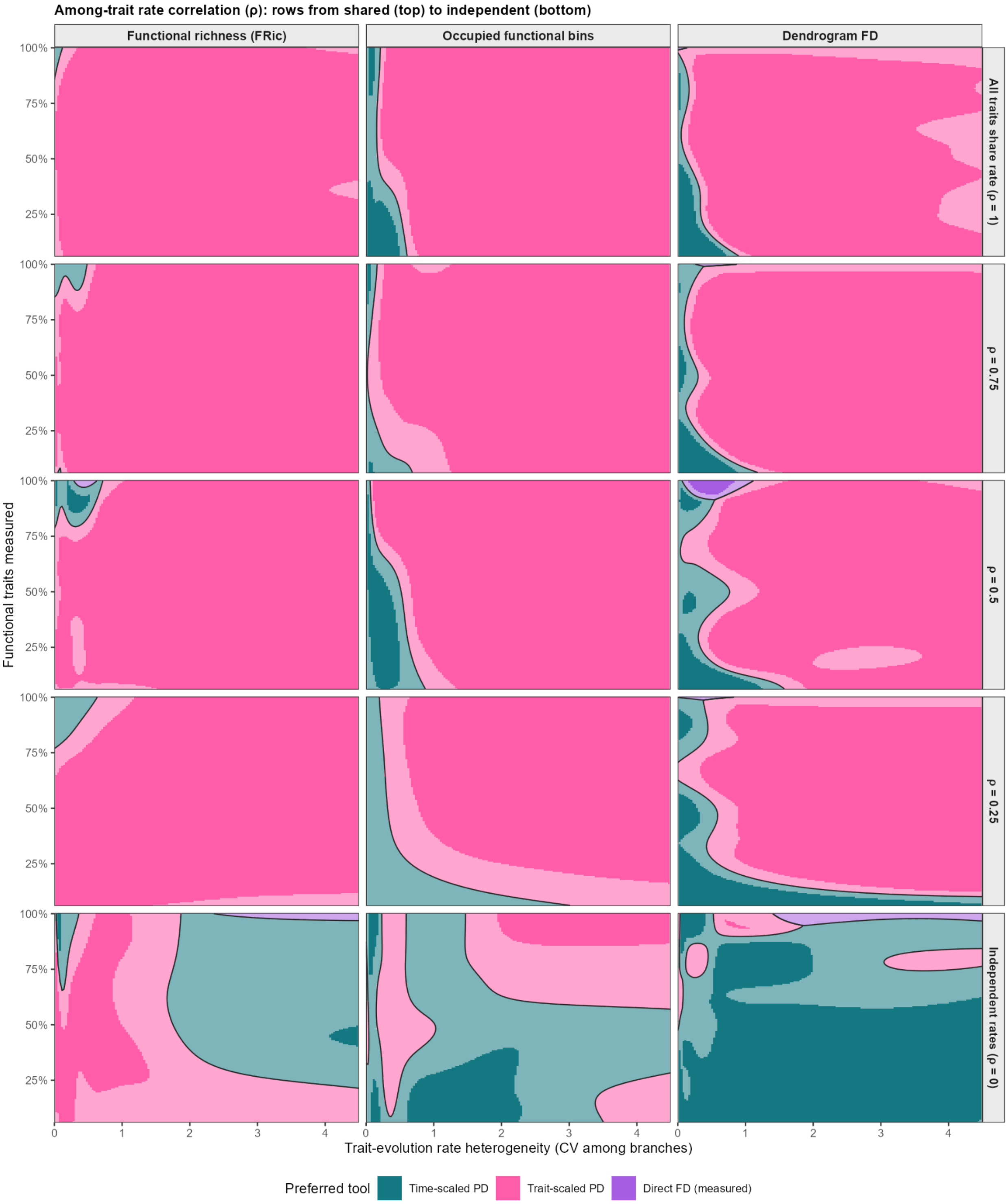


**Figure S23. The advantage on unmeasured traits persists under weak correlation in evolutionary rates among traits.**

The analysis of Supplementary Fig. S2 with every tool scored against the unmeasured traits only, as in Supplementary Fig. S22. Rows give the among-trait rate correlation (top to bottom: $\rho$

= 1, 0.75, 0.5, 0.25, and 0) and columns the functional-diversity metric; colours, axes, curves and shading are as in Supplementary Fig. S2 (generalized additive model fits to 500 simulated communities per row). Trait-scaled PD (pink) is preferred over most of the plane at every correlation above zero, including the weakest tested ($\rho = 0.25$), where time-scaled PD (teal) gains ground mainly at the lowest coverage. At $\rho = 0$ no tool is consistently preferred, because the measured traits then carry no information about the rates of the unmeasured ones. Direct functional diversity (violet) sees none of the target and is shown only for comparability. Because this design, like that of Supplementary Fig. S2, samples near-clock trees heavily, we do not report pooled shares of the plane; win rates at the rate heterogeneity of real taxa are given in Supplementary Discussion 2.

### Supplementary Tables

**Table S1. Species-level surrogacy of phylogenetic diversity for functional diversity (convex-hull FRic).**

For each taxon and trait set, the mean surrogacy across 100 replicate trees when species are selected to maximize phylogenetic diversity on the time-scaled versus the trait-scaled tree. Surrogacy is (A_PD − A_random)/(A_FD − A_random), where A is the area under the functional-diversity accumulation curve: 1 means phylogenetic prioritization captures functional diversity as efficiently as maximizing it directly, and 0 means no better than random. The final column gives the percentage of the 100 replicates in which trait-scaling outperformed time-scaling. Means for the time-scaled tree are sensitive to replicates in which a random ordering happens to capture nearly the whole convex hull, which collapses the denominator of the index (two of 100 bird shared-trait replicates); medians are 0.49 (shared) and 0.70 (unique) for birds and 0.45 and 0.08 for mammals on the time-scaled tree, and 0.99, 1.00, 0.95 and 0.91 on the trait-scaled tree (respectively).

| Taxon | Trait set | Surrogacy time | Surrogacy trait | Trait > time (%) |
| --- | --- | --- | --- | --- |
| birds | shared | 0.317 | 0.981 | 100% |
| birds | unique | 0.607 | 0.992 | 100% |
| mammals | shared | 0.391 | 0.941 | 99% |
| mammals | unique | -0.063 | 0.89 | 100% |

**Table S2. Area-level surrogacy for two functional-diversity metrics (convex-hull FRic and occupied-bin richness).**

Mean surrogacy across 100 replicate trees when 100 km grid cells are selected by complementarity to maximize phylogenetic diversity on the time-scaled versus the trait-scaled tree, with functional diversity captured measured as either convex-hull functional richness (fric) or occupied-bin richness (occbin). Curves are built from scratch (not seeded with existing reserves). The final column gives the percentage of replicates in which trait-scaling outperformed time-scaling.

| Taxon | Trait set | Metric | Surrogacy time | Surrogacy trait | Trait > time (%) |
| --- | --- | --- | --- | --- | --- |
| birds | shared | fric | 0.699 | 0.799 | **76%** |
| birds | shared | occbin | 0.833 | 0.852 | **80%** |
| birds | unique | fric | 0.948 | 0.963 | **97%** |
| birds | unique | occbin | 0.955 | 0.972 | **99%** |
| mammals | shared | fric | 0.938 | 0.944 | **63%** |
| mammals | shared | occbin | 0.777 | 0.867 | **97%** |
| mammals | unique | fric | 0.85 | 0.932 | **100%** |
| mammals | unique | occbin | 0.872 | 0.917 | **92%** |

**Table S3. Dendrogram functional-diversity surrogacy with a species-richness baseline.**

Mean surrogacy across 100 replicate trees for capturing dendrogram functional diversity (total branch length of a UPGMA trait dendrogram) when 100 km grid cells are selected by complementarity to maximize phylogenetic diversity on the time-scaled or the trait-scaled tree, or species richness. The final two columns give the percentage of replicates in which trait-scaling outperformed time-scaling and the richness baseline, respectively. Because dendrogram functional diversity is dominated by species number, the species-richness ordering matches or exceeds time-scaled prioritization and both exceed trait-scaling, identifying the apparent time-scaling advantage on this metric as a species-richness effect.

| Taxon | Trait set | Surrogacy time | Surrogacy trait | Surrogacy richness | Trait > time (%) | Trait > richness (%) |
| --- | --- | --- | --- | --- | --- | --- |
| birds | shared | 0.982 | 0.82 | **0.986** | 0% | 0% |
| birds | unique | 0.991 | 0.988 | **0.996** | 2% | 0% |
| mammals | shared | 0.971 | 0.662 | **0.977** | 0% | 0% |
| mammals | unique | 0.978 | 0.782 | **0.982** | 0% | 0% |

**Table S4. Functional-endemism surrogacy under two framings, with a species-richness baseline.**

Mean surrogacy across 100 replicate trees for capturing functional endemism when 100 km grid cells are prioritized by phylogenetic endemism on the time-scaled or trait-scaled tree, or by species richness. Two framings are shown: the hotspot framing accumulates the per-cell functional-endemism value of the selected cells, and the representation framing accumulates endemism-weighted branch representation (complementarity). The final columns give the percentage of replicates in which trait-scaling outperformed time-scaling and the richness baseline. Trait-scaling beats the richness baseline in every replicate for the hotspot framing (the conservation-relevant question of where distinctive, range-restricted function concentrates), whereas the representation framing behaves like species richness, so richness and time-scaling coincide.

| Taxon | Trait set | Framing | Time | Trait | Richness | Trait > time (%) | Trait > richness (%) |
| --- | --- | --- | --- | --- | --- | --- | --- |
| birds | shared | hotspot | **0.974** | 0.966 | 0.752 | 0% | 100% |
| birds | shared | representation | 0.971 | 0.772 | **0.975** | 0% | 0% |
| birds | unique | hotspot | 0.985 | **0.994** | 0.728 | 100% | 100% |
| birds | unique | representation | 0.973 | 0.97 | **0.977** | 3% | 0% |
| mammals | shared | hotspot | 0.941 | **0.943** | 0.716 | 67% | 100% |
| mammals | shared | representation | **0.96** | 0.578 | **0.96** | 0% | 0% |
| mammals | unique | hotspot | 0.964 | **0.977** | 0.674 | 100% | 100% |
| mammals | unique | representation | **0.964** | 0.704 | **0.964** | 0% | 0% |

**Table S5. Protected-area coverage baseline.**

The fraction of each diversity metric already contained in the current network of strictly protected areas (IUCN management categories I and II), at 100 km resolution, treating species that occur in at least one protected cell as protected. Values are means over replicate trait reconstructions and trees. Species richness and phylogenetic diversity are trait-set-invariant and so repeat across trait sets. Because a coarse cell is counted as protected even when only part of it overlaps a protected area, these fractions are upper bounds on actual protection.

| Taxon | Trait set | Metric | Mean coverage |
| --- | --- | --- | --- |
| birds | shared | Species | 0.905 |
| birds | shared | FRic | 1 |
| birds | shared | Occbin | 0.997 |
| birds | shared | PD (time) | 0.957 |
| birds | shared | PD (trait) | 0.958 |
| birds | unique | Species | 0.905 |
| birds | unique | FRic | 0.896 |
| birds | unique | Occbin | 0.962 |
| birds | unique | PD (time) | 0.957 |
| birds | unique | PD (trait) | 0.937 |

| | | | |
|---|---|---|---|
| mammals | shared | Species | 0.861 |
| mammals | shared | FRic | 0.997 |
| mammals | shared | Occbin | 1 |
| mammals | shared | PD (time) | 0.941 |
| mammals | shared | PD (trait) | 0.933 |
| mammals | unique | Species | 0.861 |
| mammals | unique | FRic | 0.966 |
| mammals | unique | Occbin | 0.987 |
| mammals | unique | PD (time) | 0.941 |
| mammals | unique | PD (trait) | 0.938 |

**Table S6. Sensitivity of occupied-bin richness surrogacy to bin resolution.**

Area-level surrogacy of time- and trait-scaled prioritization for occupied-bin richness (mammal, shared traits, from scratch), as the number of bins per trait axis is varied. At the coarsest resolution (4 bins per axis, 16 bins total) the metric saturates almost immediately and surrogacy is degenerate (the denominator approaches zero, giving unstable negative values). Trait-scaling is the better surrogate at 8, 12, and 16 bins per axis. At 24 bins per axis the time-scaled ordering scores higher in this single replicate, because the trait-scaled ordering, although it captures more bins at every area fraction up to 1 percent, leaves one of 326 occupied bins unrepresented until more than a quarter of the area is selected. The main analyses use 16 bins per axis for two-trait sets, giving a total (256 bins) comparable to the four-axis sets.

| Bins per axis | Total bins | Surrogacy time | Surrogacy trait |
|---|---|---|---|
| 4 | 16 | -7.607 | **-0.536** |
| 8 | 64 | 0.311 | **0.896** |
| 12 | 144 | 0.404 | **0.834** |
| 16 | 256 | 0.772 | **0.915** |
| 24 | 576 | **0.882** | 0.628 |

**Table S7. Robustness of dendrogram functional-diversity surrogacy to the clustering method.**

Area-level surrogacy of time-scaled, trait-scaled, and species-richness prioritization for dendrogram functional diversity (mammal, unique traits, from scratch), with the trait dendrogram built by three linkage methods. The result is unchanged across methods: the time-scaled and species-richness orderings capture dendrogram functional diversity better than the trait-scaled ordering, confirming that the species-richness confound on this metric does not depend on the clustering algorithm.

| Linkage | Surrogacy time | Surrogacy trait | Surrogacy richness |
| --- | --- | --- | --- |
| average (UPGMA) | 0.978 | 0.804 | **0.982** |
| Ward | 0.98 | 0.817 | **0.983** |
| complete | 0.978 | 0.812 | **0.982** |

**Table S8. Incomplete-traits simulation: surrogacy against the true, complete trait space.**

Surrogacy of each prioritization tool in the three-way simulation (Fig. 3; Brownian trait model), summarized by the coefficient of variation of among-branch rates. Surrogacy is the full-space functional accumulation captured relative to random (0) and the full-trait greedy ceiling (1). ‘Trait best’ and ‘Direct FD best’ give the percentage of replicates in which each tool is the single best of the three; ‘Trait gt time’ gives the percentage in which trait-scaled phylogenetic diversity outperforms time-scaled.

| Metric | Rate CV | n | Surrogacy time | Surrogacy trait | Surrogacy direct FD | Trait best pct | Direct FD best pct | Trait gt time pct |
| --- | --- | --- | --- | --- | --- | --- | --- | --- |
| FRic | < 0.25 (near-clock) | 937 | 0.091 | 0.276 | 0.307 | 39% | 55% | 91% |
| FRic | 0.25 to 1 | 353 | 0.136 | 0.391 | 0.376 | 43% | 56% | 97% |
| FRic | 1 to 3 | 202 | 0.163 | 0.651 | 0.616 | 41% | 59% | 100% |
| FRic | > 3 | 308 | 0.158 | 0.877 | 0.792 | 44% | 56% | 100% |
| Occupied bins | < 0.25 (near-clock) | 937 | 0.276 | 0.305 | -0.141 | 55% | 4% | 57% |
| Occupied bins | 0.25 to 1 | 353 | 0.27 | 0.346 | -0.116 | 65% | 5% | 68% |
| Occupied bins | 1 to 3 | 202 | 0.212 | 0.505 | 0.007 | 89% | 3% | 92% |
| Occupied bins | > 3 | 308 | 0.156 | 0.778 | 0.278 | 93% | 7% | 99% |
| Dendrogram FD | < 0.25 (near-clock) | 937 | 0.606 | 0.618 | 0.492 | 40% | 24% | 60% |
| Dendrogram FD | 0.25 to 1 | 353 | 0.583 | 0.656 | 0.522 | 58% | 24% | 80% |
| Dendrogram FD | 1 to 3 | 202 | 0.447 | 0.781 | 0.719 | 65% | 35% | 100% |
| Dendrogram FD | > 3 | 308 | 0.257 | 0.881 | 0.899 | 25% | 75% | 100% |

**Table S9. Robustness across evolutionary models.**

The same three-way surrogacy summary under alternative trait-evolution models (Supplementary Fig. S1), pooled across the sampled plane of rate heterogeneity and sampling completeness. Trait-scaled phylogenetic diversity is the better surrogate than time-scaled under every model and metric.

| Model | Metric | Surrogacy time | Surrogacy trait | Surrogacy direct FD | Trait best pct | Direct FD best pct |
|---|---|---|---|---|---|---|
| Brownian motion | FRic | 0.121 | 0.389 | **0.433** | 34% | 62% |
| Brownian motion | Occupied bins | 0.263 | **0.359** | -0.089 | 63% | 5% |
| Brownian motion | Dendrogram FD | 0.57 | **0.669** | 0.573 | 46% | 32% |
| Ornstein-Uhlenbeck | FRic | -0.005 | 0.273 | **0.382** | 33% | 64% |
| Ornstein-Uhlenbeck | Occupied bins | 0.15 | **0.271** | -0.089 | 71% | 7% |
| Ornstein-Uhlenbeck | Dendrogram FD | 0.41 | **0.551** | 0.442 | 62% | 27% |
| Early burst | FRic | 0.236 | **0.456** | 0.424 | 38% | 56% |
| Early burst | Occupied bins | 0.339 | **0.414** | -0.104 | 60% | 4% |
| Early burst | Dendrogram FD | 0.676 | **0.739** | 0.665 | 40% | 33% |
| Two-rate | FRic | 0.093 | **0.574** | 0.541 | 44% | 56% |
| Two-rate | Occupied bins | 0.199 | **0.524** | 0.121 | 91% | 7% |
| Two-rate | Dendrogram FD | 0.424 | **0.76** | 0.704 | 65% | 35% |
| Rate-as-a-trait BM | FRic | 0.076 | **0.684** | 0.634 | 44% | 56% |
| Rate-as-a-trait BM | Occupied bins | 0.152 | **0.632** | 0.238 | 91% | 4% |
| Rate-as-a-trait BM | Dendrogram FD | 0.322 | **0.819** | 0.782 | 57% | 40% |

##### Table S10. Molecular-phylogeny benchmark (mammals).

Pearson correlation of evolutionary distinctiveness with functional uniqueness, computed on time-scaled, molecular, and trait-scaled mammal phylogenies, for the shared (two-trait) and unique trait sets, over all species in the molecular tree and over the subset with fully observed (non-imputed) traits. Trait-scaled distinctiveness predicts functional uniqueness far better than either time-scaled or molecular distinctiveness, which are similar to each other; the result holds on the complete-case subset, so it does not arise from trait imputation.

| Trait set | Species subset | ED time | ED molecular | ED trait |
|---|---|---|---|---|
| shared | all species | 0.13 | 0.12 | **0.35** |

| | | | | |
|---|---|---|---|---|
| shared | complete cases | 0.12 | 0.12 | **0.36** |
| unique | all species | 0.39 | 0.33 | **0.73** |
| unique | complete cases | 0.42 | 0.41 | **0.72** |

##### Table S11. Latitudinal-gradient slopes for phylogenetic diversity and the richness-standardized index.

For each taxon and trait set, the slope of z-scored phylogenetic diversity (PD) and of the richness-standardized index (PDI) against distance from the equator (per 1000 km), computed on the time-scaled and trait-scaled trees. The time-scaled columns are trait-set-invariant (they use the dated tree) and so repeat across trait sets. Positive PDI slopes indicate diversity relatively higher toward the poles; trait-scaling shifts the gradient poleward in both taxa (Supplementary Fig. S19).

| Taxon | Trait set | PD slope time | PD slope trait | PDI slope time | PDI slope trait |
|---|---|---|---|---|---|
| birds | shared | -0.266 | -0.222 | -0.402 | 0.479 |
| birds | unique | -0.266 | -0.251 | -0.402 | 0.14 |
| mammals | shared | -0.263 | -0.193 | 0.198 | 0.764 |
| mammals | unique | -0.263 | -0.219 | 0.198 | 0.624 |

##### Table S12. Blending trait and phylogenetic distances compared with rescaling branch lengths, by trait coverage.

For each subset of measured traits, the mean correlation between each description and functional distinctiveness over the complete trait set, for mammals (1,025 species) and birds (3,000 species subsampled), over three replicate trees. Columns: the measured traits alone; the dated tree; the trait-scaled tree; and a blend of the dated tree with the measured traits, given both at a weight cross-validated within the measured traits, which is what a practitioner can do, and at the best weight available in hindsight, which no one can. Cross-validation is undefined at one measured trait, since leaving one trait out of one leaves nothing from which to rebuild the trait distances. Blending describes species distinctiveness better than either tree at every level of coverage at which it can be tuned, that is from two measured traits upward. With a single trait the weight cannot be cross-validated at all, so no blend is available to a practitioner, and the trait-scaled tree is the best description available (0.521 against 0.484 for the dated tree in mammals, 0.464 against 0.382 in birds). Against the measured traits themselves it helps only when two or three traits are in hand, and beyond that the cross-validated weight falls to zero and the blend simply becomes the traits (mammals), or the weight is chosen badly and the blend falls behind them (birds at four and five traits, where cross-validation often selects 0.125 and zero is best, costing 0.02 and 0.05). Tuning is therefore not free, and the gap between the last two columns is its price. An earlier version of this table reported the blend at a fixed weight of 0.125; that value has no principled basis, being the second point of the grid searched, and it is the best available weight in 70 percent of mammal subsets, so it acted as an oracle while the two trees have no free parameter at all.

| Taxon | Traits measured | Subsets | Measured traits | Dated tree | Trait-scaled tree | Blend, cross-validated weight | Blend, best weight |
| --- | --- | --- | --- | --- | --- | --- | --- |
| mammals | 1 | 24 | 0.231 | 0.484 | **0.521** | n/a | 0.658 |
| mammals | 2 | 84 | 0.512 | 0.484 | 0.602 | **0.656** | 0.754 |
| mammals | 3 | 168 | 0.705 | 0.484 | 0.644 | **0.742** | 0.818 |
| mammals | 4 | 210 | 0.817 | 0.484 | 0.670 | **0.818** | 0.866 |
| mammals | 5 | 168 | **0.887** | 0.484 | 0.689 | 0.887 | 0.903 |
| mammals | 6 | 84 | **0.934** | 0.484 | 0.702 | 0.934 | 0.936 |
| mammals | 7 | 24 | **0.970** | 0.484 | 0.712 | 0.970 | 0.970 |
| mammals | 8 | 3 | **1.000** | 0.484 | 0.720 | 1.000 | 1.000 |
| birds | 1 | 21 | 0.212 | 0.382 | **0.464** | n/a | 0.518 |
| birds | 2 | 63 | 0.452 | 0.382 | 0.539 | **0.551** | 0.607 |
| birds | 3 | 105 | 0.608 | 0.382 | 0.576 | **0.643** | 0.665 |
| birds | 4 | 105 | **0.735** | 0.382 | 0.600 | 0.713 | 0.737 |
| birds | 5 | 63 | **0.838** | 0.382 | 0.617 | 0.793 | 0.838 |
| birds | 6 | 21 | **0.924** | 0.382 | 0.630 | 0.924 | 0.924 |
| birds | 7 | 3 | **1.000** | 0.382 | 0.641 | 1.000 | 1.000 |

**Table S13. The blend’s exponent barely matters, its weight does, and cross-validation recovers the weight well only when the target is the traits in hand.**

(a) Cadotte et al. (2013) define the functional-phylogenetic distance as a p-norm with $p = 2$ by convention. Rows compare $p = 1$, a linear mixture, with $p = 2$, at the best available mixing weight and at a weight cross-validated within the measured traits, for real mammals. Using $p = 2$ makes the blend slightly weaker than $p = 1$ (0.830 against 0.855), so the linear mixture used elsewhere in these analyses is if anything generous to the blend, and the comparison with rescaling is unchanged either way. Cross-validating against distance structures across all pairs lands closer to the best weight than cross-validating against nearest-neighbour distinctiveness, within 0.125 of it in 93 percent of subsets rather than 82 percent of them, although the latter scores marginally higher on average (0.814 against 0.804 at $p = 1$), so the former is used throughout. (b) How close the cross-validated weight lands, on real mammals and in simulation. On real data the target is the measured traits themselves and the estimate lands within 0.125 of the best weight in 93 percent of the subsets tested, at a cost of six percent of the best weight’s performance. In simulation, where the target includes traits that were never measured, the estimate is systematically too high and the cost roughly doubles. The reason is structural: cross-validation can only ask which weight best reproduces a held-out measured trait, and a tree rescaled by the measured traits reproduces measured traits well, so the criterion rewards leaning on it, whereas recovering the unmeasured remainder of trait space calls for a smaller weight. Blends therefore perform less well in Fig. 4 than an oracle weight would suggest, and that gap is a property of the method under partial trait coverage rather than of the figure.

(a) Real mammals: the exponent and the fold criterion. Values are the mean correlation between each criterion’s nearest-neighbour distinctiveness and functional uniqueness over all eight traits.

| p-norm | rescaled tree | blend, best weight | blend, weight cross-validated on nearest-neighbour uniqueness | blend, weight cross-validated on distance structure |
| --- | --- | --- | --- | --- |
| $p = 1$ | 0.687 | 0.855 | 0.814 | 0.804 |
| $p = 2$ | 0.687 | 0.830 | 0.796 | 0.791 |

(b) How close the cross-validated weight lands ($p = 2$, distance-structure criterion). Shortfall is the mean loss relative to the best available weight, as a percentage of that weight’s performance.

| data, and what the target contains | blend component | median weight, cross-validated | median weight, best available | within 0.125 of the best | shortfall |
| --- | --- | --- | --- | --- | --- |
| real mammals, target is the 8 measured traits | dated tree | 0.000 | 0.125 | 93% | 6.2% |
| simulation, target is a 16-trait pool | dated tree | 0.250 | 0.125 | 52% | 11.7% |
| simulation, target is a 16-trait pool | trait-scaled tree | 0.875 | 0.125 | 9% | 10.7% |

##### Table S14. For selecting areas on real ranges, blending and rescaling are close, and both beat a dated tree.

Area-level surrogacy for functional diversity when 100 km grid cells are selected by complementarity, for mammals scored on the taxon-specific trait set, over 10 replicate trees. Cells were ordered to maximize phylogenetic diversity on the dated tree, on the trait-scaled tree, or on a UPGMA tree built from a blend of the trait-scaled tree’s distances with the measured trait distances at a mixing weight of 0.25. Surrogacy is scaled so that one means the criterion captures as much of the target metric as maximizing that metric directly, and zero means no better than selecting cells at random.

| metric | dated tree | trait-scaled | blend | trait-scaled ahead of blend | trait-scaled ahead of dated |
| --- | --- | --- | --- | --- | --- |
| convex-hull richness | 0.860 | 0.937 | 0.928 | 70% of replicates | 100% of replicates |
| occupied-bin richness | 0.898 | 0.904 | 0.950 | 30% of replicates | 80% of replicates |

The two combining routes are close but not identical: rescaling is ahead for convex-hull richness (by 0.009, in seven of ten replicates) and blending for occupied-bin richness (by 0.046, in seven of ten). The occupied-bin difference is driven by one replicate in which the trait-scaled ordering scored 0.51: that tree captured 101 of the 102 occupied bins and then stopped adding cells, because every branch carrying phenotypic change was already represented, so the remaining cells were appended in an arbitrary order and the cell holding the last bin, occupied only by species without trait records, was never reached (median trait-scaled surrogacy 0.947). A blended tree carries trait distances for every species and does not saturate in this way (Supplementary Methods, "Species without trait records"). Both routes exceed the dated tree, by 0.01 to 0.08 on the means. The simulated spatial comparison agrees once its blend is tuned the same way. Scored at a single fixed weight of 0.25 the simulated blend held a small edge that did not reproduce on real ranges, in 56 percent of simulated landscapes; with the weight cross-validated within the measured traits, as here and throughout, the two routes are a dead heat in simulation as well, the blend ahead in 48 percent of landscapes by a mean margin of 0.0002. Which tree the blend is built on makes no difference either, the trait-scaled component being ahead in 55 percent of landscapes against 53 percent at the fixed weight.

##### Table S15. The 100 most evolutionarily distinct mammals and birds on the dated and the trait-scaled phylogeny.

Species are ranked within each class by evolutionary distinctiveness (fair proportion), computed on all species of the full imputed phylogeny (5,726 mammals, 10,048 birds). Rankings on the trait-scaled phylogeny are averaged over 20 replicate imputations of the taxon-specific trait set; the dated phylogeny is the consensus tree used throughout. Each row gives the species holding that rank on each tree, so the columns are two separate lists rather than a comparison of the same species. Asterisks mark species in the top 100 on both trees (29 mammals and 21 birds).

The dated tree rewards long isolation and so lists relict lineages, whereas the trait-scaled tree rewards the amount of phenotypic change inferred along a lineage and so lists species with unusual phenotypes, including close relatives that share a long stem, such as the kiwi. Table 1 shows the first ten rows of each class. Each species' distinctiveness on both trees, its rank change, and its functional uniqueness are available in the source data (tables/TableS15_top100.csv in the code repository).

| Taxon | Rank | Dated phylogeny | Trait-scaled phylogeny |
| --- | --- | --- | --- |
| Mammals | 1 | *Orycteropus afer** | *Orycteropus afer** |
| Mammals | 2 | *Ornithorhynchus anatinus* | *Tarsipes rostratus** |
| Mammals | 3 | *Dromiciops gliroides** | *Talpa altaica* |
| Mammals | 4 | *Tachyglossus aculeatus* | *Ochotona koslowi* |
| Mammals | 5 | *Zaglossus bartoni* | *Elephas maximus** |
| Mammals | 6 | *Zaglossus bruijnii* | *Heterocephalus glaber** |
| Mammals | 7 | *Zaglossus attenboroughi* | *Loxodonta cyclotis** |
| Mammals | 8 | *Cyclopes didactylus** | *Loxodonta africana** |
| Mammals | 9 | *Ptilocercus lowii** | *Cyclopes didactylus** |
| Mammals | 10 | *Laonastes aenigmamus* | *Myocastor coypus* |
| Mammals | 11 | *Solenodon paradoxus* | *Hypogeomys antimena* |
| Mammals | 12 | *Atopogale cubana* | *Mellivora capensis* |
| Mammals | 13 | *Daubentonia madagascariensis* | *Tenrec ecaudatus** |
| Mammals | 14 | *Potamogale velox* | *Sigmodon alstoni* |
| Mammals | 15 | *Geogale aurita* | *Capromys pilorides* |
| Mammals | 16 | *Anathana ellioti* | *Geocapromys brownii* |
| Mammals | 17 | *Cynocephalus volans* | *Sarcophilus harrisii* |
| Mammals | 18 | *Galeopterus variegatus* | *Ammodorcas clarkei* |
| Mammals | 19 | *Platacanthomys lasiurus* | *Desmana moschata** |
| Mammals | 20 | *Typhlomys cinereus* | *Ondatra zibethicus* |
| Mammals | 21 | *Tarsipes rostratus** | *Microdipodops pallidus* |
| Mammals | 22 | *Hylomys megalotis* | *Acrobates pygmaeus** |
| Mammals | 23 | *Aplodontia rufa* | *Myrmecophaga tridactyla** |
| Mammals | 24 | *Craseonycteris thonglongyai** | *Giraffa camelopardalis* |
| Mammals | 25 | *Phascolarctos cinereus* | *Vormela peregusna* |
| Mammals | 26 | *Myrmecobius fasciatus** | *Distoechurus pennatus** |
| Mammals | 27 | *Notoryctes caurinus* | *Ochotona cansus* |
| Mammals | 28 | *Notoryctes typhlops* | *Sciurillus pusillus** |
| Mammals | 29 | *Myrmecophaga tridactyla** | *Lophiomys imhausi** |
| Mammals | 30 | *Mystacina tuberculata* | *Castor fiber** |
| Mammals | 31 | *Hyladelphys kalinowskii* | *Ochotona pusilla* |

| | | | |
|---|---|---|---|
| Mammals | 32 | *Glironia venusta* | *Hippopotamus amphibius** |
| Mammals | 33 | *Macrotis lagotis* | *Castor canadensis** |
| Mammals | 34 | *Acrobates pygmaeus** | *Gerbilliscus brantsii* |
| Mammals | 35 | *Distoechurus pennatus** | *Graphiurus lorraineus* |
| Mammals | 36 | *Burramys parvus** | *Syncerus caffer* |
| Mammals | 37 | *Lophiomys imhausi** | *Euchoreutes naso* |
| Mammals | 38 | *Tenrec ecaudatus** | *Cryptoprocta ferox* |
| Mammals | 39 | *Sciurillus pusillus** | *Zelotomys hildegardeae* |
| Mammals | 40 | *Micropotamogale lamottei* | *Ursus thibetanus* |
| Mammals | 41 | *Micropotamogale ruwenzorii* | *Geocapromys ingrahami* |
| Mammals | 42 | *Tamandua mexicana* | *Ochotona dauurica* |
| Mammals | 43 | *Tamandua tetradactyla* | *Martes flavigula* |
| Mammals | 44 | *Hypsiprymnodon moschatus* | *Choloepus hoffmanni** |
| Mammals | 45 | *Elephas maximus** | *Priodontes maximus** |
| Mammals | 46 | *Heterocephalus glaber** | *Myosciurus pumilio* |
| Mammals | 47 | *Bradypus torquatus* | *Ptilocercus lowii** |
| Mammals | 48 | *Dendrogale murina* | *Ursus americanus* |
| Mammals | 49 | *Tlacuatzin canescens* | *Alticola semicanus* |
| Mammals | 50 | *Loxodonta africana** | *Choloepus didactylus** |
| Mammals | 51 | *Loxodonta cyclotis** | *Cephalophus zebra* |
| Mammals | 52 | *Nesogale dobsoni* | *Indri indri* |
| Mammals | 53 | *Petromus typicus** | *Aproteles bulmerae* |
| Mammals | 54 | *Choloepus didactylus** | *Neurotrichus gibbsii** |
| Mammals | 55 | *Choloepus hoffmanni** | *Ochotona forresti* |
| Mammals | 56 | *Condylura cristata* | *Alticola strelzowi* |
| Mammals | 57 | *Castor canadensis** | *Melomys obiensis* |
| Mammals | 58 | *Castor fiber** | *Phalanger gymnotis* |
| Mammals | 59 | *Neotetracus sinensis* | *Microtus xanthognathus* |
| Mammals | 60 | *Lavia frons* | *Ratufa indica* |
| Mammals | 61 | *Oryzorictes hova* | *Georychus capensis* |
| Mammals | 62 | *Oryzorictes tetradactylus* | *Gerbilliscus afra* |
| Mammals | 63 | *Nandinia binotata* | *Ochotona rufescens* |
| Mammals | 64 | *Rhynchocyon chrysopygus* | *Pseudomys hermannsburgensis* |
| Mammals | 65 | *Macroscelides micus* | *Monodelphis dimidiata* |
| Mammals | 66 | *Elephantulus edwardii* | *Neotoma cinerea* |
| Mammals | 67 | *Calyptophractus retusus* | *Mysateles prehensilis* |
| Mammals | 68 | *Chlamyphorus truncatus** | *Salpingotulus michaelis* |
| Mammals | 69 | *Lestoros inca* | *Felis nigripes* |

| | | | |
|---|---|---|---|
| Mammals | 70 | *Rhyncholestes raphanurus* | *Potos flavus* |
| Mammals | 71 | *Nesogale talazaci* | *Dicrostonyx hudsonius* |
| Mammals | 72 | *Eremitalpa granti* | *Epomophorus wahlbergi* |
| Mammals | 73 | *Neurotrichus gibbsii** | *Pteronura brasiliensis* |
| Mammals | 74 | *Elephantulus myurus* | *Zapus hudsonius* |
| Mammals | 75 | *Heterohyrax brucei* | *Petromus typicus** |
| Mammals | 76 | *Procavia capensis* | *Dipus sagitta* |
| Mammals | 77 | *Gymnobelideus leadbeateri* | *Myrmecobius fasciatus** |
| Mammals | 78 | *Neohylomys hainanensis* | *Gerbillus pusillus* |
| Mammals | 79 | *Choeropsis liberiensis* | *Ochotona rutila* |
| Mammals | 80 | *Hippopotamus amphibius** | *Craseonycteris thonglongyai** |
| Mammals | 81 | *Camelus ferus* | *Suncus zeylanicus* |
| Mammals | 82 | *Bradypus pygmaeus* | *Brachylagus idahoensis* |
| Mammals | 83 | *Solisorex pearsoni* | *Dinaromys bogdanovi* |
| Mammals | 84 | *Dinomys branickii** | *Neofiber alleni* |
| Mammals | 85 | *Bradypus tridactylus* | *Monodelphis domestica* |
| Mammals | 86 | *Scapanulus oweni* | *Anomalurus pelii* |
| Mammals | 87 | *Scaptonyx fusicaudus* | *Burramys parvus** |
| Mammals | 88 | *Bradypus variegatus* | *Pipistrellus collinus* |
| Mammals | 89 | *Cercartetus caudatus* | *Pseudomys bolami* |
| Mammals | 90 | *Priodontes maximus** | *Idionycteris phyllotis* |
| Mammals | 91 | *Rhynchocyon petersi* | *Chlamyphorus truncatus** |
| Mammals | 92 | *Ailurus fulgens* | *Micromys minutus* |
| Mammals | 93 | *Desmana moschata** | *Marmosa mexicana* |
| Mammals | 94 | *Galemys pyrenaicus* | *Crocuta crocuta* |
| Mammals | 95 | *Hemicentetes nigriceps* | *Zelotomys woosnami* |
| Mammals | 96 | *Hemicentetes semispinosus* | *Helarctos malayanus* |
| Mammals | 97 | *Chaetomys subspinosus* | *Ichneumia albicauda* |
| Mammals | 98 | *Dendrohyrax validus* | *Dinomys branickii** |
| Mammals | 99 | *Dendrohyrax dorsalis* | *Poecilogale albinucha* |
| Mammals | 100 | *Petrodromus tetradactylus* | *Dromiciops gliroides** |
| Birds | 1 | *Struthio camelus** | *Atlantisia rogersi* |
| Birds | 2 | *Struthio molybdophanes** | *Struthio camelus** |
| Birds | 3 | *Opisthocomus hoazin** | *Struthio molybdophanes** |
| Birds | 4 | *Leptosomus discolor* | *Apteryx owenii* |
| Birds | 5 | *Anseranas semipalmata* | *Dromaius novaehollandiae** |
| Birds | 6 | *Steatornis caripensis* | *Sagittarius serpentarius** |
| Birds | 7 | *Sagittarius serpentarius** | *Apteryx haastii* |
| Birds | 8 | *Urocolius macrourus* | *Balaeniceps rex** |

| | | | |
|---|---|---|---|
| Birds | 9 | *Eurypyga helias* | *Apteryx rowi* |
| Birds | 10 | *Rhynochetos jubatus** | *Apteryx mantelli* |
| Birds | 11 | *Scopus umbretta** | *Apteryx australis* |
| Birds | 12 | *Balaeniceps rex** | *Menura novaehollandiae* |
| Birds | 13 | *Batrachostomus hodgsoni* | *Rhea americana** |
| Birds | 14 | *Pluvianus aegyptius* | *Rhea pennata** |
| Birds | 15 | *Rigidipenna inexpectata* | *Casuarius casuarius* |
| Birds | 16 | *Pandion haliaetus* | *Rallicula leucospila* |
| Birds | 17 | *Cariama cristata** | *Gymnomyza aubryana* |
| Birds | 18 | *Chunga burmeisteri** | *Scythrops novaehollandiae* |
| Birds | 19 | *Rhinortha chlorophaea* | *Megacrex inepta* |
| Birds | 20 | *Colius leucocephalus* | *Casuarius bennetti* |
| Birds | 21 | *Gactornis enarratus* | *Casuarius unappendiculatus* |
| Birds | 22 | *Phyllaemulor bracteatus** | *Scopus umbretta** |
| Birds | 23 | *Mesembrinibis cayennensis* | *Menura alberti* |
| Birds | 24 | *Tapera naevia* | *Macgregoria pulchra* |
| Birds | 25 | *Morococcyx erythropygus* | *Porphyrio hochstetteri* |
| Birds | 26 | *Gavia stellata* | *Cariama cristata** |
| Birds | 27 | *Cochlearius cochlearius* | *Macropsalis forcipata* |
| Birds | 28 | *Apalharpactes mackloti* | *Gallirallus wallacii* |
| Birds | 29 | *Apalharpactes reinwardtii* | *Xenicus gilviventris** |
| Birds | 30 | *Rhea americana** | *Acanthisitta chloris** |
| Birds | 31 | *Rhea pennata** | *Dromas ardeola** |
| Birds | 32 | *Guira guira* | *Aramidopsis plateni* |
| Birds | 33 | *Nyctibius aethereus* | *Probosciger aterrimus* |
| Birds | 34 | *Batrachostomus auritus* | *Anodorhynchus hyacinthinus* |
| Birds | 35 | *Batrachostomus harterti* | *Pithecophaga jefferyi* |
| Birds | 36 | *Tinamotis ingoufi* | *Eupetes macrocerus* |
| Birds | 37 | *Tinamotis pentlandii* | *Patagona gigas* |
| Birds | 38 | *Agamia agami* | *Berenicornis comatus* |
| Birds | 39 | *Lyncornis macrotis* | *Ophrysia superciliosa* |
| Birds | 40 | *Lyncornis temminckii* | *Pluvianellus socialis* |
| Birds | 41 | *Anhima cornuta* | *Chunga burmeisteri** |
| Birds | 42 | *Tigriornis leucolopha* | *Opisthocomus hoazin** |
| Birds | 43 | *Dromaius novaehollandiae** | *Elachura formosa* |
| Birds | 44 | *Margarobyas lawrencii* | *Callaeas wilsoni* |
| Birds | 45 | *Monias benschi* | *Gypaetus barbatus* |
| Birds | 46 | *Oreopholus ruficollis* | *Sylvietta denti* |
| Birds | 47 | *Colius castanotus* | *Gampsonyx swainsonii* |
| Birds | 48 | *Anhinga anhinga* | *Corcorax melanorhamphos* |
| Birds | 49 | *Batrachostomus stellatus* | *Batara cinerea* |
| Birds | 50 | *Bartramia longicauda* | *Laterallus spilonota* |

| | | | |
|---|---|---|---|
| Birds | 51 | *Urocolius indicus* | *Carpococcyx renauldi* |
| Birds | 52 | *Cercibis oxycerca* | *Ortyxelos meiffrenii** |
| Birds | 53 | *Ortyxelos meiffrenii** | *Plectropterus gambensis* |
| Birds | 54 | *Aramus guarauna** | *Ensifera ensifera* |
| Birds | 55 | *Crypturellus obsoletus* | *Euryceros prevostii* |
| Birds | 56 | *Strigops habroptila** | *Pityriasis gymnocephala* |
| Birds | 57 | *Menelikornis leucotis* | *Phyllaemulor bracteatus** |
| Birds | 58 | *Batrachostomus moniliger* | *Poliolimnas cinereus* |
| Birds | 59 | *Pedionomus torquatus** | *Rhynochetos jubatus** |
| Birds | 60 | *Corythaeola cristata* | *Taoniscus nanus* |
| Birds | 61 | *Zebrilus undulatus** | *Harpia harpyja* |
| Birds | 62 | *Pachycoccyx audeberti* | *Harpyopsis novaeguineae* |
| Birds | 63 | *Aegotheles savesi* | *Gallinula silvestris* |
| Birds | 64 | *Crypturellus berlepschi* | *Gubernetes yetapa* |
| Birds | 65 | *Acanthisitta chloris** | *Tribonyx mortierii* |
| Birds | 66 | *Xenicus gilviventris** | *Ixobrychus exilis* |
| Birds | 67 | *Chauna chavaria* | *Epimachus meyeri* |
| Birds | 68 | *Chauna torquata* | *Aramus guarauna** |
| Birds | 69 | *Streptoprocne rutila* | *Entomyzon cyanotis* |
| Birds | 70 | *Nothocercus julius* | *Heliopais personatus* |
| Birds | 71 | *Crotophaga major* | *Picathartes gymnocephalus* |
| Birds | 72 | *Upupa marginata* | *Uropsalis lyra* |
| Birds | 73 | *Upupa epops* | *Melampitta lugubris* |
| Birds | 74 | *Tyto prigoginei* | *Cicinnurus regius* |
| Birds | 75 | *Gallirex johnstoni* | *Epimachus fastosus* |
| Birds | 76 | *Gallirex porphyreolophus* | *Paradigalla brevicauda* |
| Birds | 77 | *Eudromia elegans* | *Motacilla bocagii* |
| Birds | 78 | *Eudromia formosa* | *Malia grata* |
| Birds | 79 | *Eudromias morinellus* | *Ifrita kowaldi* |
| Birds | 80 | *Dromococcyx pavoninus* | *Pedionomus torquatus** |
| Birds | 81 | *Dromococcyx phasianellus* | *Atrichornis rufescens* |
| Birds | 82 | *Lophotibis cristata* | *Strigops habroptila** |
| Birds | 83 | *Podica senegalensis* | *Promerops cafer* |
| Birds | 84 | *Jacamerops aureus* | *Laterallus jamaicensis* |
| Birds | 85 | *Colius colius* | *Riparia chinensis* |
| Birds | 86 | *Colius striatus* | *Nymphicus hollandicus* |
| Birds | 87 | *Macrocephalon maleo* | *Amalocichla sclateriana* |
| Birds | 88 | *Dromas ardeola** | *Verreauxia africana* |
| Birds | 89 | *Hemiprocne comata* | *Meleagris gallopavo* |
| Birds | 90 | *Hemiprocne coronata* | *Grallina cyanoleuca* |
| Birds | 91 | *Hemiprocne longipennis* | *Uropelia campestris* |
| Birds | 92 | *Hemiprocne mystacea* | *Zebrilus undulatus** |

| | | | |
|---|---|---|---|
| Birds | 93 | *Heterotetrax rueppelii* | *Anodorhynchus leari* |
| Birds | 94 | *Heterotetrax vigorsii* | *Chloroceryle aenea* |
| Birds | 95 | *Tigrisoma lineatum* | *Gallirallus insignis* |
| Birds | 96 | *Nyctibius grandis* | *Bucorvus abyssinicus* |
| Birds | 97 | *Nothura boraquira* | *Grammatoptila striata* |
| Birds | 98 | *Crypturellus variegatus* | *Anthracoceros malayanus* |
| Birds | 99 | *Eudynamys scolopaceus* | *Psittrichas fulgidus* |
| Birds | 100 | *Microdynamis parva* | *Coracopsis vasa* |

##### Table S16. Surrogacy of maximum-phylogenetic-diversity sets for functional diversity on the data of Mazel et al. (2018), with dated and trait-scaled branch lengths.

Each row summarizes 15 maximum-diversity sets (three per tree on five trees). SAI is the surrogacy index of Mazel et al. (2018), one when phylogeny captures functional diversity as well as maximizing it directly and zero when it does no better than random, given as the mean and standard deviation over sets. Unreliability is the percentage of random species sets with more functional diversity than the maximum-diversity set, averaged over selection fractions. FD at 10 and 30 percent is the functional richness of the maximum-diversity set as a fraction of that of all species. Trait-scaled trees use only the continuous EltonTraits axes named, so no trait outside their dataset enters. Mammals use four principal-coordinate axes, birds six (Supplementary Methods).

| Taxon | Branch lengths | N trees | N sets | SAI mean | SAI sd | Unreliable pct | FD at 10 pct | FD at 30 pct |
|---|---|---|---|---|---|---|---|---|
| Mammals | dated (Mazel et al.) | 5 | 15 | 0.52 | 0.08 | 10.5 | 0.83 | 0.96 |
| Mammals | trait-scaled: body mass | 5 | 15 | 0.33 | 0.09 | 24.6 | 0.84 | 0.94 |
| Mammals | trait-scaled: body mass + diet | 5 | 15 | 0.72 | 0.04 | 6.8 | 0.86 | 0.98 |
| Birds | dated (Mazel et al.) | 5 | 15 | 0.37 | 0.06 | 13.4 | 0.56 | 0.78 |
| Birds | trait-scaled: body mass | 5 | 15 | 0.51 | 0.01 | 5.4 | 0.6 | 0.83 |
| Birds | trait-scaled: body mass + diet | 5 | 15 | 0.48 | 0.01 | 6.7 | 0.65 | 0.83 |
| Birds | trait-scaled: body mass + diet + foraging stratum | 5 | 15 | 0.58 | 0 | 6.6 | 0.7 | 0.88 |

##### Table S17. Prediction of held-out trait axes in the trait-coverage experiment.

For every subset of k measured traits, each description was scored by its Pearson correlation with functional uniqueness computed only on the traits held out of the rescaling. Values are means across subsets and replicate trees (10 mammal, 3 bird), for species with complete trait records (1,025 mammals, 9,737 birds). The last two columns give the percentage of subsets in which the trait-scaled tree exceeded the measured traits and the time-scaled tree, respectively. Full coverage is omitted because no traits remain to hold out.

| Class | Traits measured (k) | Traits held out | Sub sets | Trait-scaled tree | Measured traits | Time-scaled tree | Square-root time-scaled tree | Trait-scaled beats measured traits (%) | Trait-scaled beats time-scaled (%) |
| --- | --- | --- | --- | --- | --- | --- | --- | --- | --- |
| Birds | 1 | 6 | 7 | 0.29 | 0.08 | **0.35** | 0.33 | **100** | 10 |
| Birds | 2 | 5 | 21 | 0.31 | 0.24 | **0.33** | 0.32 | **100** | 46 |
| Birds | 3 | 4 | 35 | 0.3 | **0.32** | 0.29 | 0.28 | 7 | **56** |
| Birds | 4 | 3 | 35 | 0.27 | **0.32** | 0.24 | 0.24 | 0 | **73** |
| Birds | 5 | 2 | 21 | 0.21 | **0.24** | 0.17 | 0.16 | 13 | **97** |
| Birds | 6 | 1 | 7 | **0.09** | 0.08 | 0.06 | 0.05 | 38 | **81** |
| Mammals | 1 | 7 | 8 | 0.39 | 0.19 | 0.43 | **0.47** | **100** | 38 |
| Mammals | 2 | 6 | 28 | 0.44 | 0.38 | 0.42 | **0.46** | 74 | **71** |
| Mammals | 3 | 5 | 56 | 0.46 | **0.51** | 0.39 | 0.43 | 18 | **93** |
| Mammals | 4 | 4 | 70 | 0.45 | **0.55** | 0.36 | 0.39 | 0 | **97** |
| Mammals | 5 | 3 | 56 | 0.41 | **0.51** | 0.3 | 0.33 | 0 | **99** |
| Mammals | 6 | 2 | 28 | 0.3 | **0.38** | 0.22 | 0.24 | 3 | **97** |
| Mammals | 7 | 1 | 8 | 0.16 | **0.19** | 0.1 | 0.12 | 14 | **88** |

#### Table S18. Sources and licences of the images in Figure 6.

Each row is one image in Fig. 6c (mammals) or Fig. 6d (birds), with its position in the panel, the author as recorded at the source, the licence, and the source page on Wikimedia Commons or iNaturalist. Every image is in the public domain or under a Creative Commons Attribution (CC BY) or CC0 licence; none carries a share-alike, non-commercial or no-derivatives condition. Two are illustrations (*Atlantisia rogersi* and *Apteryx owenii*) and the rest are photographs. Images were cropped to a square and resized, except that of *Atlantisia rogersi*, which was padded to a square; no other changes were made. Three example species in Fig. 6c (*Alticola strelzowi, Melomys obiensis and Dicrostonyx hudsonius*) are shown without an image because no suitable one was available under these licences.

| Panel | Species | Common name | Position | Author | Licence | Source |
| --- | --- | --- | --- | --- | --- | --- |
| c | *Talpa altaica* | Siberian mole | top row | Tarbosaurus 78 | CC BY 4.0 | https://commons.wikimedia.org/wiki/File%3A%D0%A1%D0%B8%D0%B1%D0%B8%D1%80%D1%81%D0%BA%D0%B8%D0%B9%20%D0%BA%D1%80%D0%BE%D1%82.jpg |
| c | *Tarsipes rostratus* | honey possum | right column | Simon Colenutt | CC BY 4.0 | https://commons.wikimedia.org/wiki/File%3ATarsipes_rostratus_325231884.jpg |
| c | *Dromiciops gliroides* | monito del monte | right column | Pablo Silva | CC BY 4.0 | https://commons.wikimedia.org/wiki/File%3ADromiciops_gliroides_I.jpg |
| c | *Orycteropus afer* | aardvark | right column | Kelly Abram | CC BY 4.0 | https://commons.wikimedia.org/wiki/File%3AOrycteropus_afer_175359469.jpg |
| c | *Lavia frons* | yellow-winged bat | bottom row | Dries Sagaert | Public domain | https://commons.wikimedia.org/wiki/File%3AYellow-Winged_Bat.jpeg |
| c | *Solenodon paradoxus* | Hispaniolan solenodon | bottom row | Solenodon joe | CC BY 3.0 | https://commons.wikimedia.org/wiki/File:Hispaniolan_Solenodon.jpg |
| c | *Ornithorhynchus anatinus* | platypus | bottom row | garywwilson | CC BY 4.0 | https://www.inaturalist.org/photos/108576838 |
| d | *Horornis seebohmi* | Philippine bush warbler | top row | Forest Botial-Jarvis | CC BY 4.0 | https://www.inaturalist.org/photos/344618684 |

| | | | | | | |
|---|---|---|---|---|---|---|
| d | *Platyspiza crassirostris* | vegetarian finch | top row | egorbirder | CC BY 4.0 | https://www.inaturalist.org/photos/331684493 |
| d | *Thaumastura cora* | Peruvian sheartail | top row | David F. Belmonte | CC BY 4.0 | https://www.inaturalist.org/photos/354570871 |
| d | *Atlantisia rogersi* | Inaccessible Island rail | top row | HubertHauser~commonswiki (assumed; no author recorded at source) | Public domain | https://commons.wikimedia.org/wiki/File%3AAtlantisia%20rogersi%20scematic.jpg |
| d | *Apteryx owenii* | little spotted kiwi | top row | John Gerrard Keulemans | Public domain | https://commons.wikimedia.org/wiki/File%3AApteryx%20owenii%200.jpg |
| d | *Opisthocomus hoazin* | hoatzin | right column | CH Hemphill | CC BY 4.0 | https://www.inaturalist.org/photos/11263278 |
| d | *Struthio camelus* | common ostrich | right column | Andrew Allen | CC BY 4.0 | https://www.inaturalist.org/photos/55506762 |
| d | *Vanellus duvaucelii* | river lapwing | bottom row | Jean-Paul Boerekamps | CC0 1.0 | https://www.inaturalist.org/photos/112510291 |
| d | *Gallirex porphyreolophus* | purple-crested turaco | bottom row | scaup | CC BY 4.0 | https://www.inaturalist.org/photos/271142978 |
| d | *Margarobyas lawrencii* | bare-legged owl | bottom row | Jay Pruett | CC BY 4.0 | https://www.inaturalist.org/photos/303727318 |
| d | *Leptosomus discolor* | cuckoo roller | bottom row | Brian Ralphs from Berkhamsted, Hertfordshire, UK | CC BY 2.0 | https://commons.wikimedia.org/wiki/File%3AMale_cuckoo_roller.jpg |
